# Efficient Neural-guided Video Generation for In-Silico Visual Neuroscience

**DOI:** 10.64898/2026.12.05.771154

**Authors:** Chi Zhang, Boran Wang, Pinyuan Feng, Nikolaus Kriegeskorte, Hossein Adeli

## Abstract

Understanding how brains respond to naturalistic dynamic video stimuli is an important goal in cognitive computational neuroscience. Visual encoding models predict brain responses to different stimuli but do not, by themselves, reveal what meaningful content drives each brain region. Model-based attempts at generating videos that strongly activate each region have suffered from lack of efficiency and flexibility, as they typically relied on expensive search over a predefined space of concepts. To address these issues, we introduce **NERVE** (**NE**u**R**al **V**ideo **E**xcitation), a framework for efficient model-guided video synthesis based on flow-matching. Starting from an empty text prompt, NERVE uses gradients from differentiable brain encoding models to guide inference-time optimization of text conditioning. End-to-end steering of video synthesis with gradients from neural response predictions enables us to optimize videos to drive specified brain regions, without prespecified semantic descriptions or retraining of the generative model. Remarkably, the inference-time-optimized text conditioning can also serve as a **reusable neural soft prompt** for the corresponding brain region, which transfers activation preferences across random seeds and generates diverse stimuli targeting the same region. Experiments across multiple brain regions demonstrate that NERVE produces interpretable videos with enhanced predicted neural responses and supports modulation of predicted cortical and subcortical activations. Furthermore, by introducing disentangled guidance, NERVE can reveal the selectivity of brain regions at a more fine-grained level. Compared with existing approaches, NERVE achieves comparable predicted neural activation and better video naturalness while offering substantially greater optimization efficiency. Our results establish gradient-guided video synthesis as a flexible and efficient approach to generating video stimuli that drive specific brain regions for hypothesis generation in visual neuroscience.

## 1. Introduction

What stimuli most strongly drive a given brain region? Classical neuroscience has addressed this question by presenting stimuli selected from predefined categories to test specific hypotheses. Computational models of visual cortex enable a complementary approach: *synthesizing* stimuli that can maximize neural responses for different brain regions. Previous work on this problem has focused on generating static visual stimuli to examine neural selectivity of brain regions and probe human perception [4, 19, 23, 27, 36, 47– 49, 56, 57].

Extending neural-guided synthesis from static images to video is essential for probing motion, actions, and social interactions, as well as for studying neural representations that unfold over time [21, 45]. Recently, NEvo [53] proposed a method for brain-guided video generation via evolutionary search over text prompts. Despite this advance, prompt-level evolutionary search faces two fundamental bottlenecks. First, candidate descriptions are assembled from a *predefined vocabulary* of researcher-selected prompt tables, restricting exploration to concepts and combinations expressible within that vocabulary and potentially missing unexpected or hard-to-verbalize neural preferences. Second, evolving discrete prompt populations requires repeatedly generating and scoring large batches of videos across multiple generations for each target region, leading to substantial computational cost. We pursue a more direct alternative: steering video synthesis end-to-end with gradients from neural response predictors, without relying on a fixed semantic search space.

Advances in neural encoding and generative modeling now make this approach feasible. Self-supervised video representations such as V-JEPA 2 [2, 43] have enabled accurate, differentiable video brain encoders [53], while multi-modal architectures such as TRIBE v2 [7] and MM-BEAR [1, 12] provide neural response prediction to audiovisual inputs. Concurrently, video generation has progressed rapidly [6, 24, 58], with new sampling techniques[34] and backbones [25, 33, 54] enabling fast, high-quality video synthesis. Combining gradient-based guidance for flow-matching trajectories [3, 10, 14] with inference-time optimization of continuous text conditioning [18, 32, 39, 44] provides a principled mechanism to inject neural objectives directly into video sampling while keeping both generator and encoder weights frozen.

We introduce **NERVE** (**NE**u**R**al **V**ideo **E**xcitation), a framework for efficient brain-guided video generation. NERVE interleaves flow-matching sampling with neural-gradient updates to continuous text conditioning (Fig. 1). Initialized from an empty text prompt, NERVE optimizes region-targeted video stimuli with gradient-guided flow-matching video synthesis without manual semantic priors. Crucially, each generation yields not only a high-activation video stimulus, but also a *reusable neural soft prompt*, which is an optimized text conditioning that transfers across different random seeds to synthesize diverse stimuli for the same target region without further gradient computation. Across six visual cortical regions and two independent brain encoders, NERVE achieves high activations with strong cross-encoder generalization and substantially higher optimization efficiency and better video naturalness than evolutionary search. Beyond recovering established cortical tuning, we demonstrate soft-prompt reuse and inter-ROI text conditioning interpolation, fine-grained region exploration with disentangled guidance, and exploratory stimulus discovery across subcortical brain regions.

**Figure 1.**
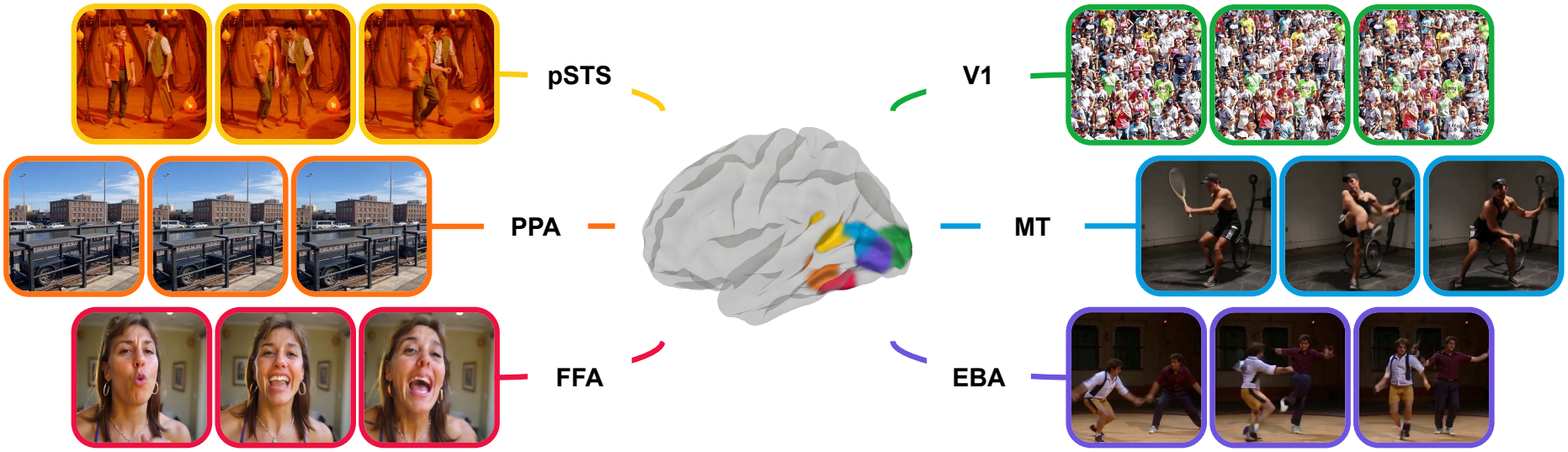
We introduce ***NERVE***, a framework for synthesizing dynamic visual stimuli that maximize predicted neural responses in targeted brain regions of interest (ROIs), enabling in silico discovery beyond predefined concepts and fixed stimulus sets. Representative frames from videos generated to activate six ROIs associated with early visual processing (V1), motion (MT), bodies (EBA), faces (FFA), scenes (PPA), and social actions (pSTS). All faces shown in this paper are entirely AI-generated.

Our main contributions are summarized as follows:

- **Efficient and flexible brain-guided video synthesis:** We formulate brain-targeted video generation as gradient-based optimization of continuous text conditioning during flow-matching sampling, eliminating predefined prompt vocabularies while substantially accelerating stimulus synthesis.
- **Reusable and composable neural soft prompts:** We show that inference-time optimization yields region-specific continuous text conditioning that generalizes across unseen random seeds at zero additional guidance cost and supports interpolation across brain regions.
- **Versatile framework for in silico neuroscience:** We validate cross-encoder generalization across visual cortex, probe dynamic regional selectivity from a shared initial frame via disentangled guidance, and generate testable preference hypotheses across five subcortical structures.

## 2. Related work

### Guided video generation

Video generation models have evolved from U-Net-based latent diffusion [6] to scalable spatiotemporal diffusion transformers [46, 54, 58] and flow-matching architectures [34]. Open models such as Wan [54] and the LTX family [24, 25, 33] build upon spatiotemporal variational autoencoders and rectified flow trajectories, synthesizing naturalistic video and paving the way to controllable video generation. Controllable video generation broadly follows two paradigms. Training-based approaches inject explicit spatial layouts, camera poses, or motion trajectories via task adapters [55, 61], but require task-specific retraining. Training-free methods steer frozen generators at inference time through noise-and-denoise editing [38], score or velocity guidance [3, 10, 14, 57], or continuous soft-prompt and text-conditioning optimization [18, 32, 39, 44]. Rather than updating video latents directly, which risks creating unnatural artifacts, NERVE guides video synthesis in continuous text conditioning space.

### In silico vision neuroscience

Encoding models are becoming increasingly powerful in predicting brain activity to visual stimuli [1, 5, 7, 12, 53, 60]. This advancement has enabled a new form of in silico neuroscience where models serve as “digital twins” of the brain and are subject to large scale experimentation [21, 22, 27]. These experiments typically generate new stimuli that can target the activations in brain units or areas [21, 27, 47]. Prior work, however, has largely focused on optimizing static images using diffusion models [36] and GANs [49]. Recently, NEvo [53] extended model-guided stimulus generation to identify highly activating videos for different brain areas. Their approach relies on an expensive evolutionary search method over text prompts. NERVE differs in that it employs a gradient-based method to optimize the embeddings directly and can more efficiently generate natural brain-guided videos.

## 3. Methods

### 3.1. Guidance methods

#### Overview

NERVE builds on the two-stage LTX-2.3 flow-matching video generator [25, 33] and steers synthesis by optimizing continuous text conditioning at inference time, keeping all generator, text encoder, video decoder, and brain encoder weights frozen. Pushing gradients directly into video latents can introduce visual artifacts or unstable motion (Sec. E); instead, adapting test-time text-embedding guidance [44] to flow matching keeps generation on the natural-video prior without restricting scenes to a predefined word list. As shown in Fig. 2a, each Stage 1 step alternates between two passes: updating text conditioning along the brain encoder’s gradient on a one-step video preview, and re-evaluating the denoiser to advance the trajectory.

**Figure 2.**
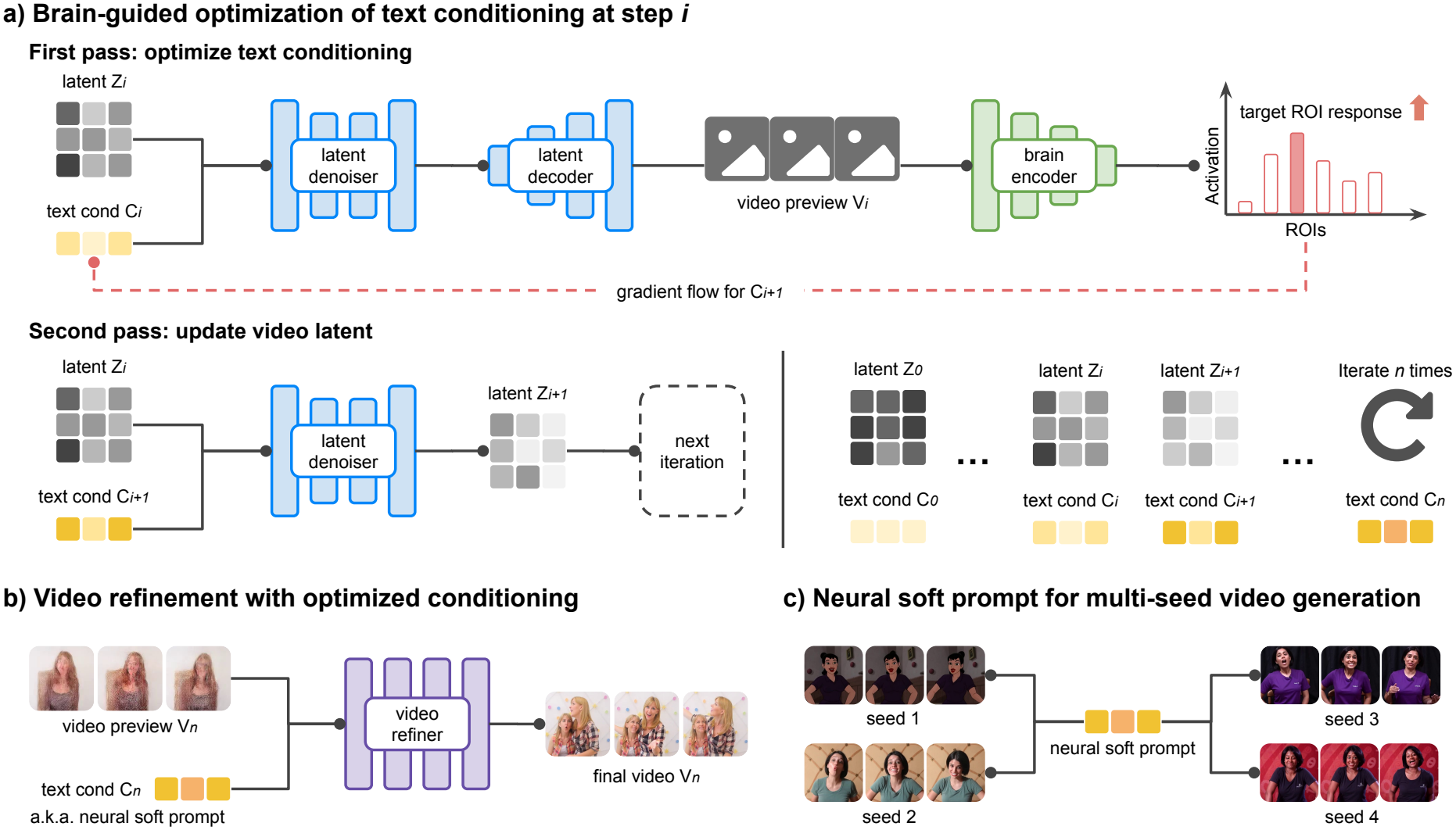
Overview of NERVE. All generator, decoder, and brain encoder weights stay frozen. **(a) Two-pass Stage 1 conditioning guidance:** starting from empty-prompt text conditioning *c*_0_, each denoising step *i* runs two passes. In the *first pass*, holding the current noisy latent *z*_*i*_ detached, the denoiser (*v*_*θ*_) and video decoder (V) form a one-step video preview 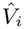 scored by a differentiable brain encoder (*B*_*ϕ,r*_), and neural gradients (red dashed arrow) update the text conditioning via *ℓ*_2_-normalized ascent 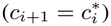. In the *second pass*, the denoiser is re-evaluated at *z*_*i*_ under 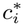 to step to *z*_*i*+1_, steering the trajectory while building an ROI-specific *neural soft prompt* (*c*_*N*_ = *c*\*). **(b) Stage 2 refinement:** the video refiner upsamples the Stage 1 output conditioned on frozen *c*_*N*_ without further gradients. **(c) Multi-seed reuse:** the frozen soft prompt transfers directly to new noise seeds via standard feed-forward sampling.

#### Flow-matching setup

Flow matching transports standard Gaussian noise *ϵ* ~ N(0, *I*) at *σ*_0_ = 1 to a clean video latent *z*_clean_ at *σ*_*N*_ = 0 across decreasing noise levels *σ*_0_ *> σ*_1_ *>* · · · *> σ*_*N*_ [34]. We denote the latent at discrete sampling step *i* by *z*_*i*_, with *z*_0_ = *ϵ*. Under the linear path *z*_*σ*_ = (1 − *σ*)*z*_clean_ + *σϵ*, the Stage 1 transformer predicts the conditional velocity *v*_*θ*_(*z*_*i*_, *σ*_*i*_; *c*_*i*_) from noisy latent *z*_*i*_ and continuous text conditioning *c*_*i*_, giving a one-step clean-latent estimate 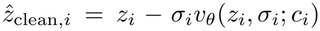. We initialize *c*_0_ from an empty prompt with LTX’s frozen Gemma 3 text encoder [20] and update *c*_*i*_ during Stage 1 (LTX details in Sec. A).

#### Two-pass neural guidance and sampling

Here we outline the generation process for Stage 1. Let V denote the frozen video VAE decoder and *B*_*ϕ,r*_ denote the differentiable predictor for target ROI *r*. In the *first pass* at step *i*, we hold *z*_*i*_ detached so gradients never cross earlier sampling steps, decode 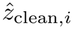 into a video preview, and score its predicted neural response:

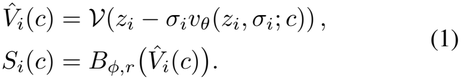

Computing 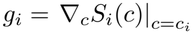 by backpropagating through *B*_*ϕ,r*_, *V*, and *v*_*θ*_, we update the positive video conditioning with an *ℓ*_2_-normalized gradient-ascent step of radius *η*:

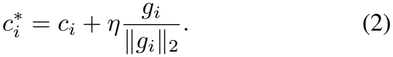

In the *second pass*, rather than waiting until the next step to apply 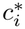, we immediately re-evaluate the velocity 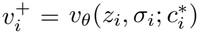, advance the latent by an Euler step,

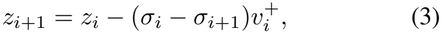

and set 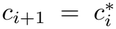. Repeating this two-pass step across Stage 1 steers the trajectory toward high predicted activation while building an ROI-specific *neural soft prompt c*^*^ = *c*_*N*_.

#### Stage 2 refinement and encoder-based post-selection

In Stage 2, LTX upsamples and refines each Stage 1 output under frozen *c*^*^ without further gradients (Fig. 2b). Because flow-matching trajectories vary with initial noise, we include encoder-based post-selection as part of the pipeline, following prior brain-guided synthesis and visual decoding work [13, 36]: across a small batch of 5 random seeds, the frozen *guiding* encoder ranks the Stage 2 videos and selects the top-scoring stimulus (and its soft prompt *c*^*^) as output. Held-out evaluators are never used for selection, and in our synthesis benchmarks (Secs. 4.1 and 4.2), all reported activations and video quality metrics are measured on the output of this post-selection step. The efficiency metrics are also reported for the entire pipeline, including post-selection.

#### Soft-prompt reuse and interpolation

Because *c*^*^ lies directly in LTX’s text-conditioning space, it can also be reused as a neural soft prompt on new random noise seeds to sample diverse videos for the same ROI via standard feed-forward generation (Fig. 2c). Given two ROI soft prompts *c*_A_ and *c*_B_ with unit directions *ĉ*_A_ = *c*_A_*/*∥*c*_A_∥_2_, *ĉ*_B_ = *c*_B_*/*∥*c*_B_∥_2_, and angle Ω = arccos⟨*ĉ*_A_, *ĉ*_B_⟩, we probe transitions between regions by combining spherical linear interpolation (SLERP) in direction with linear interpolation in norm for *α* ∈ [0, 1]:

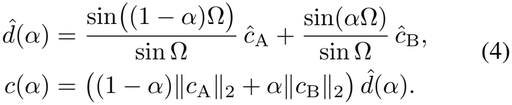

#### Disentangled guidance

Neighboring subdivisions or left and right hemispheres (*A* and *B*) often co-activate in natural videos, so maximizing *S*_*A*_ alone also drives *S*_*B*_. Two common alternatives fall short in our paired-seed ablation (Sec. G.1, Tab. S7, and Fig. S6). First, unweighted score subtraction (*S*_*A*_ − *S*_*B*_) [19, 36] ignores readout scale differences (*σ*_*A*_ ≠ *σ*_*B*_): subtracting a larger-scale region over-penalizes *B* and collapses *S*_*A*_, whereas subtracting a smaller-scale region leaves leakage into *B*. Second, online per-step gradient projection, 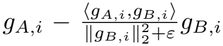, needs two expensive backward passes per update and estimates noisy step-level weights that swing widely across denoising steps, hurting cross-encoder separation and naturalness.

Following regressor orthogonalization in classical fMRI modeling [17, 42] and the Frisch–Waugh–Lovell (FWL) theorem [16, 35], we instead maximize the part of *A*’s response not linearly predicted by *B*. Before synthesis, we run the frozen encoder on *M* natural reference videos to estimate the ordinary least-squares slope *β*_*A*|*B*_:

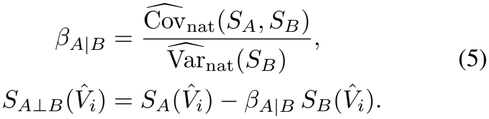

Holding *β*_*A*|*B*_ fixed aligns readout scales and removes natural covariance with *S*_*B*_, giving the single-pass gradient

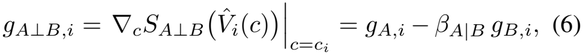

which plugs into Eq. (2) at single-ROI runtime while beating single-ROI guidance, score subtraction, and online projection in separation and naturalness (Sec. G.1).

### 3.2. Encoding models

We pair NERVE with four frozen, differentiable video brain encoders: **EPFL** [53], **V-BEAR** [1, 12], **BrainLoRA** [59], and **TRIBE v2** [7]. In cortical experiments (Secs. 4.1 to 4.4), EPFL and V-BEAR serve as primary guiding encoders and cross-evaluators, while BrainLoRA acts as a third held-out evaluator to test cross-encoder generalization. For subcortical discovery (Sec. 4.5), we use the TRIBE v2 subcortical encoder (model, dataset, and ROI details in Sec. A).

## 4. Experiments

We evaluate **NERVE** across five questions: whether it recovers known preferences across visual cortex that generalize to held-out brain encoders (Sec. 4.1); how it compares with evolutionary prompt search in cross-encoder activation, video naturalness, and generation speed (Sec. 4.2); whether optimized text conditioning transfers as a reusable *neural soft prompt* across unseen random seeds and ROI-to-ROI interpolations (Sec. 4.3); whether disentangled guidance separates neighboring subdivisions and hemispheres that normally activate together (Sec. 4.4); and what video preferences it uncovers across five subcortical regions (Sec. 4.5).

### 4.1. Recovering known ROI preferences

To assess whether NERVE-generated videos generalize beyond the guiding encoder rather than merely exploiting encoder-specific artifacts, we guide synthesis independently with the EPFL [53] and V-BEAR [1, 12] encoders across six visual ROIs: early visual cortex (V1), face-, body-, and scene-selective regions (FFA, EBA, PPA), motion-selective cortex (MT), and socially responsive cortex (pSTS). For each ROI and guiding encoder, we run NERVE separately to output the maximally activating video, and score its percentile against 5,000 Moments in Time (MiT) v2 natural videos [40, 41] on both the guiding and held-out encoders.

Starting from an empty prompt, NERVE drives predicted responses to the upper tail of the natural video distribution (Fig. 3). Across five independent runs and six ROIs, matched-encoder percentiles average 99.88% under EPFL (above 99.70% in every ROI) and 98.81% under V-BEAR, and transfer strongly to the held-out encoder at 95.80% for EPFL → V-BEAR and 95.36% for V-BEAR → EPFL. Visually, the videos match established regional preference findings across both encoders, showing dense crowds and textures in V1, expressive close-up faces in FFA, active full-body motion in EBA and MT, streetscapes and buildings in PPA, and two-person social exchanges in pSTS (Fig. S1 in Sec. B).

**Figure 3.**
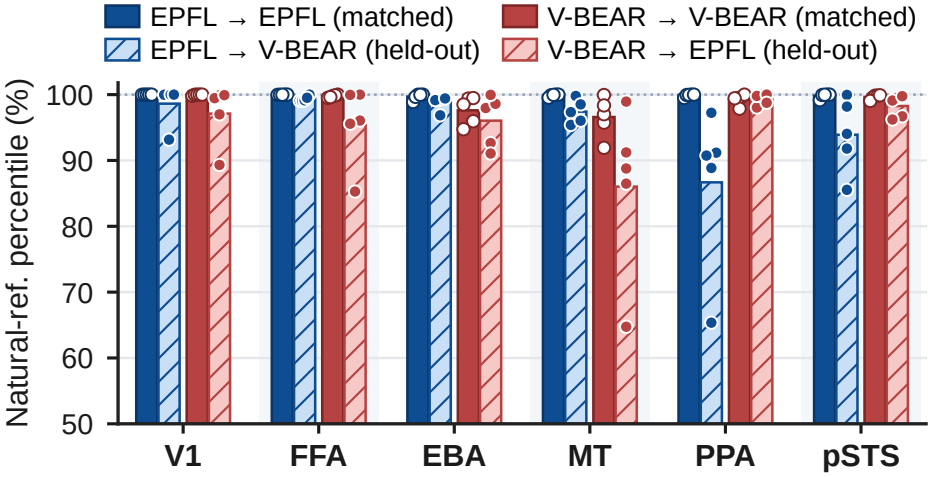
Recovering known visual ROI preferences across encoders. Natural-reference activation percentiles across six visual ROIs under matched-encoder (solid) and held-out cross-encoder evaluation. Example frames and raw distributions appear in Sec. B (Fig. S1).

Reversing the gradient sign instead minimizes predicted responses and produces region-dependent suppression (Sec. D). Generated videos show that PPA and OPA minima show close-up speaking faces without background scenes, FFA, EBA, and MT minima remove body and camera motion, and V1 minima turn into dim, low-contrast indoor scenes.

### 4.2. Comparison with NEvo

We next compare EPFL-guided NERVE against NEvo [53], which evolves discrete text prompts over a predefined vocabulary of semantic concepts. We adapt NEvo to the same resolution, guidance encoder and duration of NERVE to ensure fair comparison. For each of the six visual ROIs, both methods output eight videos under the guiding EPFL encoder [53] (eight runs of the NERVE complete pipeline vs. eight evolutionary searches of 400 images and up to 200 video evaluations for NEvo), yielding 48 selected outputs per method. Scoring EPFL-guided outputs on two held-out brain encoders (Tab. 1) tests whether continuous guidance generalizes as well as discrete prompt search without overfitting to the guiding encoder. Across the six ROIs, NERVE generally matches NEvo for most regions: on V-BEAR, it exceeds NEvo on five of six ROIs (V1, FFA, EBA, MT, and pSTS; 99.09%–99.78%, with PPA at 97.10% vs. 99.95%), and on the video-only BrainLoRA readout [59] it leads on four ROIs: V1 (93.88% vs. 88.99%), FFA (87.07% vs. 83.70%), EBA (99.05% vs. 96.15%), and MT (99.41% vs. 98.34%).

NERVE also improves video quality while accelerating generation (Fig. 4). We use VideoScore [26], a metric trained to simulate fine-grained human preference for AI video generation, as a proxy to measure visual quality. Across the 48 selected outputs per method, NERVE achieves a median VideoScore visual-quality score of 2.52 (95% CI [2.45, 2.59]), compared with 2.09 (95% CI [2.05, 2.14]) for NEvo (Fig. 4a). Specifically, NERVE reaches a higher median score in every visual ROI. To measure generation efficiency, we define it as selected videos per GPU-hour. Under this metric, median efficiency rises from 0.66 (95% CI [0.65, 0.66]) for NEvo to 4.14 (95% CI [3.92, 4.23]) for NERVE (Fig. 4b). Overall, NERVE matches discrete prompt search in held-out neural generalization while achieving higher visual quality and 6.3× faster generation.

**Figure 4.**
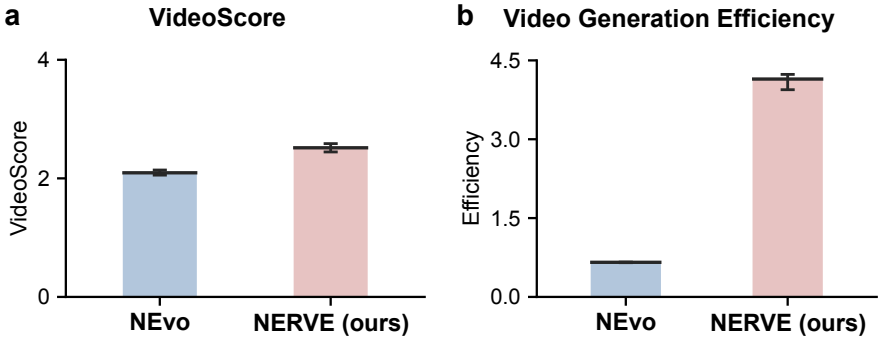
Comparison with NEvo on quality and efficiency. **(a)** Visual quality scored by VideoScore; median of all 48 selected videos per method. **(b)** Video generation efficiency measured as selected videos per GPU-hour (60 divided by successful GPU minutes per selection). Bars show medians over the same 48 selected outputs per method (*n* = 8 per ROI, pooled equally across six ROIs), with 95% percentile-bootstrap confidence intervals (10,000 ROI-stratified resamples).

### 4.3. Neural soft-prompt reuse and interpolation

Guiding text conditioning rather than raw pixels or latents means Stage 1 also outputs an ROI-specific conditioning tensor *c*^*^ that acts as a reusable *neural soft prompt*. We test whether *c*^*^ transfers across unseen noise seeds and smooth ROI-to-ROI transitions.

**Table 1.**
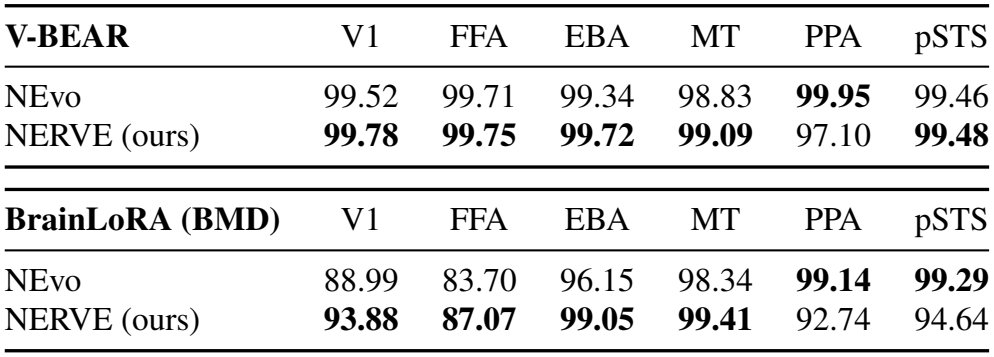
Comparison with NEvo across held-out encoders. Median natural-reference activation percentiles relative to 5,000 MiT v2 clips across eight EPFL-guided videos per method and ROI (eight runs for NERVE vs. eight runs for NEvo), evaluated on held-out V-BEAR and BrainLoRA (BMD) encoders. Bold marks the higher median within each encoder and ROI.

| **V-BEAR** | V1 | FFA | EBA | MT | PPA | pSTS |
|---|---|---|---|---|---|---|
| NEvo | 99.52 | 99.71 | 99.34 | 98.83 | **99.95** | 99.46 |
| NERVE (ours) | **99.78** | **99.75** | **99.72** | **99.09** | 97.10 | **99.48** |
| **BrainLoRA (BMD)** | V1 | FFA | EBA | MT | PPA | pSTS |
| NEvo | 88.99 | 83.70 | 96.15 | 98.34 | **99.14** | **99.29** |
| NERVE (ours) | **93.88** | **87.07** | **99.05** | **99.41** | 92.74 | 94.64 |

#### Cross-seed soft-prompt reuse

Fixing five EPFL-guided soft prompts *c*^*^ per ROI and feeding each into standard feed-forward LTX sampling across five unseen random seeds drives high natural-reference percentiles across all five higher-level visual regions: 99.31% on FFA, 99.18% on MT, 97.27% on PPA, 96.14% on pSTS, and 95.91% on EBA (Fig. 5a,b). Early visual V1 transfers with wider variance (92.97% ± 18.23%), consistent with fine texture depending more on seed-level spatial layout than high-level semantic conditioning. Once optimized, a single *c*^*^ can therefore sample diverse region-targeted videos at standard text-to-video speed.

**Figure 5.**
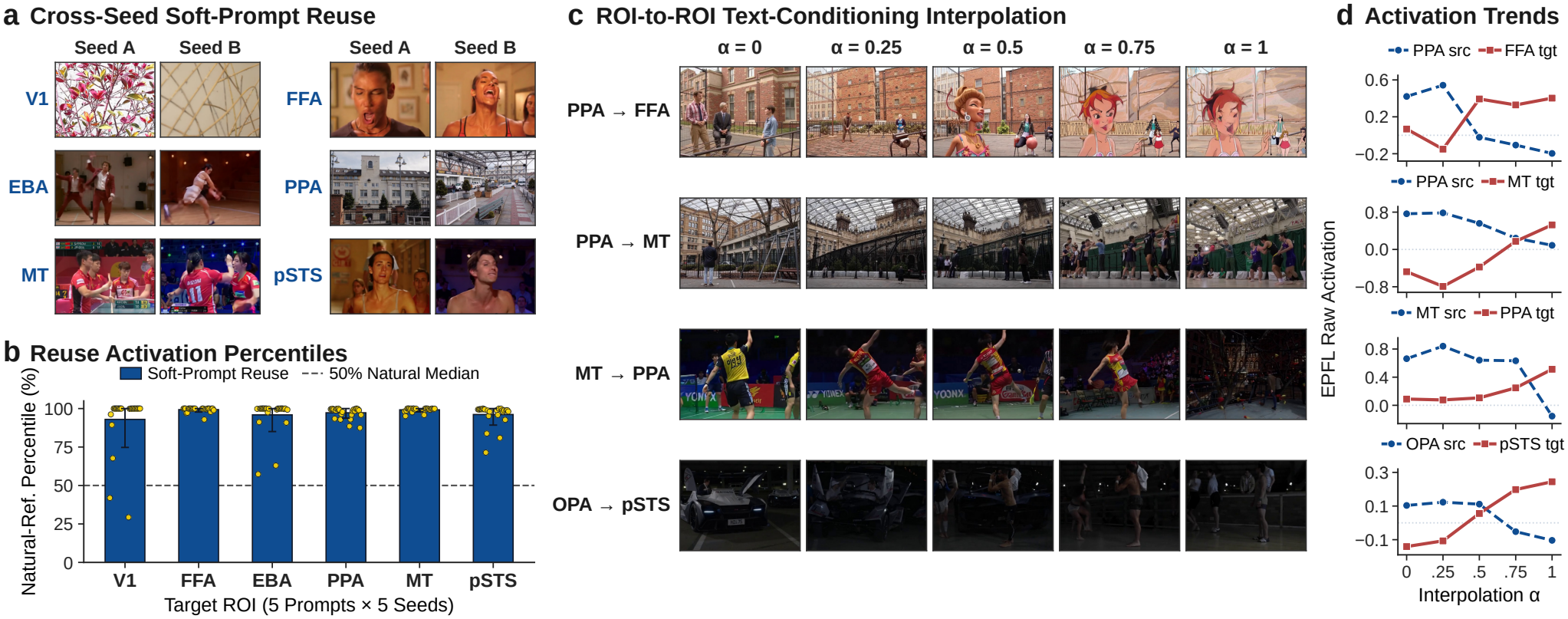
Neural soft-prompt reuse and ROI-to-ROI interpolation. **(a)** Unseen-seed midpoint frames synthesized from a frozen ROI soft prompt *c*\* without gradient guidance. **(b)** Natural-reference activation percentiles across five soft prompts × five unseen seeds (*n* = 25/ROI) relative to 5,000 MiT v2 clips (mean ± SD; 50% natural median). **(c)** Midpoint frames across *α* ∈ {0, 0.25, 0.5, 0.75, 1} for four EPFL paths and **(d)** source (blue dashed) and target (red solid) raw activations.

#### Text-conditioning interpolation

Interpolating between two ROI soft prompts (Eq. (4)) during SDEdit video editing [38] smoothly turns one region’s preferred scene into another’s without further gradients (Sec. F). Across four paths (PPA→FFA, PPA→MT, MT→PPA, and OPA→pSTS) at *α* ∈ {0, 0.25, 0.5, 0.75, 1}, intermediate videos shift coherently (*e*.*g*., turning streetscapes progressively into close-up faces or athletic motion) while source activation falls and target activation rises (Fig. 5c,d). When neighboring regions strongly co-activate in natural videos, however, interpolating their soft prompts still blends shared features, motivating disentangled guidance below.

### 4.4. Video generation for fine-grained ROI selectivity exploration

In natural videos, neighboring subdivisions along the superior temporal sulcus (pSTS, aSTS) and their left and right hemispheres (LH, RH) fire together whenever people appear (*r* = 0.44 on EPFL and 0.68 on V-BEAR between bilateral pSTS and aSTS, *r* = 0.94 on EPFL and 0.93 on V-BEAR between LH and RH pSTS across 5,000 MiT v2 clips), so single-ROI guidance mixes their shared social features [37]. To isolate what each subdivision prefers, we apply FWL disentangled guidance (Eqs. (5)–(6)) under both EPFL and V-BEAR across unconditioned generation and shared-first-frame video continuations, and cross-evaluate every clip across EPFL, V-BEAR, and BrainLoRA. Because raw readout scales differ across encoders and ROIs while percentiles saturate near 100%, we report natural-reference *z*-scores, *z*_*r*_ = (*S*_*r*_ − *µ*_nat,*r*_)*/σ*_nat,*r*_, using each ROI’s mean and SD over the 5,000 MiT v2 clips (0*z* = natural mean). More details are in Sec. G.

#### pSTS and aSTS separate body motion from calm conversation

Under unconditioned EPFL guidance, guiding pSTS alone also drives aSTS (+1.69*z*). Removing shared covariance (pSTS ⊥ aSTS) suppresses aSTS to −0.14*z* while keeping pSTS high (+2.26*z*) and isolates full-body movement such as gym dance (0.69 px/step Farnebäck optical flow [11]), whereas aSTS ⊥ pSTS drives aSTS to +2.91*z* (pSTS +0.85*z*) and yields calm seated conversation or reading at 4.6× lower optical flow (0.15 px/step; Fig. 6a). V-BEAR guidance shows the same split, with pSTS ⊥ aSTS suppressing aSTS to −0.23*z* at 8.8× higher optical flow than aSTS ⊥ pSTS (1.14 vs. 0.13 px/step, aSTS +2.49*z*). Even when locked to the exact same starting frame across three human scenarios such as a seated woman or a two-person stage interview (Fig. 6b), continuations split into active gesturing versus calm face-to-face conversation. Disentangled guidance shows superior selectivity compared with single-ROI guidance, validated using the selectivity score Δ*z* = *z*_pSTS_ − *z*_aSTS_ (Fig. 6d).

**Figure 6.**
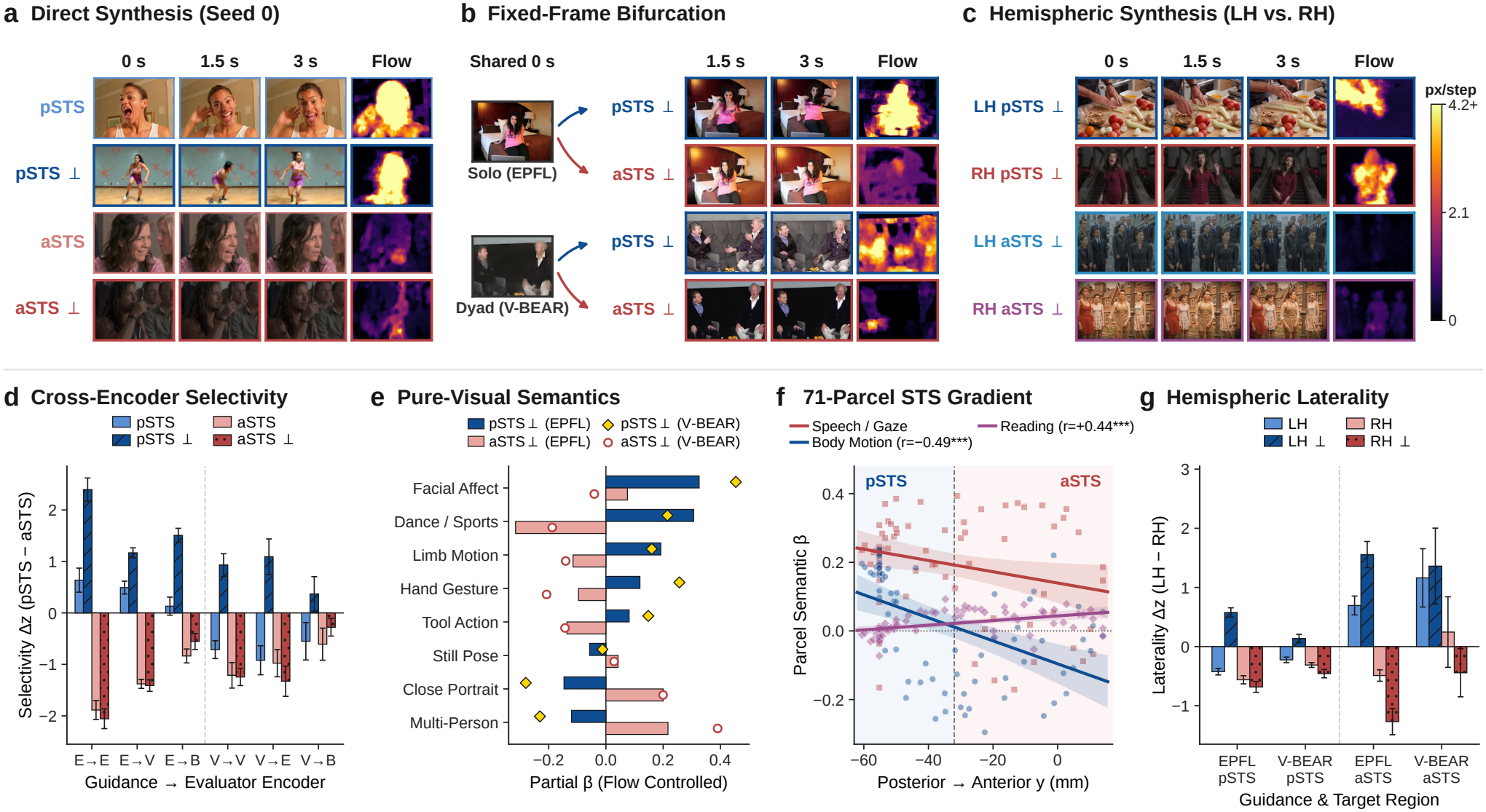
Disentangling anterior–posterior and hemispheric selectivity along the STS. **(a)** Direct synthesis under single-ROI and orthogonalized (⊥) guidance with dense optical flow. **(b)** Shared-first-frame continuations from single-person (EPFL) and two-person (V-BEAR) starting frames. **(c)** Hemispheric synthesis isolating left hand–tool cooking actions vs. right facial expression in pSTS (EPFL, Seed 0) and a still standing pose vs. right smiling and eye contact in aSTS. **(d)** Cross-encoder selectivity evaluation using Δ*z* = *z*_pSTS_ − *z*_aSTS_ (mean ± SEM) across EPFL (E), V-BEAR (V), and BrainLoRA (B). **(e)** Pure-visual partial ridge weights controlling for optical flow (*N* = 996 videos). **(f)** EPFL semantic gradient across 71 STS parcels. **(g)** Hemispheric laterality Δ*z* = *z*_LH_ − *z*_RH_ (mean ± SEM).

#### Posterior-to-anterior STS shifts from body motion to close-up social focus

To test whether this separation reflects high-level visual concepts rather than pixel motion alone, we use a vision-language model (VLM), namely Gemma 3 12B [20] to rate 16 visual concepts from 0– 10 across all *N* = 996 synthesized videos, and run hierarchical variance partitioning after entering dense optical-flow features first (Sec. G.4). Optical flow alone explains only 7.8% (pSTS) and 12.3% (aSTS) of variance on EPFL, 5.0% and 7.6% on V-BEAR, and 3.2% and 11.2% on BrainLoRA. Adding visual concepts explains a further +55.5% on EPFL pSTS and +55.9% on EPFL aSTS, +60.9% on V-BEAR pSTS and +59.5% on V-BEAR aSTS, and +42.3% and +31.5% on BrainLoRA pSTS and aSTS, consistently linking pSTS ⊥ aSTS to dance, limb movement, and tool use and aSTS ⊥ pSTS to close-up multi-person scenes (Fig. 6e). Mapping all 71 Schaefer-1000 STS parcels [50] on 5,000 natural videos (Fig. 6f, Sec. G.5) shows that speech and gaze weights stay positive throughout, whereas body-motion tuning drops from posterior to anterior STS (*r* = −0.49 on EPFL, −0.38 on V-BEAR, and −0.68 on BrainLoRA) while reading focus rises anteriorly (*r* = +0.44 on EPFL and +0.32 on BrainLoRA; Spearman *ρ* = +0.24 on V-BEAR). These findings align with previous fMRI studies showing stronger sensitivity to body and biological motion in pSTS, while aSTS remains responsive to social and communicative information [8, 29, 37]. However, the increasing preference for reading-focused scenes toward anterior STS requires further evaluation.

#### Hemispheric disentanglement separates left STS regions from right STS regions

Guiding left pSTS alone nevertheless produces stronger predicted activation in right pSTS, with mean Δ*z*_LH−RH_ = −0.42*z* on EPFL and −0.22*z* on V-BEAR. Cross-hemisphere orthogonalization (LH ⊥ RH *vs*. RH ⊥ LH) flips this laterality to +0.58*z* vs. −0.68*z* under EPFL guidance and +0.14*z* vs. −0.46*z* under V-BEAR guidance, shown in Fig. 6g. Fig. 6c show examples where LH pSTS ⊥ RH generates close-up hand movements and object manipulation and LH aSTS ⊥ RH produces a still standing person or speaker, whereas RH aSTS ⊥ LH and RH pSTS ⊥ LH highlight smiling faces and direct eye contact. These patterns broadly align with previous reports of right-lateralized STS sensitivity to facial expressions and gaze cues, and left posterior temporal involvement in hand–tool interactions [28, 51, 52]. The preference for static people in left aSTS and smiling faces with direct eye contact in right aSTS is less clearly established in prior literature, offering hypotheses for future investigation.

### 4.5. Exploring selectivity of subcortical regions

Prior brain-guided generation work has focused mostly on visual cortex, leaving the video preferences of subcortical regions underexplored. We apply NERVE with the TRIBE v2 subcortical encoder [7] and bilateral Harvard– Oxford anatomical masks [9, 15] to five subcortical regions: Thalamus, Putamen, Hippocampus, Amygdala, and Nucleus Accumbens. We generate 64 guided videos per region, evaluate their natural-reference percentiles over the first 3 s against the 5,000 MiT v2 videos and caption the top 32 videos per region with Gemma 3 12B to build word clouds (Sec. H). Across all 64 videos per region, median percentiles reach 85.23% for Thalamus, 84.60% for Putamen, 99.16% for Hippocampus, 99.98% for Amygdala, and 99.65% for Accumbens.

As shown in Fig. S19 (Sec. H), the five regions exhibit distinct model-predicted visual preferences, which we further characterize by correlating VLM-rated visual attributes with predicted activation (Sec. H.1): Thalamus videos often depict stage performances and animated characters (*r* = 0.27); Putamen and Accumbens videos mainly show outdoor walking, trees, and vehicles (*r* = 0.35 and 0.49 with outdoor scenes); Hippocampus videos feature people interacting in indoor or urban spaces (*r* = 0.35); and Amygdala videos focus on close-up indoor interactions (*r* = 0.37), smiling faces, and hand–object actions (*r* = 0.40). Several themes match known regional functions, such as spatial scenes in Hippocampus and outdoor movement in Putamen, while others, such as close-up hand actions in Amygdala, are unexpected from classical category-based studies. We point out that unexpected features may reflect either genuine, underexplored brain preferences or biases in the encoder and its training data, making NERVE useful both for proposing neuroscience hypotheses and for improving brain encoding models.

## 5. Discussion

### Limitations

Because NERVE optimizes videos using predictions from a brain encoding model, the synthesized videos depend on the performance of the encoder. Current fMRI encoding models vary in prediction accuracy across the brain, especially in deeper or higher regions. In addition to that, biases in the datasets used to train these encoders can carry over into the guidance gradients and shape the synthesized videos. Therefore, the generated in silico hypotheses in this work still need to be evaluated with experiments that record human brain responses to the generated stimuli. Those experiments will reveal whether the predicted patterns reflect genuine neural selectivity or shared biases across encoding models, and any mismatches between predicted and recorded responses can help improve the brain encoding models and the generation pipeline.

### Future work

Currently, methods like NERVE are focused on supporting neuroscience discovery: (1) They support brain encoding model interpretation (revealing what drives each cortical area according to each model). (2) They promise data-driven discovery of previously uncharacterized selectivity in cortical regions. (3) They provide natural out-of-distribution stimuli on which competing models can be tested by presenting the synthetic videos to people during functional MRI (severe model tests). Beyond these applications, neural-guided video generation can also support noninvasive control of brain activity for future therapeutic applications. That would require generating stimuli that can successfully suppress or activate the brain regions associated with diseases such as epilepsy and depression. Future work will also extend brain-guided generation to longer videos and joint audiovisual synthesis. Generating longer, multi-event videos would allow probing higher-order cortical regions that integrate social intentions, memory, and narrative context over tens of seconds rather than brief visual moments. Incorporating synthesized speech, music, and environmental sound into the guidance loop will likewise make it possible to study multimodal selectivity across cortical and subcortical networks.

## Acknowledgments

Research reported in this paper was supported in part by the National Institute of Neurological Disorders and Stroke of the National Institutes of Health under award number 4R01NS128897. The content is solely the responsibility of the authors and does not necessarily represent the official views of the National Institutes of Health.

## Author Contributions

C.Z. developed the video generation framework, conducted the main experiments, and wrote the manuscript. B.W. contributed to the experiments and manuscript writing. P.F. contributed the brain encoding model and participated in manuscript writing. N.K. provided theoretical guidance and contributed to manuscript writing. H.A. provided scientific guidance throughout the project and contributed to manuscript writing.

## Supplementary Material

### A. Implementation Details and Brain Encoding Models

#### LTX-2.3 video generator and noise schedule

Unless otherwise noted, all experiments use the frozen LTX-2.3 22B video generation model [25, 33] paired with the frozen Gemma 3 12B text encoder [20]. Stage 1 runs *N* = 20 flow-matching denoising steps to synthesize 49 video frames at 256 × 192 spatial resolution and 16 frames per second (fps), corresponding to 3.06 s per clip; Stage 2 upsamples the video to 512 × 384. Starting from uniform time steps *t*_*i*_ = 1 − *i/N* for *i* = 0, …, *N*, LTX-2.3 defines a shifted-and-stretched noise schedule via 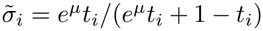 and rescales nonzero noise levels to reach *τ* right before the clean terminal step:

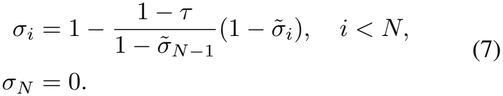

We use the default LTX-2.3 parameters *µ* = 2.05 and *τ* = 0.1, which give *σ*_0_ = 1 and *σ*_*N*−1_ = 0.1. Classifier-free guidance (CFG), which scales the difference between conditional and negative-prompt velocity predictions, is set to 3.0 for video and 1.0 for audio unless stated otherwise, with the default negative quality prompt kept fixed. Spatiotemporal guidance (STG), an auxiliary attention-perturbation guidance term in LTX-2.3, is set to 0.0 for unconditioned synthesis and 1.0 when continuing from a fixed starting frame.

#### Conditioning updates, refinement, and soft-prompt interpolation

Although LTX-2.3 models both video and audio latents, our visual-guidance experiments update only the positive video text conditioning *c*_*i*_, initialized at *c*_0_ from an empty text prompt, while holding negative video conditioning and audio conditioning fixed. For each target ROI *r*, the scalar guidance objective 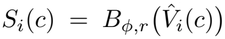 in Eq. (1) is the mean predicted BOLD activation across vertices or parcels in *r*’s mask (or the overlap-weighted parcel average for parcellated readouts) output by the frozen encoder. In Eq. (2), any step whose gradient is zero or non-finite leaves the conditioning unchanged 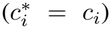. Our cortical benchmarks in Secs. 4.1 to 4.3 apply one *ℓ*_2_-normalized conditioning update of radius *η* = 50 per Stage 1 denoising step. After Stage 1 finishes, the final conditioning tensor *c*^*^ = *c*_*N*_ serves as a region-specific *neural soft prompt*. Stage 2 then applies the frozen LTX-2.3 spatial upsampler and three Euler refinement steps under frozen *c*^*^ without computing further brain gradients. When interpolating between two soft prompts *c*_A_ and *c*_B_ via spherical linear interpolation (SLERP; Eq. (4)), if the angle between their unit directions satisfies Ω *<* 10^−5^, we fall back to unit-normalized linear interpolation for numerical stability.

#### EPFL encoder

We adopt the enhanced video brain encoding model introduced in NEvo [53] to predict functional magnetic resonance imaging (fMRI) blood-oxygen-level-dependent (BOLD) responses. Built on a frozen V-JEPA 2 ViT-L video backbone [2], the encoder extracts attention features across all 24 transformer blocks, applies global spatiotemporal average pooling over 36 frames sampled at 12 fps, and fits a 32-member bagged ensemble of rank-16 partial least-squares (PLS) regressions on FreeSurfer’s standard `fsaverage` cortical surface mesh (`fsaverage5`, 20,484 cortical vertices across both hemispheres), selecting the best-performing layer per vertex within each member and averaging predictions across members. The model is trained on the BOLD Moments Dataset (BMD) [30] and a naturalistic social action fMRI dataset [37].

#### V-BEAR

Video Brain Encoding with Attention-based Routing (V-BEAR) extends the BEAR architecture [1, 12] to 64-frame video inputs using a frozen V-JEPA 2.1 backbone [43]. Final-layer visual tokens pass through a cross-attention module with 358 cortical parcel queries and subject embeddings, followed by a shared linear readout predicting vertex-level responses on the Human Connectome Project symmetric `fsLR` cortical surface mesh (`fsLR-32k`, 59,412 cortical vertices). V-BEAR is trained across 10 BMD participants within the MOSAIC dataset-aggregation framework [31].

#### BrainLoRA

BrainLoRA [59] adapts a pretrained Qwen3-Omni-30B multimodal model to fMRI prediction through parameter-efficient low-rank adaptation (LoRA) and a linear readout over the 1,000 cortical parcels of the Schaefer-1000 parcellation [50]. It is fine-tuned on BMD to predict parcel responses averaged over the hemodynamic response function (HRF) peak window from 4.47 to 7.47 s using video frames sampled at 2 Hz. For video-only evaluation, we set its audio and text readout branches to zero so that predictions depend strictly on video frames.

#### TRIBE v2

TRIBE v2 [7] is a transformer-based multimodal brain encoding model trained on more than 450 hours of fMRI recordings across multiple datasets, including BMD, using V-JEPA 2 video features along its visual pathway. For subcortical discovery (Sec. 4.5), we pair the frozen TRIBE v2 subcortical predictor with bilateral Harvard–Oxford anatomical masks [9, 15] to score predicted responses over the first 3 s of each video.

#### Evaluation conventions

Throughout the supplement, the *matched* (or *guiding*) encoder denotes the model whose gradients steer Stage 1 and whose Stage 2 readout performs *encoder-based post-selection* across candidate seeds. Any *held-out* encoder never guides or selects videos and measures cross-encoder generalization. Because raw readout scales differ across encoders and regions of interest (ROIs), we benchmark synthesized videos against 5,000 three-second natural clips from Moments in Time v2 (MiT v2) [40, 41] spanning 305 action categories. We report empirical *natural-reference percentiles* (where 50% marks the natural-video median, with ties included) and, when percentiles saturate near 100%, *natural-reference z-scores z*_*r*_ = (*S*_*r*_ −*µ*_nat,*r*_)*/σ*_nat,*r*_ computed from each ROI’s mean *µ*_nat,*r*_ and standard deviation (SD) *σ*_nat,*r*_ over those 5,000 natural clips.

### B. Extended Results on Canonical Visual ROI Portraits

Figure S1 presents the full qualitative frame strips and raw activation distributions supporting Sec. 4.1 and Fig. 3. We evaluate six canonical visual ROIs: primary visual cortex (V1), fusiform face area (FFA), extrastriate body area (EBA), parahippocampal place area (PPA), middle temporal motion area (MT), and posterior superior temporal sulcus (pSTS). For EPFL, all six ROIs use the surface masks from NEvo [53]. For V-BEAR, FFA, EBA, PPA, and MT use subject-specific BMD functional localizer masks, whereas V1 and pSTS use the NEvo masks projected onto `fsLR` because BMD localizers do not define those two regions separately.

Starting from an empty text prompt, EPFL-guided and V-BEAR-guided synthesis independently converge onto visual themes that match known regional selectivity across all six ROIs. Guided clips show dense, high-contrast crowd scenes and fine textures in V1, expressive close-up faces in FFA, dancing and wrestling bodies in EBA, fast whole-body athletic motion in MT, buildings and open roadways without focal people in PPA, and multi-person face-to-face interactions in pSTS. In raw readout space, outputs from the five runs sit near or above the upper tail of the 5,000-video MiT v2 distribution under both matched-encoder and held-out cross-encoder evaluation despite large scale differences across regions and encoders.

### C. Comparison with NEvo

#### NERVE setup and selection

Across each of the six canonical visual ROIs (V1, FFA, EBA, MT, PPA, and pSTS), both methods contribute 8 videos, yielding 48 outputs per method (96 clips total). For NERVE, we run 8 runs under the guiding enhanced EPFL encoder (36 frames sampled at 12 fps over [0, 3) s, conditioning step radius *η* = 50 across all *N* = 20 Stage 1 steps).

#### Adapted NEvo baseline

The original NEvo pipeline [53] searches at 512 × 512 resolution over 2 s (24 fps) videos using the basic EPFL encoder. To remove resolution, length, and guiding objective mismatches, we adapt NEvo’s public release setup (which is a more basic version compared to the specs described in [53]) to match NERVE’s 512 × 384, 49-frame (16 fps, 3.06 s) output and the identical 3 s enhanced-EPFL objective and ROI masks in both evolutionary stages.

##### 1. Stage 1 anchor search

Prompts from NEvo’s ROI-restricted 30-category image vocabulary are rendered with frozen SDXL-Turbo, subjected to LTX-2.3’s exact image-conditioning preprocessing, and wrapped into static 49-frame, 16-fps clips for scoring by the exact 3 s enhanced-EPFL guidance (400 evaluations).

##### 2. Stage 2 image-to-video search

Starting from the top Stage 1 anchor and NEvo’s ROI-restricted 11-category motion vocabulary, candidate videos are synthesized using frozen distilled `LTX-2.3 22B` paired with the ×2 spatial upsampler (512 × 384, 49 frames, 16 fps) and scored by enhanced EPFL.

Both stages use population size 20, elite fraction 0.3, single-point crossover probability 0.5, and per-attribute mutation probability 0.2. Each of the eight searches per ROI (seeds 58–65) runs up to 400 image evaluations and 200 video evaluations on a single NVIDIA A40 GPU.

#### Guiding-objective vs. held-out performance

Because NEvo directly spends 600 discrete evolutionary evaluations optimizing the guiding EPFL readout, it achieves higher raw in-objective scores on FFA, EBA, MT, PPA, and pSTS (while NERVE leads on V1, median 0.404 vs. 0.288). Yet when transferred to held-out V-BEAR and BrainLoRA, NERVE matches or surpasses NEvo on most ROIs, showing that continuous conditioning guidance generalizes out-of-model without relying on over-optimization to the guiding encoder.

#### V-BEAR evaluation

We evaluate all 96 clips using the frozen V-BEAR shared-readout checkpoint across all 10 BMD participants (Sec. A), sampling 64 uniformly spaced frame indices per clip with nearest-frame rounding (repeating some frames for 49-frame inputs), resizing the short side and center-cropping to 384 × 384. FFA, EBA, MT, and PPA use participant-specific BMD functional localizer masks projected onto `fsLR-32k`; V1 and pSTS use the NEvo surface masks projected onto `fsLR-32k`. Natural-reference percentiles are empirical ranks over the 5,000 MiT v2 clips. NERVE achieves higher median V-BEAR percentiles on V1, FFA, EBA, MT, and pSTS (99.09%– 99.78%, lowest per-clip percentile 89.84% on MT), while NEvo reaches a higher median on PPA (99.95% vs. 97.10%, minimum 90.88% for NERVE).

**Figure S1.**
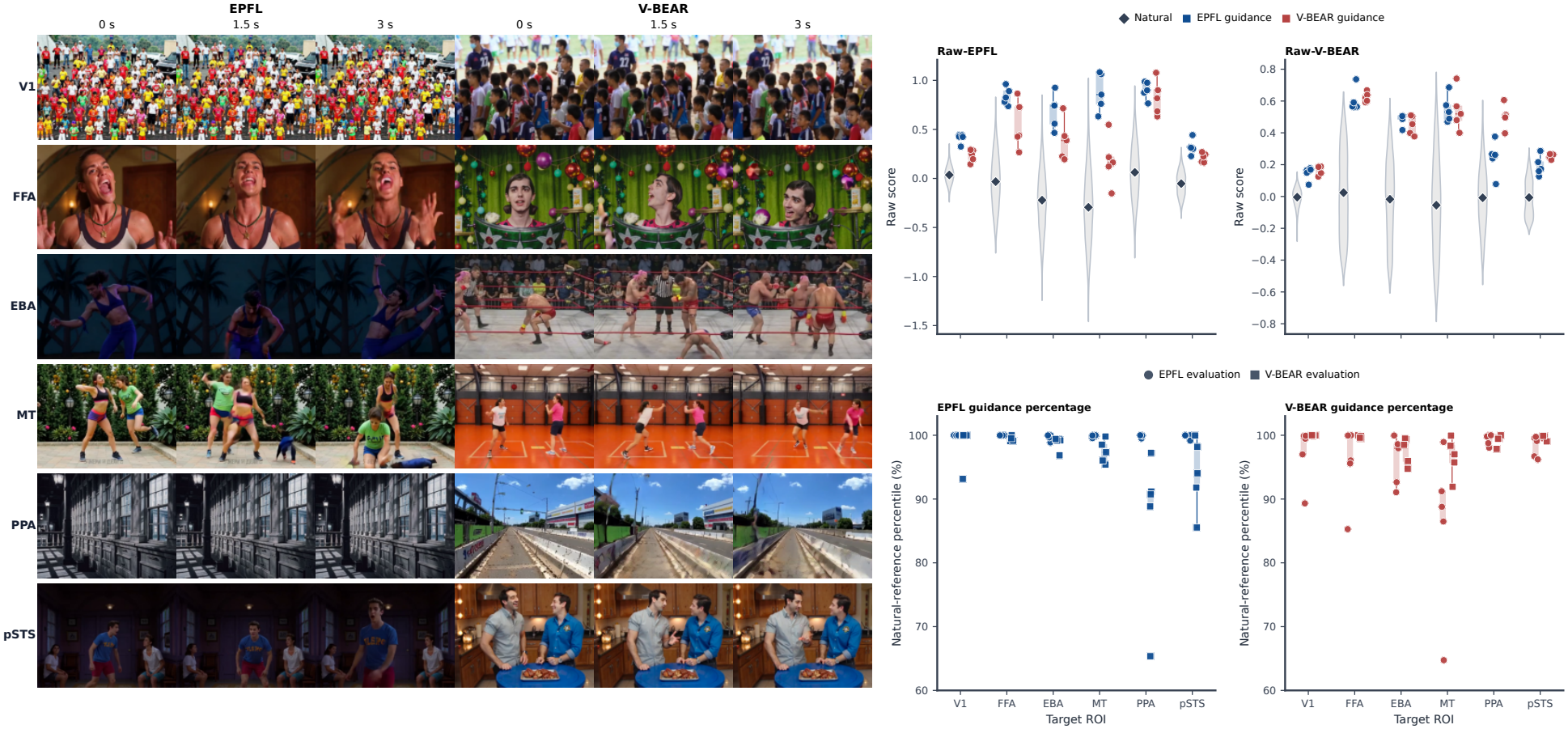
Recovering canonical visual ROI preferences across encoders. *Left:* Representative frames at 0, 1.5, and 3 s for six visual ROIs under EPFL and V-BEAR guidance; each EPFL strip shows the second-ranked result from a run. *Top right:* Raw EPFL and V-BEAR readouts comparing 5,000 MiT v2 natural videos (gray violins and median diamonds) against the five independent runs under EPFL guidance (blue) and V-BEAR guidance (red). *Bottom right:* Corresponding natural-reference percentiles evaluated on both EPFL (circles) and V-BEAR (squares), matching Fig. 3 in the main paper.

#### BrainLoRA (BMD) evaluation and check

BrainLoRA is evaluated out-of-distribution from its multimodal 60-s movie training regime using short 3-s isolated clips across the 10 BMD subjects, sampling 6 frames at 2 Hz with silent 16 kHz audio and empty transcript while explicitly zeroing out non-visual audio/text readout columns. ROIs use Schaefer-1000 parcel weights proportional to vertex overlap on `fsaverage5` (NEvo masks for V1, FFA, MT, PPA, and pSTS; NSD 50% functional mask for EBA). Because MiT v2 natural videos vary in aspect ratio, reference clips are aspect-preserving fit to 512 × 384 with centered gray padding.

The BrainLoRA comparison is robust to both HRF-window bounds and reference aspect padding: (i) extending the readout window from TRs 3–5 (4.47–7.45 s) to TRs 3–6 (through 8.94 s) preserves the exact same four-of-six NERVE leads (ROI-median mean 94.04% vs. 93.41%); (ii) restricting the natural reference to the 569 native-aspect unpadded MiT v2 clips preserves the exact same pattern (NERVE leads V1, FFA, EBA, and MT; ROI-median mean 91.91% vs. 91.38%).

#### VideoScore evaluation

Video quality is evaluated using `TIGER-Lab/VideoScore-v1.1` [26] over 48 evenly sampled frames. Because NERVE optimizes conditioning from an empty prompt while NEvo evolves its own discrete prompt strings, passing NEvo’s search prompts into VideoScore would confound visual naturalness with text-video prompt leakage. We therefore pass an identical empty prompt field to every clip. Thus, *text alignment* is uninformative and *dynamic degree* measures motion magnitude rather than perceptual quality, so we evaluate three video quality and consistency metrics: *visual quality, temporal consistency*, and *factual consistency*.

As detailed in Tab. S1, NERVE outperforms NEvo across all three quality axes: pooled medians rise from 2.09 to 2.52 on visual quality (exceeding NEvo in both median and mean across all 6*/*6 ROIs), from 1.77 to 2.17 on temporal consistency (higher median in 5*/*6 ROIs and higher mean in 6*/*6 ROIs), and from 1.75 to 2.02 on factual consistency (higher median and mean in all 6*/*6 ROIs). As an extra check on the possible influence of prompt input, we evaluated four representative clips (V1 and PPA for both methods) under a neutral placeholder prompt (`”A video.”`). This changes visual quality and temporal consistency by

**Table S1.** Per-ROI and pooled VideoScore-v1.1 results across all quality and consistency metrics. Per-ROI cells show median and mean ± SD; pooled rows show medians with 95% ROI-stratified percentile-bootstrap CIs (10,000 resamples) alongside mean ± SD. at most 0.0625 (0.21875 max difference on factual consistency).

|  |  | Visual quality |  | Temporal consistency |  | Factual consistency |  |
| ROI | Method | Median | Mean ± SD | Median | Mean ± SD | Median | Mean ± SD |
|---|---|---|---|---|---|---|---|
| V1 | NEvo | 2.56 | 2.53 ± 0.15 | **2.63** | 2.56 ± 0.28 | 2.41 | 2.38 ± 0.18 |
|  | NERVE | **2.75** | **3.00 ± 0.48** | 2.59 | **2.84 ± 0.59** | **2.42** | **2.69 ± 0.64** |
| FFA | NEvo | 2.09 | 2.13 ± 0.14 | 1.84 | 1.88 ± 0.12 | 1.84 | 1.85 ± 0.10 |
|  | NERVE | **2.53** | **2.53 ± 0.17** | **2.27** | **2.29 ± 0.17** | **2.07** | **2.10 ± 0.14** |
| EBA | NEvo | 2.03 | 2.02 ± 0.13 | 1.61 | 1.56 ± 0.17 | 1.48 | 1.52 ± 0.16 |
|  | NERVE | **2.20** | **2.26 ± 0.19** | **1.83** | **1.79 ± 0.17** | **1.68** | **1.71 ± 0.13** |
| MT | NEvo | 1.97 | 1.97 ± 0.07 | 1.46 | 1.45 ± 0.19 | 1.38 | 1.45 ± 0.16 |
|  | NERVE | **2.20** | **2.47 ± 0.56** | **1.76** | **1.97 ± 0.60** | **1.72** | **1.92 ± 0.62** |
| PPA | NEvo | 2.48 | 2.40 ± 0.20 | 2.39 | 2.25 ± 0.30 | 2.29 | 2.16 ± 0.23 |
|  | NERVE | **2.65** | **2.73 ± 0.28** | **2.61** | **2.67 ± 0.37** | **2.35** | **2.46 ± 0.36** |
| pSTS | NEvo | 2.03 | 2.05 ± 0.07 | 1.54 | 1.54 ± 0.08 | 1.53 | 1.54 ± 0.08 |
|  | NERVE | **2.34** | **2.32 ± 0.17** | **2.05** | **1.98 ± 0.26** | **1.93** | **1.89 ± 0.24** |
| Pooled (*n* = 48) | NEvo | 2.09 [2.05, 2.14] | 2.18 ± 0.24 | 1.77 [1.71, 1.81] | 1.87 ± 0.46 | 1.75 [1.72, 1.78] | 1.82 ± 0.38 |
|  | NERVE | **2.52** [2.45, 2.59] | **2.55 ± 0.42** | **2.17** [2.09, 2.28] | **2.26 ± 0.55** | **2.02** [1.98, 2.12] | **2.13 ± 0.52** |

#### Efficiency

All timing runs executed on NVIDIA A40 GPUs. For NERVE, each run’s time is reconstructed serially as the sum of its five successful generation durations (13.10 min median generation-only across five seeds) plus enhanced-EPFL scoring of the five candidates and one historical EPFL scorer initialization (60.04 s) per group. For NEvo, time equals the full A40 search time, including all 400 image and 200 video evaluations and enhanced-EPFL scoring.

NERVE finishes a run in 14.5 min median versus 91.1 min median for NEvo, yielding 4.14 vs. 0.66 selected videos per GPU-hour, a 6.3× speedup.

### D. Exploratory Activation Minimization Across Visual ROIs

To test whether continuous conditioning guidance can also suppress predicted neural activity, we reverse the sign of the Stage 1 gradient update in Eq. (2), setting 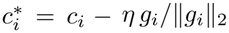, to minimize the EPFL readout for each target ROI. Alongside the six ROIs from Sec. B, we also include the scene-selective occipital place area (OPA). For each ROI, we run four random seeds, select the Stage 2 video with the lowest EPFL readout, and score that video against the 5,000-video MiT v2 reference on both guiding EPFL and held-out V-BEAR. Lower percentiles indicate stronger suppression relative to natural videos. Table S2 lists the resulting percentiles, and Fig. S2 shows the selected videos and raw distributions.

**Table S2.** Natural-reference percentiles for activation-minimized videos. Lower percentiles indicate stronger suppression relative to 5,000 MiT v2 natural clips. V-BEAR was held out during both generation and seed selection.

| Target ROI | EPFL (guiding) | V-BEAR (held-out) |
|---|---|---|
| FFA | 0.00% | 1.88% |
| EBA | 0.06% | 1.06% |
| PPA | 0.00% | 0.04% |
| OPA | 0.06% | 2.50% |
| MT | 5.00% | 20.04% |
| pSTS | 20.04% | 9.14% |
| V1 | 0.56% | 69.54% |

Under the guiding EPFL encoder, every selected video falls well below the 50% natural median, reaching below the 1% percentile on FFA, EBA, PPA, OPA, and V1 and more moderate suppression on MT (5.00%) and pSTS (20.04%). Held-out V-BEAR likewise places the FFA, EBA, PPA, OPA, MT, and pSTS minima in the lower tail or lower half of its natural reference distribution, whereas the V1 minimum scores above the V-BEAR median (69.54%). Suppression therefore transfers broadly across higher-level visual regions, though early visual V1 differs between the two encoders.

Visually, the minimized clips remove the features each region prefers in ways tailored to the target ROI. Scene-suppressed PPA and OPA clips replace background environments with tight close-ups of speaking faces, whereas face-, body-, and motion-suppressed FFA, EBA, and MT clips remove body and camera movement. The V1 minimum becomes a dim, low-contrast indoor scene, while the pSTS minimum develops repetitive visual patterns. Because this four-seed exploratory test selects minima without a paired unguided control, we treat these examples as qualitative descriptions of suppressive guidance rather than formal causal effect estimates.

**Figure S2.**
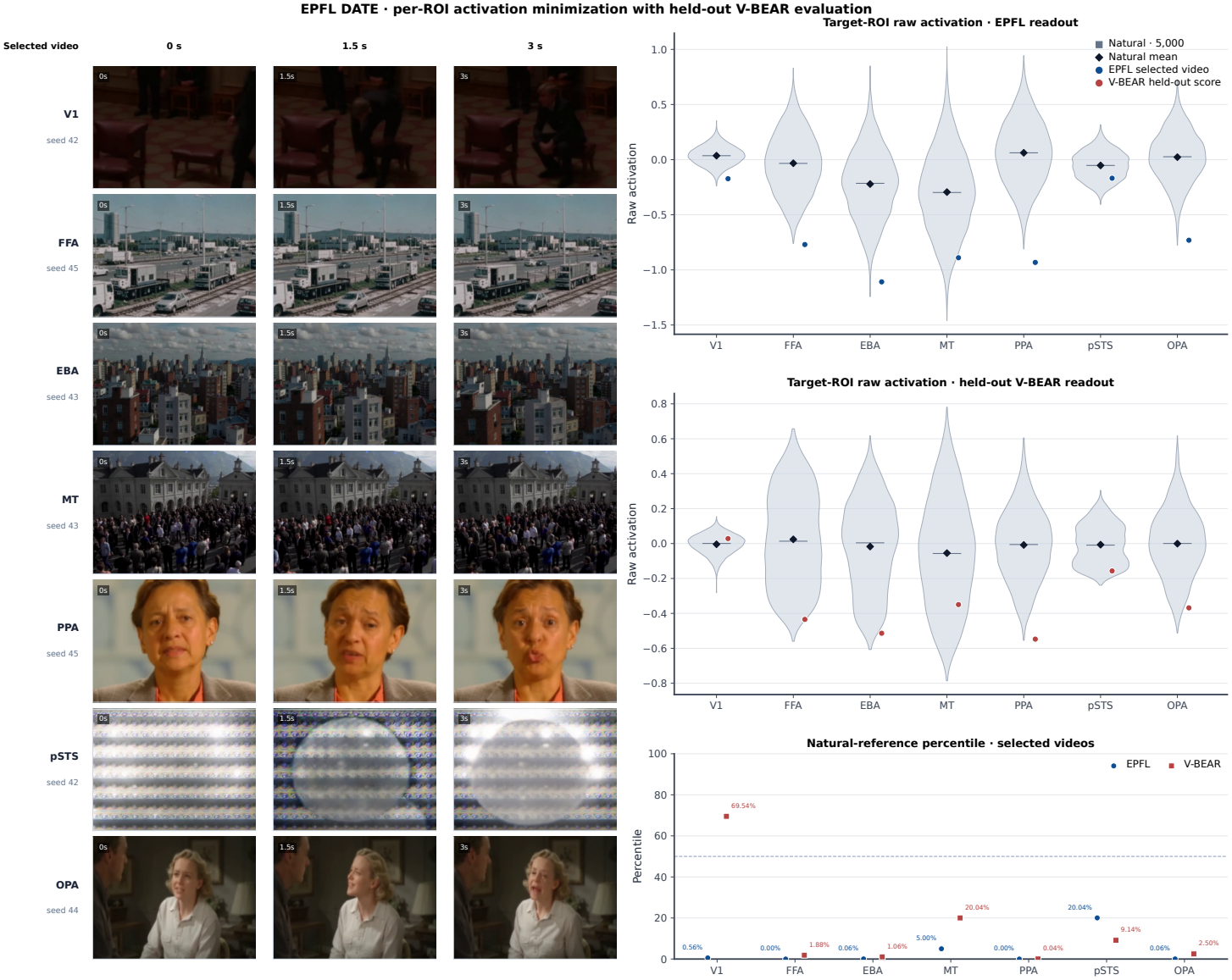
Exploratory activation minimization across visual ROIs. Each row shows frames from the lowest-scoring Stage 2 video among four EPFL-guided seeds for the target ROI, alongside its raw readout and percentile against 5,000 MiT v2 natural videos on guiding EPFL and held-out V-BEAR. V-BEAR was used strictly as a held-out evaluator and did not guide or select videos.

**Table S3.** Summary of the three guidance variants compared in Sec. E.

| Method | Guided variable | Stage 1 update rule |
|---|---|---|
| DATE (ours) | Positive video text conditioning *c<sub>i</sub>* | Applies one ℓ<sub>2</sub>-normalized gradient-ascent step of radius *η* = 50 on *c<sub>i</sub>* per denoising step (Eq. (2)), with no direct gradient added to the video latent *z<sub>i</sub>*. |
| RMS | Noisy video latent *z<sub>i</sub>* | Keeps text conditioning *c<sub>i</sub>* fixed at the empty prompt and adds a root-mean-square (RMS) normalized brain gradient directly to *z<sub>i</sub>* with step ratio 1.2. |
| DATE+RMS | Both *c<sub>i</sub>* and *z<sub>i</sub>* | Applies the DATE text-conditioning update (*η* = 50) and the RMS-normalized video-latent update (ratio 1.2) together at each Stage 1 step. |

**Figure S3.**
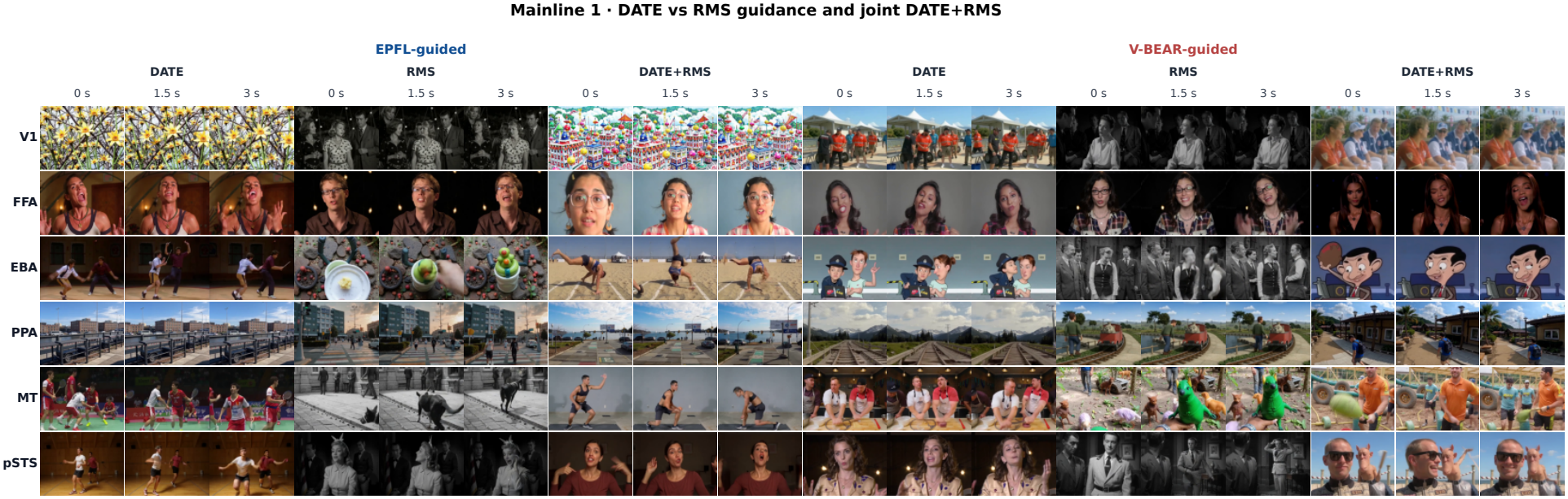
Representative videos for DATE, RMS, and DATE+RMS guidance. Frame strips at 0, 1.5, and 3 s across six visual ROIs, two guiding encoders (EPFL and V-BEAR), and three guidance variants. Each strip displays the video with the highest matched-encoder target activation among seeds 42–46.

### E. DATE, RMS, and Joint DATE+RMS Guidance Comparison

In Sec. 3.1, we steer flow matching by updating continuous text conditioning rather than pushing brain gradients directly into video latents. Here we test that design choice in a paired three-way comparison across the six visual ROIs (V1, FFA, EBA, PPA, MT, and pSTS), two guiding encoders (EPFL and V-BEAR), and five matched initial-noise seeds (42–46), totaling 180 generated videos (60 per method).

#### Guidance variants

As summarized in Tab. S3, the three variants differ only in which variable receives the brain encoder’s gradient during Stage 1:

##### 1. DATE (text-conditioning guidance, used in NERVE)

Adapting Diffusion Adaptive Text Embedding (DATE) [44] to flow matching, we update only the positive video text conditioning *c*_*i*_ once per Stage 1 step with *ℓ*_2_ step radius *η* = 50 (Eq. (2)). These runs correspond to the first five-seed group (42–46) from our cortical ROI benchmark (Sec. 4.1).

##### 2. RMS (direct video-latent guidance)

Text conditioning stays frozen at the empty prompt *c*_0_. Instead, at each Stage 1 step we backpropagate the target ROI score with respect to the video latent and apply a root-mean-square (RMS) normalized latent update with step ratio 1.2.

##### 3. DATE+RMS (joint conditioning and latent guidance)

Both the text-conditioning update (*η* = 50) and the RMS-normalized video-latent update (ratio 1.2) are applied at every Stage 1 step.

All 180 runs use identical LTX-2.3 settings (Sec. A) and share bit-identical initial Gaussian noise latents for each seed, so differences arise solely from the guidance rule. Every Stage 2 video is evaluated on both EPFL and V-BEAR against each encoder’s 5,000-video MiT v2 reference distribution.

#### Findings

Figure S3 compares representative video frames across the three variants, Fig. S4 plots all paired seed trajectories, and Tab. S4 reports per-ROI percentile differences relative to pure DATE. Averaged across all 60 paired seed, encoder, and ROI comparisons, pure RMS lowers matched-encoder percentiles by 9.22 percentage points (SD = 22.09) and held-out percentiles by 3.60 points (SD = 26.31) relative to pure DATE. Adding latent updates on top of text-conditioning updates (DATE+RMS) likewise lowers mean matched percentiles by 7.63 points (SD = 24.31) and mean held-out percentiles by 2.19 points (SD = 28.22), with especially sharp drops under V-BEAR guidance on EBA, MT, and pSTS, where direct latent perturbations often distort scene structure or motion (Fig. S3). Guiding continuous text conditioning alone therefore achieves higher average target activation with fewer observed visual artifacts than the tested latent-guidance alternatives.

**Figure S4.**
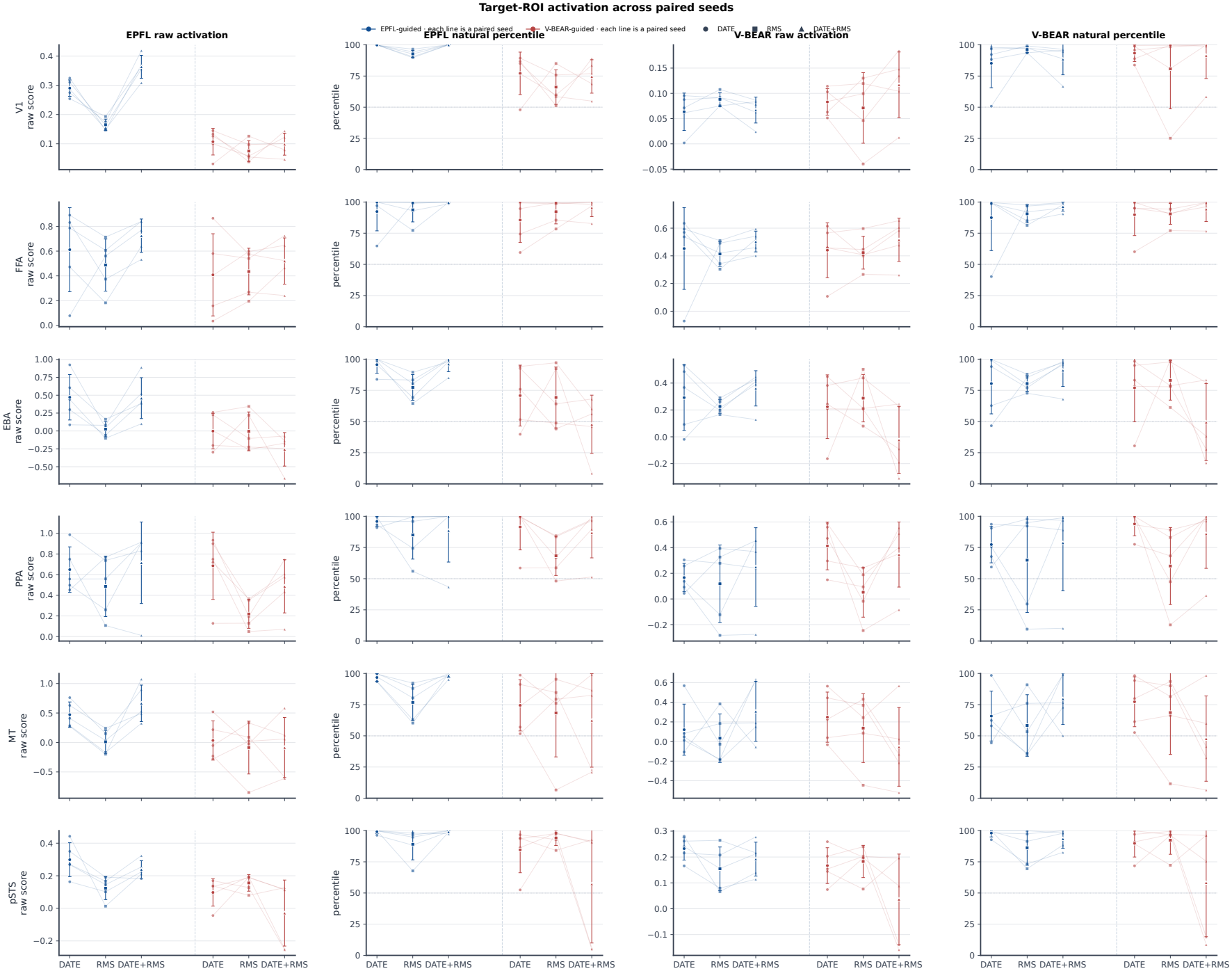
Target-ROI raw activations and natural-reference percentiles across DATE, RMS, and DATE+RMS. Rows correspond to target ROIs, and columns show EPFL raw score, EPFL percentile, V-BEAR raw score, and V-BEAR percentile. Blue and red mark EPFL and V-BEAR guidance; circles, squares, and triangles mark DATE, RMS, and DATE+RMS. Thin lines connect identical noise seeds, and large markers show mean ± SD across seeds 42–46.

**Table S4.** Paired natural-reference percentile differences relative to pure DATE. Entries report mean ± SD percentage-point changes across paired seeds 42–46; negative values indicate lower percentiles than DATE.

| Guiding encoder | Target ROI | RMS − DATE (matched) | DATE+RMS − DATE (matched) | RMS − DATE (held-out) | DATE+RMS − DATE (held-out) |
|---|---|---|---|---|---|
| EPFL | V1 | −7.1 ± 3.0 | +0.1 ± 0.1 | +11.1 ± 18.0 | +3.2 ± 9.5 |
| EPFL | FFA | +1.4 ± 20.0 | +7.3 ± 15.7 | +3.1 ± 30.6 | +8.9 ± 27.9 |
| EPFL | EBA | −18.2 ± 13.2 | +0.5 ± 10.7 | +0.0 ± 24.6 | +10.6 ± 23.1 |
| EPFL | PPA | −10.8 ± 20.8 | −7.3 ± 27.5 | −12.6 ± 38.8 | +1.4 ± 37.0 |
| EPFL | MT | −20.0 ± 11.5 | +1.7 ± 2.9 | −7.6 ± 36.2 | +13.8 ± 15.9 |
| EPFL | pSTS | −10.1 ± 12.6 | −0.1 ± 2.0 | −11.7 ± 13.1 | −4.6 ± 5.8 |
| V-BEAR | V1 | −12.6 ± 27.8 | −1.9 ± 13.8 | −11.1 ± 28.3 | −2.5 ± 19.5 |
| V-BEAR | FFA | +0.6 ± 9.9 | +4.5 ± 7.0 | +6.6 ± 8.4 | +9.9 ± 15.8 |
| V-BEAR | EBA | +6.0 ± 36.9 | −27.5 ± 18.5 | −1.5 ± 33.8 | −23.0 ± 11.2 |
| V-BEAR | PPA | −33.8 ± 35.0 | −7.9 ± 32.4 | −23.1 ± 19.7 | −4.6 ± 28.2 |
| V-BEAR | MT | −8.7 ± 21.3 | −29.6 ± 27.7 | −6.1 ± 32.2 | −12.1 ± 39.9 |
| V-BEAR | pSTS | +2.5 ± 15.1 | −31.5 ± 50.5 | +9.5 ± 21.6 | −27.4 ± 56.1 |

**Figure S5.**
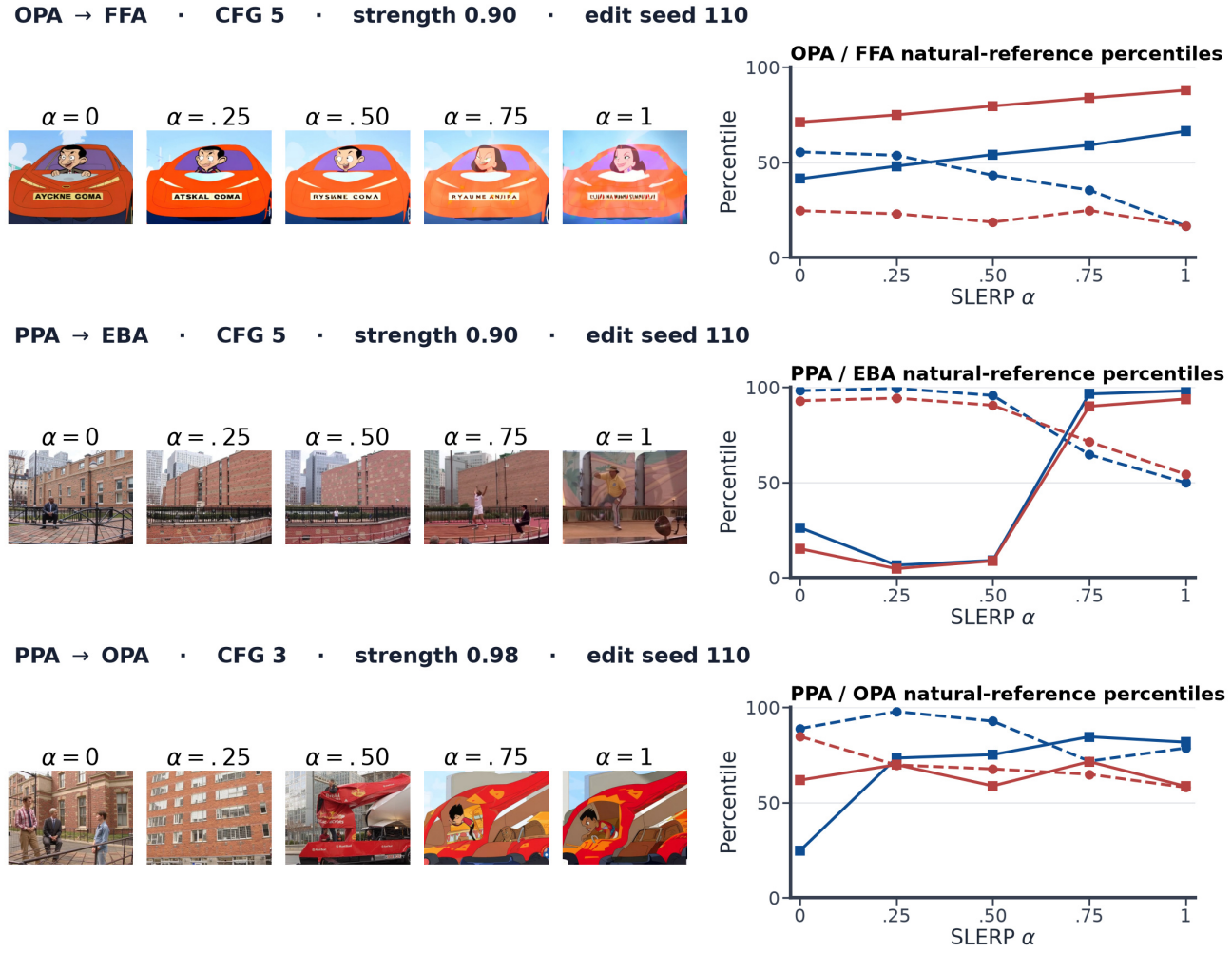
Representative ROI-to-ROI soft-prompt interpolation videos and activation curves. Each row shows one route with its Stage 1 CFG scale, SDEdit strength, and edit seed. *Left:* Midpoint frames at 1.5 s from clips edited at *α* ∈ {0, 0.25, 0.50, 0.75, 1}. *Right:* Source-ROI (dashed circles) and target-ROI (solid squares) natural-reference percentiles under guiding EPFL (blue) and held-out V-BEAR (red), computed against 5,000 MiT v2 natural clips.

### F. Additional ROI-to-ROI Interpolation Results

#### Settings for the main-paper paths

In Sec. 4.3 and Fig. 5c,d, we combine SLERP interpolation between two frozen ROI soft prompts *c*_A_ and *c*_B_ (Eq. (4)) with SDEdit noise-and-denoise video editing [38]. Starting from a generated video for the source ROI, SDEdit re-noises the video latent to a chosen noise strength in [0, 1] and denoises it under the interpolated soft prompt *c*(*α*) for *α* ∈ {0, 0.25, 0.50, 0.75, 1} without computing any brain gradients. Table S5 lists the edit seed, Stage 1 CFG scale, and SDEdit noise strength used for each of the four EPFL paths in Fig. 5c,d.

**Table S5.** Sampling parameters for the four ROI-to-ROI soft-prompt interpolation paths in Fig. 5c,d.

| ROI path | Edit seed | Stage 1 CFG | SDEdit strength |
|---|---|---|---|
| PPA → FFA | 110 | 3 | 0.90 |
| PPA → MT | 100 | 3 | 0.90 |
| MT → PPA | 101 | 3 | 0.90 |
| OPA → pSTS | 102 | 3 | 0.90 |

#### Representative trajectories from the expanded 19-route screen

To illustrate both successful cross-encoder transitions and cases where encoders disagree, Fig. S5 shows three single-seed routes from an expanded 19-route EPFL soft-prompt interpolation screen. For each route, we hold the post-selected source and target soft prompts, source video, and edit seed (110) fixed while editing independently at each interpolation weight *α* ∈ {0, 0.25, 0.50, 0.75, 1}. The OPA→FFA and PPA→EBA routes use Stage 1 CFG 5 and SDEdit strength 0.90, whereas PPA→OPA uses Stage 1 CFG 3 and SDEdit strength 0.98. Every generated clip is scored on both EPFL and held-out V-BEAR against each encoder’s 5,000-video MiT v2 reference; for OPA, EPFL uses the Natural Scenes Dataset (NSD) functional mask while V-BEAR uses its subject-specific BMD mask.

The three routes highlight three distinct regimes. On OPA→FFA, target FFA percentiles rise smoothly alongside the appearance of a foreground person and face under both EPFL and V-BEAR. On PPA→EBA, architectural streetscapes shift sharply toward full-body human figures near the upper end of *α*, producing a synchronized late jump on both encoders. By contrast, on PPA→OPA, two scene-selective regions with overlapping preferences yield rising OPA percentiles on the guiding EPFL encoder that are not mirrored by held-out V-BEAR, illustrating how cross-encoder disagreement can emerge between closely related cortical areas.

### G. Extended Analysis of Fine-Grained STS Disentanglement

This section provides full derivations, method ablations, cortical mask definitions, and extended experiments supporting our fine-grained study of the superior temporal sulcus (STS) in Sec. 4.4 and Fig. 6. Specifically, we study functional separation between posterior STS (pSTS) and anterior STS (aSTS), as well as between the left hemisphere (LH) and right hemisphere (RH). Across all STS experiments and cross-ROI controls, our dataset comprises *N* = 996 unique synthesized videos (736 paired guided runs), evaluated against 5,000 MiT v2 natural clips (including *n* = 566 clips depicting humans profiled with dense optical flow) and complemented by multimodal fMRI readout analyses across 27 human participants (761,418 fMRI repetition times, TRs) spanning 71 Schaefer-1000 STS parcels (37 in LH and 34 in RH). The pooled *N* = 996 corpus also includes videos from earlier exploratory runs. Unless stated otherwise, *p*-values for paired seed or within-subject comparisons throughout this section are from two-sided paired *t*-tests.

#### G.1. Motivation and Formulation of Disentangled Guidance

##### Why simpler multi-ROI objectives fall short

When probing two neighboring subdivisions or hemispheric homologues *A* and *B*, three straightforward guidance objectives run into systematic problems:

###### 1. Single-ROI maximization (*S*_*A*_)

In natural videos, pSTS and aSTS as well as left and right STS share substantial positive correlation (*r*_*AB*_ = 0.44 on EPFL and 0.68 on V-BEAR between bilateral pSTS and aSTS, and *r*_*AB*_ = 0.94 on EPFL and 0.93 on V-BEAR between LH and RH pSTS; Tab. S6) because any clip showing people activates both areas. Maximizing *S*_*A*_ alone follows this shared mode and strongly drives *B*. Single-hemisphere guidance can also produce stronger predicted responses in the opposite hemisphere. To quantify hemispheric balance, we define the standardized hemispheric laterality index LI_*z*_ = *z*_LH_ − *z*_RH_, where positive values indicate left-hemisphere dominance and negative values indicate right-hemisphere dominance. Under single-ROI LH pSTS guidance, LI_*z*_ remains negative at −0.42*z* on EPFL and −0.22*z* on V-BEAR across *n* = 8 seeds.

###### 2. Unweighted score subtraction (*S*_*A*_ − *S*_*B*_) [19, 36]

Raw encoder readouts often differ sharply in scale across regions due to fMRI signal-to-noise ratios and ridge shrinkage. Across 5,000 natural videos in V-BEAR, for instance, *σ*_pSTS_ = 0.1138 is 4.31× larger than *σ*_aSTS_ = 0.0264. Subtracting *S*_pSTS_ from *S*_aSTS_ with unit weight makes −*S*_pSTS_ dominate the gradient, collapsing target aSTS activation, whereas subtracting *S*_aSTS_ from *S*_pSTS_ is too weak to remove aSTS co-activation. Moreover, whenever 0 *< r*_*AB*_ *<* 1, subtracting 100% of *B* overpenalizes *B* rather than removing only the component shared with *A*.

###### 3. Online per-step gradient projection

Projecting *g*_*A,i*_ orthogonally to *g*_*B,i*_ at each denoising step *i* via 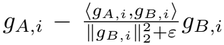 requires two separate backward passes through the brain encoder, video decoder V, and 22B transformer at every conditioning update, adding roughly 50% Stage 1 runtime overhead. In addition, early denoising previews 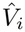 at high noise (*σ*_*i*_ ≈ 1) are blurry, causing the step-wise projection weight to swing widely across steps without optimizing any stationary scalar objective.

##### FWL regression-residual derivation

To address all three issues, we follow regressor orthogonalization in classical fMRI general linear models [17, 42] and apply the Frisch–Waugh–Lovell (FWL) theorem [16, 35] in readout score space over the natural video distribution *p*_nat_ (Sec. 3.1). We decompose *S*_*A*_(*V*) into the part linearly predicted by *S*_*B*_(*V*) across natural videos plus an orthogonal residual *S*_*A*⊥*B*_(*V*) by solving the ordinary least-squares (OLS) problem:

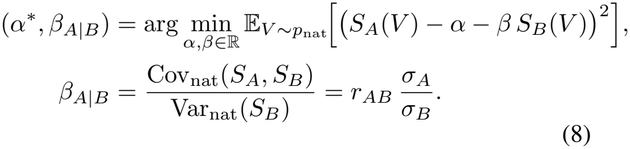

Before running any guided synthesis, we pass the *M* = 5,000 MiT v2 reference videos 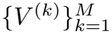 once through the frozen brain encoder to record score pairs 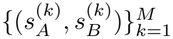, where 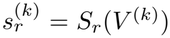, and compute the empirical covariance, variance, and OLS slope:

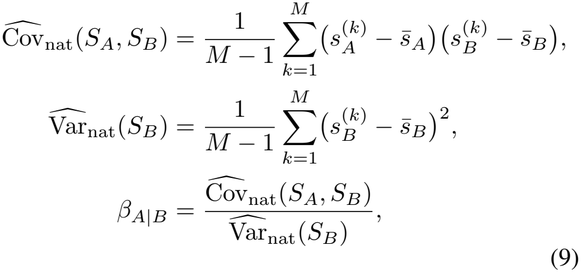

with 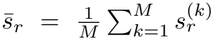. Dropping the constant intercept 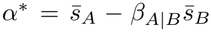, which has zero gradient, yields 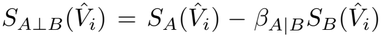 in Eq. (5). This objective has three useful properties. First, for the exact empirical OLS coefficient, its empirical covariance with *S*_*B*_ across natural videos is zero, 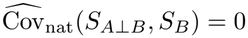. Second, writing *β*_*A*|*B*_ = *r*_*AB*_(*σ*_*A*_*/σ*_*B*_) shows that *σ*_*A*_*/σ*_*B*_ automatically converts *S*_*B*_ into *S*_*A*_’s scale while *r*_*AB*_ penalizes *B* in proportion to natural co-activation, reducing to single-ROI guidance (*β*_*A*|*B*_ = 0) when *r*_*AB*_ = 0. Third, because *β*_*A*|*B*_ is fixed offline, differentiating 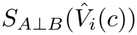 requires only a single backward pass, matching single-ROI runtime (164.5 s vs. 167.8 s and identical 23.54 GiB peak GPU memory on LTX-2.3 with EPFL).

##### Equivalence to feature-covariance readout orthogonalization

When an encoder maps a video to shared features *ϕ*(*V*) ∈ ℝ^*d*^ followed by linear ROI readouts 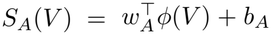 and 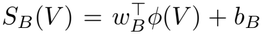, substituting into Eq. (5) gives

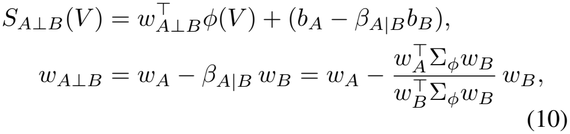

where Σ_*ϕ*_ = Cov_nat_(*ϕ*(*V*)) is the natural feature covariance matrix. Because 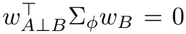, our output-space FWL residual is algebraically identical to Gram–Schmidt orthogonalization of readout vector *w*_*A*_ against *w*_*B*_ under the Σ_*ϕ*_-weighted inner product, without ever estimating or storing Σ_*ϕ*_ ∈ ℝ^*d*×*d*^. Table S6 reports exact empirical OLS slopes for the three cortical encoders and documents pilot coefficients used in early synthesis experiments.

**Table S6.** Exact empirical OLS slopes *β*_*A*|*B*_ over *M* = 5,000 MiT v2 natural videos. Opposite-direction exact slopes satisfy 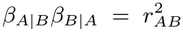 (natural correlation *r*_*AB*_ in parentheses for EPFL and V-BEAR). **Implementation note:** Early bilateral EPFL pSTS⊥aSTS and aSTS⊥pSTS synthesis used fixed pilot coefficients 1.10 and 0.20, respectively, rather than exact OLS values 1.1119 and 0.1762. BrainLoRA values are computed for the `refit`_*l*_*ast*_*s*_*hared*.*ptreadoutusedf orevaluation*.*AllotherreportedEPFLandV* − *BEARguidancecoefficientsmatchtheempiricalOLSvaluesshown*.

| Target (*A* ⊥ *B*) | Objective | EPFL | V-BEAR | BrainLoRA |
|---|---|---|---|---|
| pSTS ⊥ aSTS | *S*<sub>pSTS</sub> − *βS*<sub>aSTS</sub> | 1.1119 (0.44) | 2.9176 (0.68) | 0.7597 |
| aSTS ⊥ pSTS | *S*<sub>aSTS</sub> − *βS*<sub>pSTS</sub> | 0.1762 (0.44) | 0.1574 (0.68) | 0.6622 |
| LH pSTS ⊥ RH | *S*<sub>lh_pSTS</sub> − *βS*<sub>rh_pSTS</sub> | 0.8444 (0.94) | 0.7317 (0.93) | 0.8716 |
| RH pSTS ⊥ LH | *S*<sub>rh_pSTS</sub> − *βS*<sub>lh_pSTS</sub> | 1.0460 (0.94) | 1.1838 (0.93) | 0.9444 |
| LH aSTS ⊥ RH | *S*<sub>lh_aSTS</sub> − *βS*<sub>rh_aSTS</sub> | 0.3630 (0.81) | 0.1133 (0.27) | 0.8352 |
| RH aSTS ⊥ LH | *S*<sub>rh_aSTS</sub> − *βS*<sub>lh_aSTS</sub> | 1.8255 (0.81) | 0.6642 (0.27) | 0.9402 |

##### Paired ablation against score subtraction and online gradient projection

We test these predictions in a paired benchmark across 10 initial-noise seeds (0–4 and 42–46, with identical initial noise latents across methods) for both guiding encoders and both target directions (targeting pSTS while suppressing aSTS, and targeting aSTS while suppressing pSTS). Here we denote a Stage 1 conditioning schedule by *K* × DATE-*η*_sub_, meaning *K* sequential inner conditioning updates of *ℓ*_2_ radius *η*_sub_ at each denoising step for a total step budget *R* = *Kη*_sub_ (full equation in Sec. G.3); EPFL runs use 3 × DATE-20 (*R* = 60) and V-BEAR runs use 1 × DATE-60 (*R* = 60). On every seed, we compare four formulations alongside unguided LTX-2.3 (160 guided plus 10 unguided videos = 170 clips): Single-ROI (*S*_*A*_), Score Subtraction (*S*_*A*_ − *S*_*B*_), Online Gradient Projection (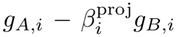 with 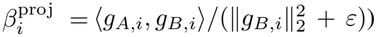, and our FWL Disentangled Guidance (*S*_*A*_ − *β*_*A*|*B*_*S*_*B*_).

To evaluate each clip cleanly, we measure three complementary quantities in addition to individual ROI *z*-scores and dense optical flow: (i) the standardized FWL residual drive *z*_*A*|*B*_, defined by standardizing *S*_*A*⊥*B*_ to zero mean and unit SD over the 5,000 MiT v2 clips; (ii) the paired double-dissociation separation Δ(Δ*z*) = (*z*_pSTS_ − *z*_aSTS_)_pSTS-target_ − (*z*_pSTS_ − *z*_aSTS_)_aSTS-target_ between paired pSTS-targeted and aSTS-targeted runs from the same noise seed; and (iii) frame-only vision-language model (VLM) ratings (0–10) from Gemma 3 12B, presented in shuffled order without ROI or method labels, for overall visual quality *Q* and naturalness. Table S7 and Fig. S6 show three clear results:

###### 1. Highest cross-encoder separation

Across the 10 paired seeds, FWL achieves the largest double-dissociation separation Δ(Δ*z*) under both EPFL guidance (+4.45*z* on EPFL, +2.55*z* on V-BEAR, and +2.10*z* on BrainLoRA; 10*/*10 seed wins in each, *p* ≤ 1.2×10^−6^) and V-BEAR guidance (+2.17*z* on V-BEAR and +2.42*z* on held-out EPFL; 10*/*10 wins, *p* ≤ 2.0 × 10^−4^; Fig. S6a). By contrast, single-ROI V-BEAR guidance barely separates the two regions (+0.50*z* on V-BEAR and +0.06*z* on EPFL).

###### 2. Score subtraction suffers scale collapse

Because *σ*_pSTS_*/σ*_aSTS_ is 2.51× on EPFL and 4.31× on V-BEAR, unweighted *S*_aSTS_ − *S*_pSTS_ penalizes pSTS 5.0× to 6.4× more strongly than FWL. Target aSTS activation consequently drops from +2.80*z* (FWL) to +0.79*z* on EPFL (*p* = 3.9 × 10^−5^) and from +2.49*z* to +0.67*z* on V-BEAR (*p* = 6.6 × 10^−4^; Fig. S6b), replacing close-up faces with distant crowds or empty scenes (Fig. S6f). In the reverse direction on V-BEAR, unit weight 1.0 is 2.92× weaker than *β*_pSTS|aSTS_ = 2.92 and leaves strong aSTS leakage (+1.15*z* vs. −0.23*z* for FWL, *p* = 3.2 × 10^−3^; Fig. S6g). Pooled across both directions (*n* = 20 per encoder), FWL achieves significantly higher residual drive *z*_*A*|*B*_ than score subtraction on both EPFL (+2.61*z* vs. +1.83*z, p* = 4.4 × 10^−3^) and V-BEAR (+1.70*z* vs. +0.83*z, p* = 1.3 × 10^−3^).

###### 3. Online projection is noisy, slower, and hurts naturalness

Along noisy denoising steps, 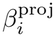 swings between −12.26 and +9.70 on V-BEAR pSTS (within-trajectory SD 1.77 vs. fixed *β* = 2.92) and between −1.51 and +3.97 on EPFL pSTS (Fig. S6c). Under V-BEAR guidance, these unstable updates lower VLM naturalness to 6.83 (*Q* = 6.97), compared with 7.63 (*Q* = 7.42) for FWL (Fig. S6d), and occasionally create tiled grid artifacts (Fig. S6g). Requiring two backward passes per substep also slows Stage 1 by 55.1% on EPFL (231.8 s vs. 149.5 s) and 46.0% on V-BEAR (107.7 s vs. 73.8 s; Fig. S6e). Across all 40 clips per method, FWL runs at 1.00× single-ROI speed while achieving the highest mean quality (7.57) and naturalness (7.85).

**Figure S6.**
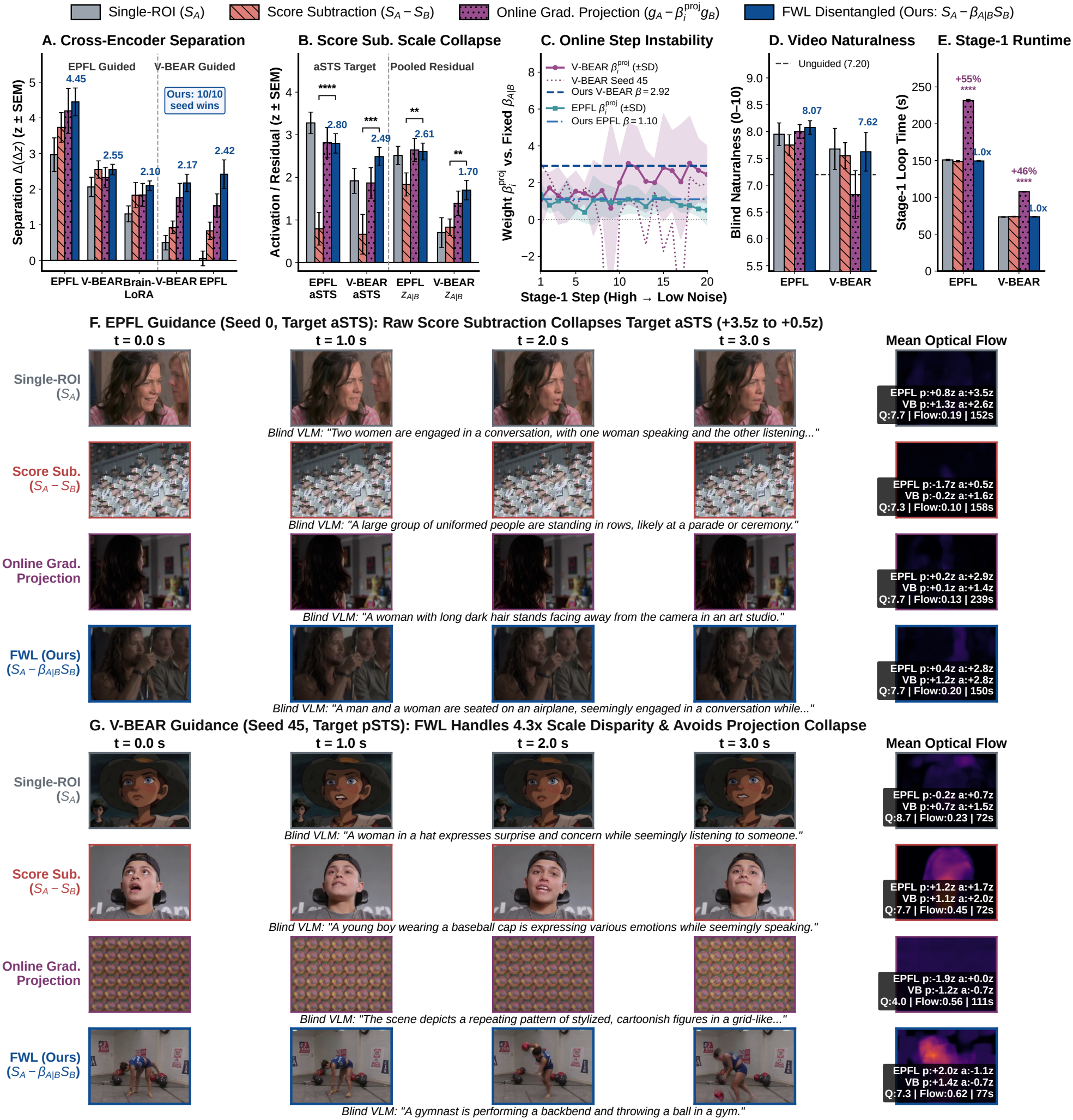
Paired comparison of FWL disentangled guidance against single-ROI maximization, score subtraction, and online gradient projection (10 paired seeds per direction, 160 guided videos). **(a)** Paired double-dissociation separation Δ(Δ*z*) across evaluators, where FWL wins 10*/*10 seed pairs in all five comparisons. **(b)** Under readout scale disparity (*σ*_pSTS_*/σ*_aSTS_ = 2.51× on EPFL and 4.31× on V-BEAR), unweighted subtraction *S*_aSTS_ − *S*_pSTS_ collapses target aSTS activation and lowers pooled residual drive *z*_*A*|*B*_ (^*\*\**^*p <* 0.005). **(c)** Step-wise online projection weights 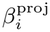 fluctuate widely across denoising steps, whereas FWL uses a fixed offline slope *β*_*A*|*B*_. **(d, e)** Shuffled frame-only Gemma 3 12B naturalness scores and Stage 1 runtimes (+55% and +46% overhead for two-pass online projection vs. 1.0× single-pass runtime for FWL). **(f, g)** Paired-seed examples showing score subtraction collapsing target aSTS into a distant crowd (EPFL Seed 0) or failing to suppress speech (V-BEAR Seed 45), online projection producing tiled artifacts (V-BEAR Seed 45), and FWL isolating calm social listening vs. full-body gym motion.

**Table S7.** Paired ablation of four guidance formulations on bilateral STS synthesis (*n* = 10 matched seeds per cell; 160 guided plus 10 unguided videos). Neural responses are reported in natural-video *z*-units (mean ± SD) across all three cortical evaluators. Here 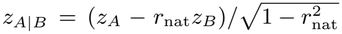 is a common post-hoc residual metric applied to all four methods, independent of their guidance coefficients. The evaluation uses *r*_nat_ = 0.4396 (EPFL) and 0.6777 (V-BEAR), close to the full-precision natural-video correlations 0.442663 and 0.677608, respectively. Δ(Δ*z*) is the paired double-dissociation separation, Flow is Farnebäck optical flow (px/step), *Q* / Nat are shuffled frame-only Gemma 3 12B quality and naturalness scores (0–10), and Stage 1 is the guidance loop runtime.

| Encoder | Target | Method | EPFL pSTS | EPFL aSTS | V-BEAR pSTS | V-BEAR aSTS | BrainLoRA pSTS | BrainLoRA aSTS | *z*<sub>*A*\|*B*</sub> | Flow | *Q* / Nat (Stage 1) |
|---|---|---|---|---|---|---|---|---|---|---|---|
| None | Baseline | Unguided LTX-2.3 | +0.43 ± 0.88 | +0.82 ± 1.17 | +0.90 ± 0.97 | +1.47 ± 1.20 | +0.79 ± 0.61 | +0.66 ± 1.34 | N/A | 0.30 | 7.47 / 7.20 (N/A) |
| EPFL<br>(3 × DATE-20,<br>*σ*<sub>*p*</sub>/*σ*<sub>*a*</sub> = 2.51×) | pSTS ↑<br>(supp. aSTS) | Single-ROI (*S*<sub>*A*</sub>) | +2.45 ± 0.67 | +1.46 ± 0.65 | +2.13 ± 0.41 | +1.50 ± 0.50 | +1.09 ± 0.61 | +0.78 ± 0.60 | +2.02 | 0.79 | 7.57 / 7.90 (149.9 s) |
|  |  | Score Sub. (*S*<sub>*A*</sub> − *S*<sub>*B*</sub>) | +2.15 ± 1.02 | −0.41 ± 1.12 | +1.51 ± 1.26 | +0.08 ± 1.19 | +1.09 ± 0.43 | −0.25 ± 0.99 | +2.60 | 0.85 | 7.67 / 8.00 (148.5 s) |
|  |  | Online Grad. Proj. | +2.36 ± 0.77 | +0.24 ± 1.04 | +1.97 ± 0.40 | +0.92 ± 0.60 | +1.05 ± 0.57 | −0.14 ± 0.74 | +2.51 | 0.81 | 7.72 / 8.05 (235.2 s) |
|  |  | **FWL (Ours,** *β* = 1.10**)** | +**2.06 ± 0.97** | −**0.37 ± 0.81** | +1.45 ± 1.02 | +0.33 ± 0.85 | +1.06 ± 0.77 | −**0.60 ± 0.81** | +2.48 | 0.79 | **7.68 / 8.15** (**150.9** s) |
|  | aSTS ↑<br>(supp. pSTS) | Single-ROI (*S*<sub>*A*</sub>) | +1.31 ± 0.53 | +3.28 ± 0.80 | +1.31 ± 0.46 | +2.75 ± 0.36 | +1.22 ± 0.74 | +2.22 ± 0.88 | +3.01 | 0.18 | 7.70 / 8.00 (151.9 s) |
|  |  | Score Sub. (*S*<sub>*A*</sub> − *S*<sub>*B*</sub>) | −0.37 ± 1.20 | +0.79 ± 1.21 | +0.43 ± 1.16 | +1.55 ± 1.45 | +0.09 ± 1.09 | +0.59 ± 0.88 | +1.07 | 0.19 | 7.30 / 7.50 (149.5 s) |
|  |  | Online Grad. Proj. | +0.74 ± 0.41 | +2.81 ± 1.13 | +1.13 ± 0.45 | +2.41 ± 0.72 | +1.36 ± 0.57 | +2.01 ± 0.86 | +2.77 | 0.17 | 7.68 / 7.95 (228.5 s) |
|  |  | **FWL (Ours,** *β* = 0.20**)** | +0.79 ± 0.69 | +**2.80 ± 0.72** | +1.31 ± 0.52 | +**2.74 ± 0.38** | +1.60 ± 0.59 | +**2.04 ± 0.88** | +2.73 | 0.17 | **7.73 / 8.00** (**148.1** s) |
|  | Pooled (*n* = 20) | Single / Sub / Proj / **Ours** | Δ(Δ*z*): +2.97/ + 3.73/ + 4.20/+**4.45** |  | Δ(Δ*z*): +2.06/ + 2.55/ + 2.33/+**2.55** |  | Δ(Δ*z*): +1.31/ + 1.83/ + 1.84/+**2.10** |  | +**2.61** | N/A | **7.71 / 8.08** (**149.5** s, 1.00×) |
| V-BEAR<br>(1 × DATE-60,<br>*σ*<sub>*p*</sub>/*σ*<sub>*a*</sub> = 4.31×) | pSTS ↑<br>(supp. aSTS) | Single-ROI (*S*<sub>*A*</sub>) | −0.20 ± 1.63 | +0.72 ± 1.37 | +0.25 ± 1.46 | +0.96 ± 1.33 | +0.17 ± 1.90 | +0.72 ± 1.82 | −0.55 | 0.32 | 7.57 / 7.90 (72.9 s) |
|  |  | Score Sub. (*S*<sub>*A*</sub> − *S*<sub>*B*</sub>) | +0.64 ± 1.35 | +0.90 ± 1.30 | +1.18 ± 1.31 | +1.15 ± 1.34 | +0.86 ± 1.38 | +0.56 ± 1.00 | +0.54 | 0.40 | 7.90 / 8.10 (74.0 s) |
|  |  | Online Grad. Proj. | +0.37 ± 1.23 | +0.25 ± 0.88 | +0.79 ± 1.17 | +0.53 ± 1.06 | +0.28 ± 1.43 | +0.24 ± 1.05 | +0.59 | 0.72 | 7.03 / 6.65 (106.8 s) |
|  |  | **FWL (Ours,** *β* = 2.92**)** | +**0.66 ± 1.01** | −**0.43 ± 0.83** | +0.70 ± 1.00 | −**0.23 ± 0.75** | +0.33 ± 1.30 | −**0.04 ± 1.45** | +**1.16** | **1.14** | 7.48 / 7.75 (**73.4** s) |
|  | aSTS ↑<br>(supp. pSTS) | Single-ROI (*S*<sub>*A*</sub>) | +0.20 ± 1.52 | +1.17 ± 1.29 | +0.71 ± 1.21 | +1.92 ± 0.93 | +0.37 ± 0.67 | +0.98 ± 0.84 | +1.96 | 0.16 | 7.22 / 7.45 (74.1 s) |
|  |  | Score Sub. (*S*<sub>*A*</sub> − *S*<sub>*B*</sub>) | −0.49 ± 1.29 | +0.60 ± 1.30 | −0.23 ± 1.44 | +0.67 ± 1.47 | +0.15 ± 1.45 | +0.77 ± 1.19 | +1.12 | 0.14 | 6.93 / 7.00 (74.0 s) |
|  |  | Online Grad. Proj. | −0.10 ± 1.51 | +1.32 ± 1.27 | +0.37 ± 1.39 | +1.87 ± 1.13 | −0.02 ± 1.04 | +0.72 ± 0.89 | +2.20 | 0.12 | 6.90 / 7.00 (108.5 s) |
|  |  | **FWL (Ours,** *β* = 0.16**)** | +0.86 ± 0.43 | +**2.19 ± 0.99** | +1.24 ± 0.28 | +**2.49 ± 0.68** | +1.09 ± 1.02 | +**1.37 ± 1.34** | +**2.24** | 0.13 | **7.37 / 7.50** (**74.1** s) |
|  | Pooled (*n* = 20) | Single / Sub / Proj / **Ours** | Δ(Δ*z*): +0.06/ + 0.83/ + 1.54/+**2.42** |  | Δ(Δ*z*): +0.50/ + 0.93/ + 1.76/+**2.17** |  | Δ(Δ*z*): +0.06/ + 0.92/ + 0.78/ + 0.65 |  | +**1.70** | N/A | **7.42 / 7.63** (**73.8** s, 1.00×) |

**Figure S7.**
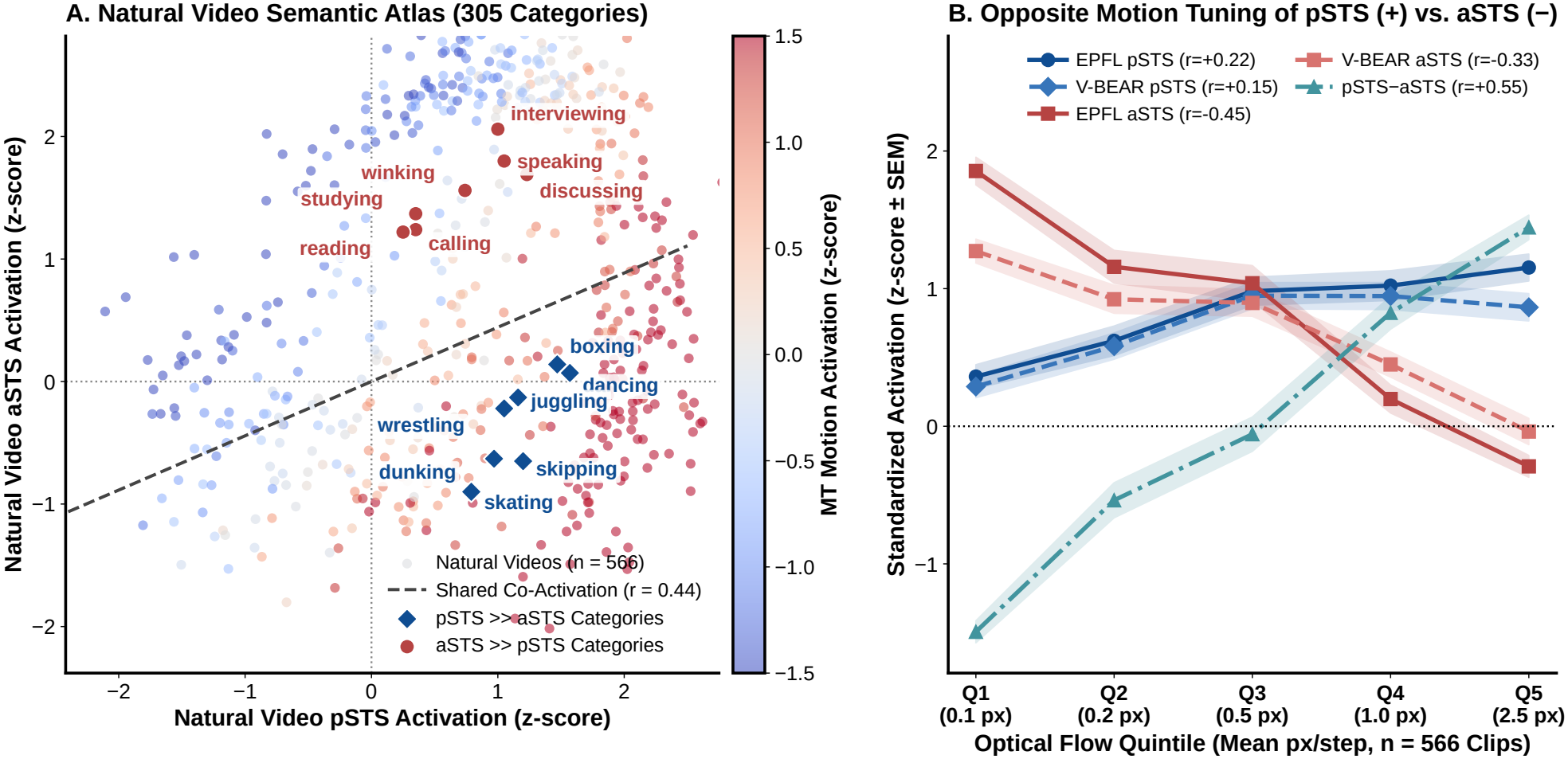
Natural-video action distribution and opposite motion tuning of pSTS and aSTS. **(a)** Distribution of 305 MiT v2 action categories and *n* = 566 human clips in standardized (*z*_pSTS_, *z*_aSTS_) space, colored by MT motion *z*-score. Human presence drives positive co-activation along the diagonal (*r* = 0.44), while action categories split between calm dyadic or reading scenes in the upper left and whole-body athletic or manipulative actions in the lower right. **(b)** Grouping the *n* = 566 human clips into five quintiles of Farnebäck optical flow (from Q1 at 0.07 px/step to Q5 at 2.47 px/step) reveals opposite tuning across both EPFL and V-BEAR: pSTS rises with motion (*r* = +0.22 and +0.15), whereas aSTS drops sharply (*r* = −0.45 and −0.33).

#### G.2. Multi-Encoder Cortical Masks, Dense Optical Flow, and Natural-Video Tuning

##### Aligned STS masks across three cortical surface spaces

Because EPFL, V-BEAR, and BrainLoRA predict brain activity on three different cortical representations, we build geometrically aligned bilateral and single-hemisphere pSTS and aSTS masks from the same NEvo functional parcels [53]:

###### 1. EPFL (fsaverage5, 20,484 vertices)

Binary vertex masks select 334 vertices for pSTS (151 in LH and 183 in RH) and 175 vertices for aSTS (83 in LH and 92 in RH), averaged uniformly across vertices.

###### 2. V-BEAR (fsLR-32k, 59,412 cortical vertices × 10 BMD subjects)

Because BMD localizers do not include pSTS or aSTS, we project the `fsaverage5` labels onto the aligned `fsLR-32k` sphere via nearest-neighbor spherical mapping, exclude medial-wall vertices, and intersect with valid readout vertices (58,971 per subject). Each subject mask contains 1,063 vertices for pSTS (529 LH, 534 RH) and 565 vertices for aSTS (273 LH, 292 RH), averaged within each subject and then across the 10 BMD subjects.

###### 3. BrainLoRA (Schaefer-1000 parcels [50])

To avoid boundary quantization when mapping vertex masks to 1,000 parcels, we weight each parcel *p* in proportion to its vertex overlap on `fsaverage5`:

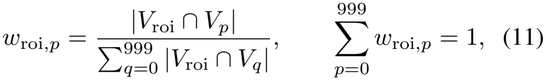

spanning 49 nonzero parcels for pSTS (23 LH, 26 RH) and 25 nonzero parcels for aSTS (10 LH, 15 RH).

##### Dense optical flow and natural-video motion tuning

To measure physical pixel motion independently of any brain model, we sample 36 frames uniformly per clip (~ 12 Hz), resize to 160 × 120 grayscale, and compute multi-scale Farnebäck dense optical flow [11]. From each clip we extract four motion features: spatiotemporal mean displacement (in pixels per frame step, px/step), 90th-percentile peak flow, active-motion area fraction (pixels exceeding 1.5 px/step), and mean frame-to-frame intensity difference. As shown in Fig. S7, across 5,000 MiT v2 clips pSTS and aSTS co-activate positively (*r* = 0.44 on EPFL and 0.68 on V-BEAR), yet across the *n* = 566 human clips they show opposite trends from the slowest flow quintile (Q1) to the fastest (Q5): pSTS rises from +0.36*z* to +1.15*z* on EPFL and from +0.29*z* to +0.86*z* on V-BEAR, whereas aSTS drops from +1.85*z* to −0.29*z* on EPFL (*r* = −0.45, *p* = 1.6 × 10^−29^) and from +1.27*z* to −0.04*z* on V-BEAR (*r* = −0.33, *p* = 3.1 × 10^−16^).

#### G.3. Unconditioned and Shared-First-Frame Bilateral STS Synthesis

##### Multi-substep conditioning schedule

In our general Stage 1 schedule *K* × DATE-*η*_sub_, we hold the current noisy latent and noise level (*z*_*i*_, *σ*_*i*_) fixed at step *i*, initialize 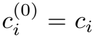, and perform *K* sequential inner conditioning updates with *ℓ*_2_ radius *η*_sub_ = *R/K*:

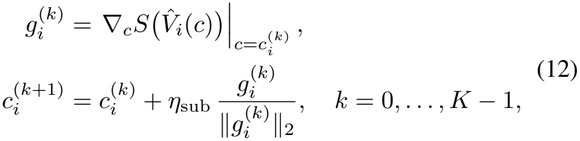

recomputing the one-step video preview 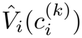 and its neural gradient at each inner update before setting 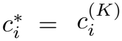 and advancing *z*_*i*_ → *z*_*i*+1_ via Eq. (3). Because separating pSTS and aSTS targets finer residual differences than broad category ROIs, unconditioned EPFL STS runs divide the *R* = 60 budget into three smaller steps (3 × DATE-20) to follow local curvature of 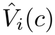 more smoothly. For V-BEAR and for shared-first-frame continuations where frame 0 already anchors the scene, we apply the same *R* = 60 budget in one update (1 × DATE-60).

##### Unconditioned bilateral synthesis

Figure S8, Fig. S9, and Tab. S8 report unconditioned bilateral results across *n* = 20 EPFL seeds and *n* = 10 V-BEAR seeds. Under EPFL guidance, pSTS ⊥ aSTS exceeds aSTS ⊥ pSTS on the selectivity score Δ*z* = *z*_pSTS_ − *z*_aSTS_ in 20*/*20 seeds across all three evaluators (*p* ≤ 4.1 × 10^−12^). Under V-BEAR guidance, it wins 10*/*10 seeds on both V-BEAR (*p* = 9.3 × 10^−6^) and held-out EPFL (*p* = 2.0 × 10^−4^). Visually, pSTS ⊥ aSTS raises VLM whole-body motion scores (8.80 vs. 1.00 on EPFL and 5.20 vs. 2.00 on V-BEAR) and hand/arm gesturing (7.20 vs. 2.80 on V-BEAR, *p* = 8.4 × 10^−4^), whereas aSTS ⊥ pSTS generates calm seated speaking or reading (Fig. S9).

##### Shared-first-frame continuations

To verify that pSTS and aSTS separation reflects how actions unfold over time rather than differences in initial scene layout, we lock frame 0 to the exact same anchor image across all guidance conditions by clamping the first video latent frame (strength 1.0, STG = 1.0). We test three human anchor scenes with five seeds each (*N* = 15 paired continuations per encoder): a seated solo woman, a seated two-person stage interview, and a full-body dance studio (Tab. S8 and Figs. S10 to S12). Even in the dance studio scene, where aSTS ⊥ pSTS occasionally pans the camera toward foreground listeners before settling into calm conversation, pSTS ⊥ aSTS beats aSTS ⊥ pSTS on Δ*z* in 15*/*15 pairs on EPFL and V-BEAR (*p* ≤ 2.0 × 10^−6^) and transfers zero-shot in 14*/*15 pairs on held-out BrainLoRA (*p* ≤ 5.0 × 10^−3^).

**Figure S8.**
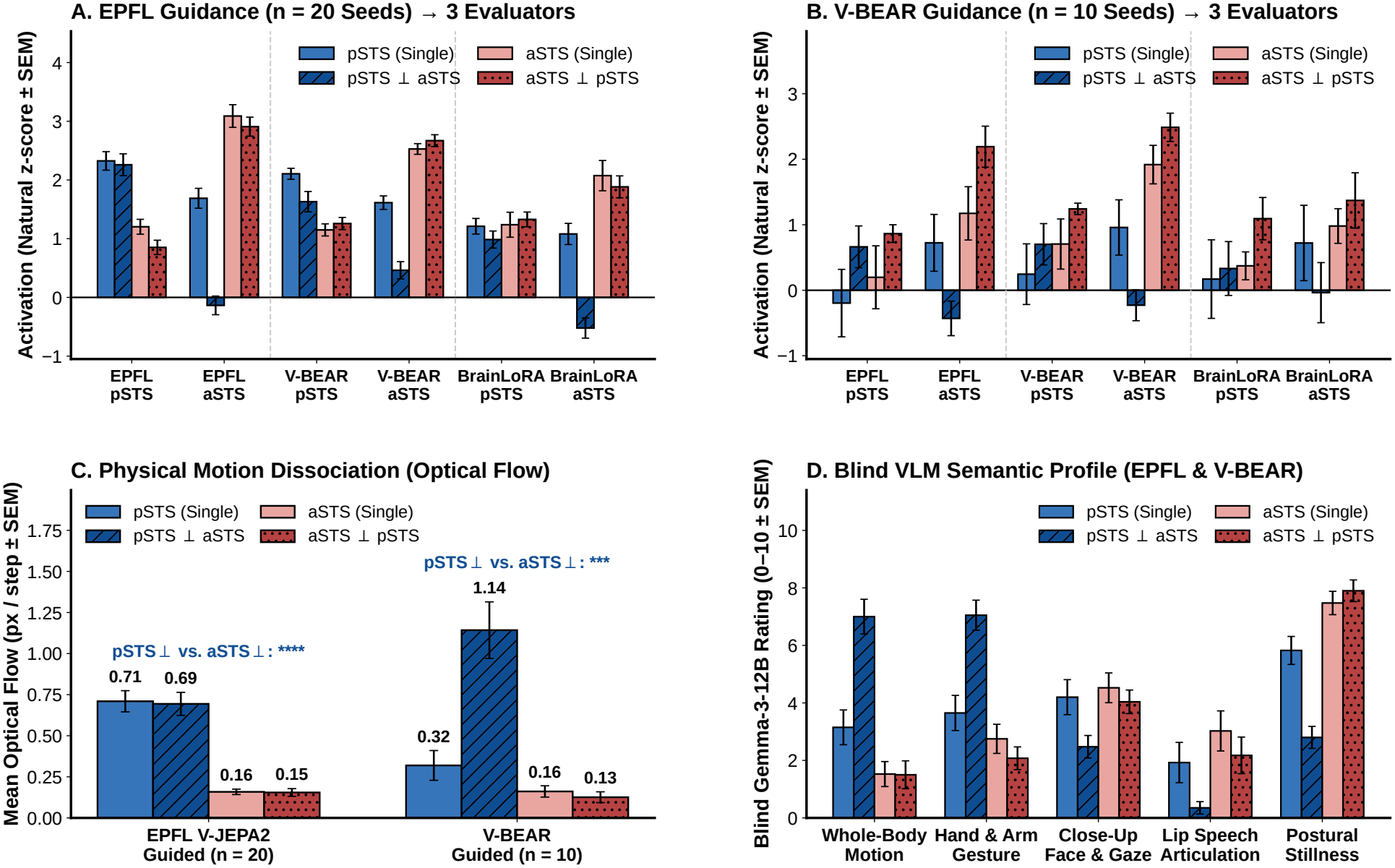
Cross-encoder double dissociation in unconditioned bilateral STS synthesis. **(a)** EPFL-guided runs (*n* = 20 paired seeds × 4 conditions) and **(b)** V-BEAR-guided runs (*n* = 10 paired seeds × 4 conditions) evaluated across EPFL, V-BEAR, and BrainLoRA in natural-video *z*-units (mean ± standard error of the mean, SEM). Orthogonalizing pSTS against aSTS (pSTS ⊥ aSTS) removes aSTS co-activation leakage while preserving strong pSTS activation. **(c)** Farnebäck dense optical flow (mean ± SEM), showing 4.6× higher motion for pSTS ⊥ aSTS than aSTS ⊥ pSTS under EPFL guidance and 8.8× higher motion under V-BEAR guidance. **(d)** Frame-only Gemma 3 12B concept ratings (0–10, mean ± SEM), confirming higher whole-body motion and hand gesture under pSTS ⊥ aSTS versus stillness and close-up speech or gaze under aSTS ⊥ pSTS.

**Figure S9.**
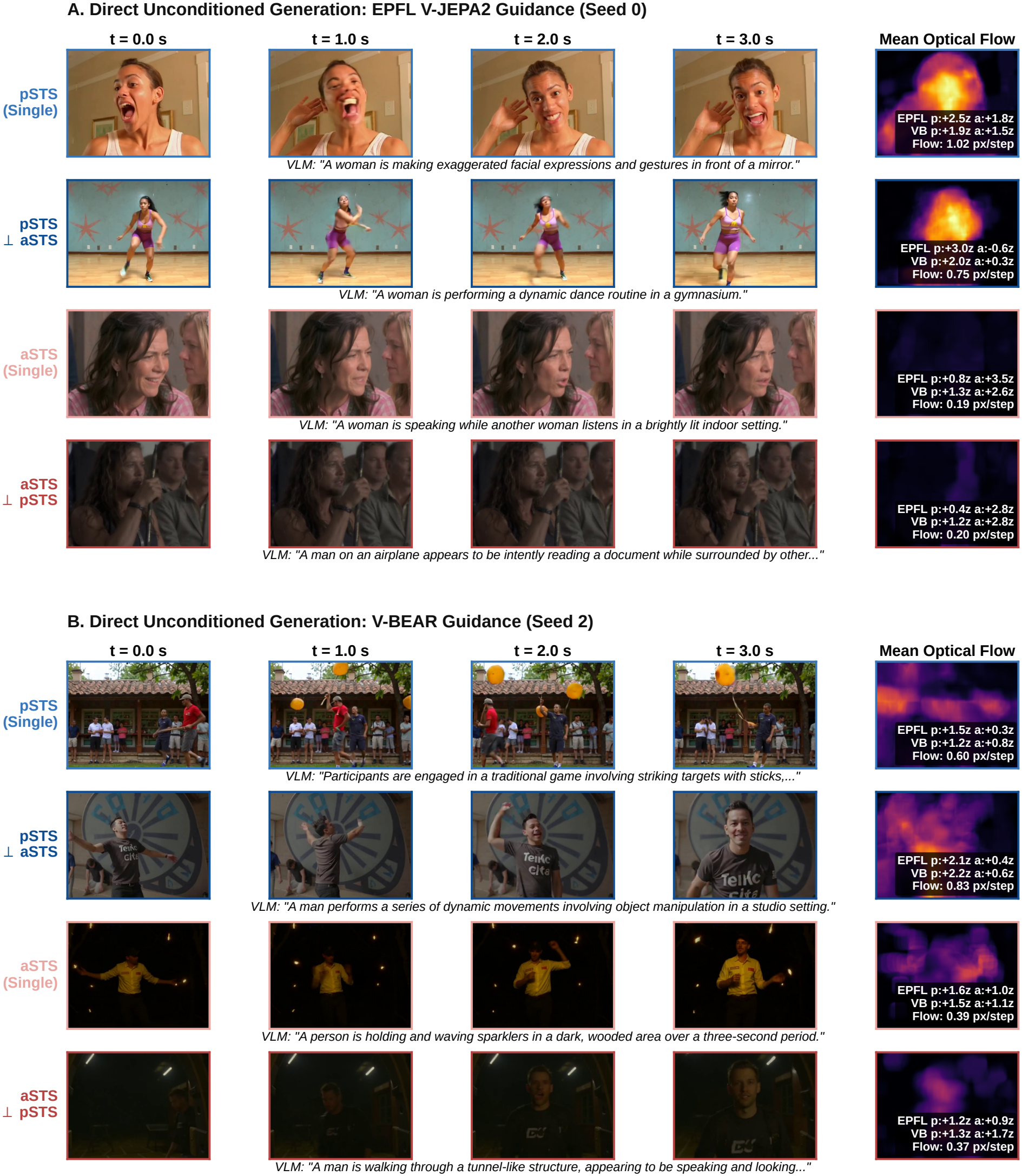
Unconditioned bilateral STS filmstrips and optical-flow heatmaps. Four guidance conditions run from identical initial noise under **(a)** EPFL guidance (Seed 0) and **(b)** V-BEAR guidance (Seed 2), showing frames at 0, 1, 2, 3 s, frame-only Gemma 3 12B captions, and time-averaged Farnebäck optical-flow heatmaps with EPFL and V-BEAR *z*-scores. On EPFL Seed 0, single-ROI pSTS mixes facial grimacing with hand motion (aSTS = +1.8*z*), whereas pSTS ⊥ aSTS (aSTS = −0.6*z*) isolates full-body gym dancing and aSTS ⊥ pSTS (aSTS = +2.8*z*) produces calm seated reading.

**Table S8.**
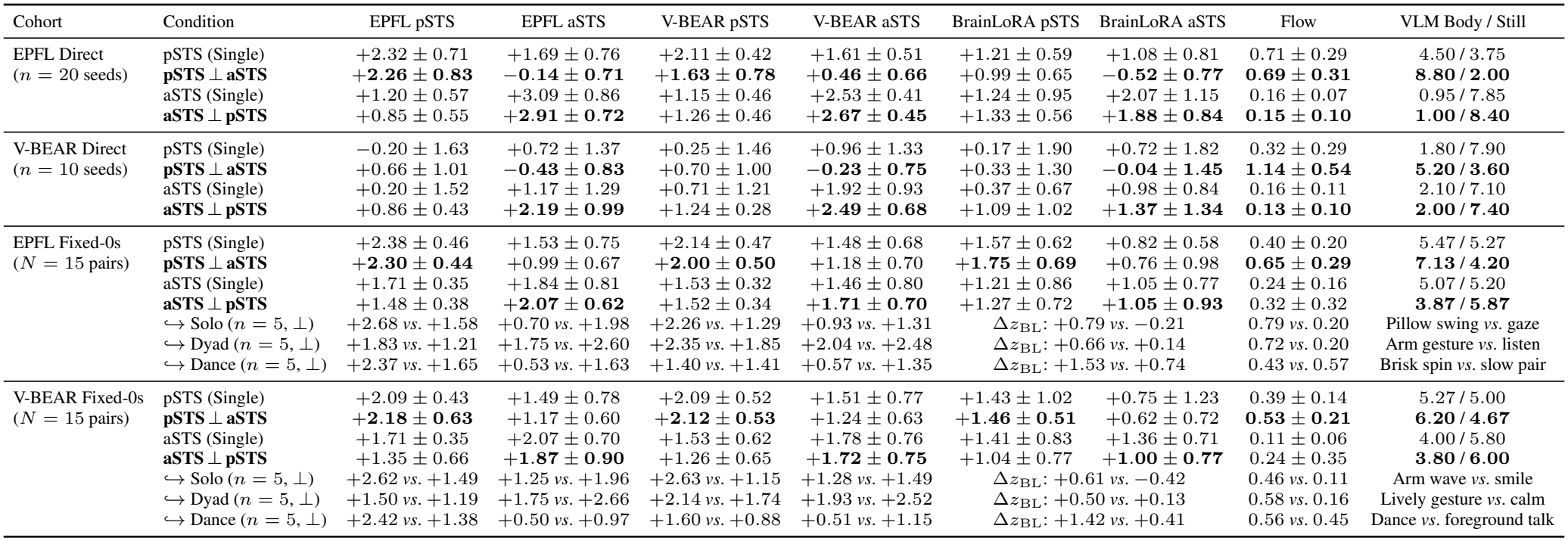
Bilateral pSTS vs. aSTS synthesis benchmark under EPFL and V-BEAR guidance, including unconditioned and shared-first-frame runs. Entries report mean ± SD (or per-scenario means pSTS ⊥ aSTS vs. aSTS ⊥ pSTS) in natural-video *z*-units. Here BrainLoRA columns report held-out evaluations only, with Δ*z*_BL_ = *z*_pSTS_ − *z*_aSTS_; Flow is Farnebäck optical flow (px/step), and VLM Body / Still are frame-only Gemma 3 12B ratings (0–10) of whole-body motion and postural stillness.

| Cohort | Condition | EPFL pSTS | EPFL aSTS | V-BEAR pSTS | V-BEAR aSTS | BrainLoRA pSTS | BrainLoRA aSTS | Flow | VLM Body / Still |
|---|---|---|---|---|---|---|---|---|---|
| EPFL Direct | pSTS (Single) | +2.32 ± 0.71 | +1.69 ± 0.76 | +2.11 ± 0.42 | +1.61 ± 0.51 | +1.21 ± 0.59 | +1.08 ± 0.81 | 0.71 ± 0.29 | 4.50 / 3.75 |
| (*n* = 20 seeds) | **pSTS ⊥ aSTS** | **+2.26 ± 0.83** | **−0.14 ± 0.71** | **+1.63 ± 0.78** | **+0.46 ± 0.66** | +0.99 ± 0.65 | **−0.52 ± 0.77** | **0.69 ± 0.31** | **8.80 / 2.00** |
|  | aSTS (Single) | +1.20 ± 0.57 | +3.09 ± 0.86 | +1.15 ± 0.46 | +2.53 ± 0.41 | +1.24 ± 0.95 | +2.07 ± 1.15 | 0.16 ± 0.07 | 0.95 / 7.85 |
|  | **aSTS ⊥ pSTS** | +0.85 ± 0.55 | **+2.91 ± 0.72** | +1.26 ± 0.46 | **+2.67 ± 0.45** | +1.33 ± 0.56 | **+1.88 ± 0.84** | **0.15 ± 0.10** | **1.00 / 8.40** |
| V-BEAR Direct | pSTS (Single) | −0.20 ± 1.63 | +0.72 ± 1.37 | +0.25 ± 1.46 | +0.96 ± 1.33 | +0.17 ± 1.90 | +0.72 ± 1.82 | 0.32 ± 0.29 | 1.80 / 7.90 |
| (*n* = 10 seeds) | **pSTS ⊥ aSTS** | +0.66 ± 1.01 | **−0.43 ± 0.83** | +0.70 ± 1.00 | **−0.23 ± 0.75** | +0.33 ± 1.30 | **−0.04 ± 1.45** | **1.14 ± 0.54** | **5.20 / 3.60** |
|  | aSTS (Single) | +0.20 ± 1.52 | +1.17 ± 1.29 | +0.71 ± 1.21 | +1.92 ± 0.93 | +0.37 ± 0.67 | +0.98 ± 0.84 | 0.16 ± 0.11 | 2.10 / 7.10 |
|  | **aSTS ⊥ pSTS** | +0.86 ± 0.43 | **+2.19 ± 0.99** | +1.24 ± 0.28 | **+2.49 ± 0.68** | +1.09 ± 1.02 | **+1.37 ± 1.34** | **0.13 ± 0.10** | **2.00 / 7.40** |
| EPFL Fixed-0s | pSTS (Single) | +2.38 ± 0.46 | +1.53 ± 0.75 | +2.14 ± 0.47 | +1.48 ± 0.68 | +1.57 ± 0.62 | +0.82 ± 0.58 | 0.40 ± 0.20 | 5.47 / 5.27 |
| (*N* = 15 pairs) | **pSTS ⊥ aSTS** | **+2.30 ± 0.44** | +0.99 ± 0.67 | **+2.00 ± 0.50** | +1.18 ± 0.70 | **+1.75 ± 0.69** | +0.76 ± 0.98 | **0.65 ± 0.29** | **7.13 / 4.20** |
|  | aSTS (Single) | +1.71 ± 0.35 | +1.84 ± 0.81 | +1.53 ± 0.32 | +1.46 ± 0.80 | +1.21 ± 0.86 | +1.05 ± 0.77 | 0.24 ± 0.16 | 5.07 / 5.20 |
|  | **aSTS ⊥ pSTS** | +1.48 ± 0.38 | **+2.07 ± 0.62** | +1.52 ± 0.34 | **+1.71 ± 0.70** | +1.27 ± 0.72 | **+1.05 ± 0.93** | 0.32 ± 0.32 | **3.87 / 5.87** |
|  | ↪ Solo (*n* = 5, ⊥) | +2.68 *vs.* +1.58 | +0.70 *vs.* +1.98 | +2.26 *vs.* +1.29 | +0.93 *vs.* +1.31 | Δ*z*<sub>BL</sub>: +0.79 vs. −0.21 |  | 0.79 *vs.* 0.20 | Pillow swing *vs.* gaze |
|  | ↪ Dyad (*n* = 5, ⊥) | +1.83 *vs.* +1.21 | +1.75 *vs.* +2.60 | +2.35 *vs.* +1.85 | +2.04 *vs.* +2.48 | Δ*z*<sub>BL</sub>: +0.66 vs. +0.14 |  | 0.72 *vs.* 0.20 | Arm gesture *vs.* listen |
|  | ↪ Dance (*n* = 5, ⊥) | +2.37 *vs.* +1.65 | +0.53 *vs.* +1.63 | +1.40 *vs.* +1.41 | +0.57 *vs.* +1.35 | Δ*z*<sub>BL</sub>: +1.53 vs. +0.74 |  | 0.43 *vs.* 0.57 | Brisk spin *vs.* slow pair |
| V-BEAR Fixed-0s | pSTS (Single) | +2.09 ± 0.43 | +1.49 ± 0.78 | +2.09 ± 0.52 | +1.51 ± 0.77 | +1.43 ± 1.02 | +0.75 ± 1.23 | 0.39 ± 0.14 | 5.27 / 5.00 |
| (*N* = 15 pairs) | **pSTS ⊥ aSTS** | **+2.18 ± 0.63** | +1.17 ± 0.60 | **+2.12 ± 0.53** | +1.24 ± 0.63 | **+1.46 ± 0.51** | +0.62 ± 0.72 | **0.53 ± 0.21** | **6.20 / 4.67** |
|  | aSTS (Single) | +1.71 ± 0.35 | +2.07 ± 0.70 | +1.53 ± 0.62 | +1.78 ± 0.76 | +1.41 ± 0.83 | +1.36 ± 0.71 | 0.11 ± 0.06 | 4.00 / 5.80 |
|  | **aSTS ⊥ pSTS** | +1.35 ± 0.66 | **+1.87 ± 0.90** | +1.26 ± 0.65 | **+1.72 ± 0.75** | +1.04 ± 0.77 | **+1.00 ± 0.77** | 0.24 ± 0.35 | **3.80 / 6.00** |
|  | ↪ Solo (*n* = 5, ⊥) | +2.62 *vs.* +1.49 | +1.25 *vs.* +1.96 | +2.63 *vs.* +1.15 | +1.28 *vs.* +1.49 | Δ*z*<sub>BL</sub>: +0.61 vs. −0.42 |  | 0.46 *vs.* 0.11 | Arm wave *vs.* smile |
|  | ↪ Dyad (*n* = 5, ⊥) | +1.50 *vs.* +1.19 | +1.75 *vs.* +2.66 | +2.14 *vs.* +1.74 | +1.93 *vs.* +2.52 | Δ*z*<sub>BL</sub>: +0.50 vs. +0.13 |  | 0.58 *vs.* 0.16 | Lively gesture *vs.* calm |
|  | ↪ Dance (*n* = 5, ⊥) | +2.42 *vs.* +1.38 | +0.50 *vs.* +0.97 | +1.60 *vs.* +0.88 | +0.51 *vs.* +1.15 | Δ*z*<sub>BL</sub>: +1.42 vs. +0.41 |  | 0.56 *vs.* 0.45 | Dance *vs.* foreground talk |

**Figure S10.**
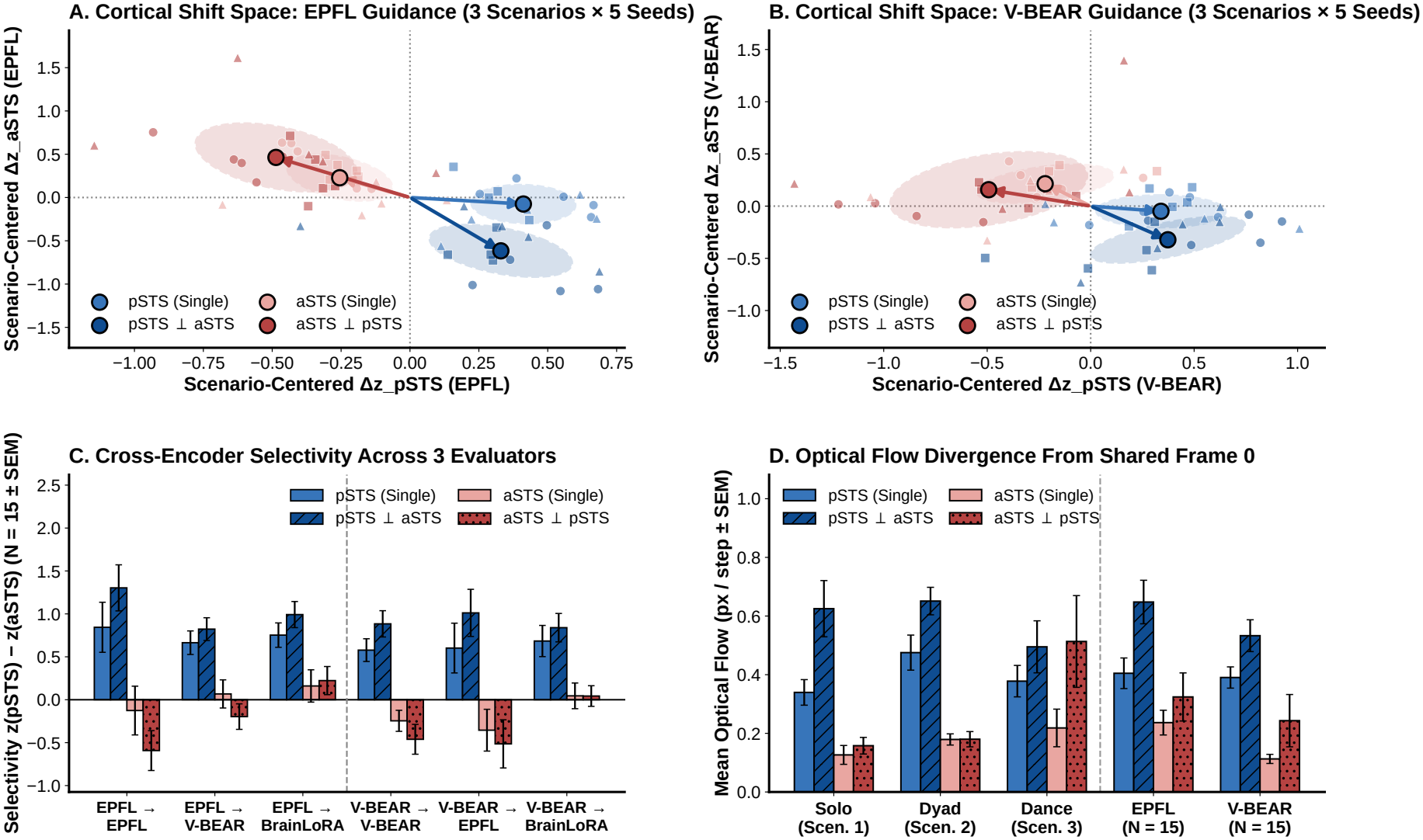
Scenario-centered cortical shift spaces and quantitative benchmarks for shared-first-frame continuations (*N* = 15 pairs per encoder). Subtracting each anchor scenario’s mean response centers all three starting scenes at (0, 0), showing opposing shift vectors and non-overlapping 1*σ* ellipses under **(a)** EPFL guidance and **(b)** V-BEAR guidance: pSTS ⊥ aSTS shifts clips toward higher pSTS and lower aSTS (lower right), whereas aSTS ⊥ pSTS shifts them toward higher aSTS and lower pSTS (upper left). **(c)** Selectivity Δ*z* = *z*_pSTS_ − *z*_aSTS_ across all six guidance-to-evaluator pairs. **(d)** Optical-flow divergence from identical starting frames.

**Figure S11.**
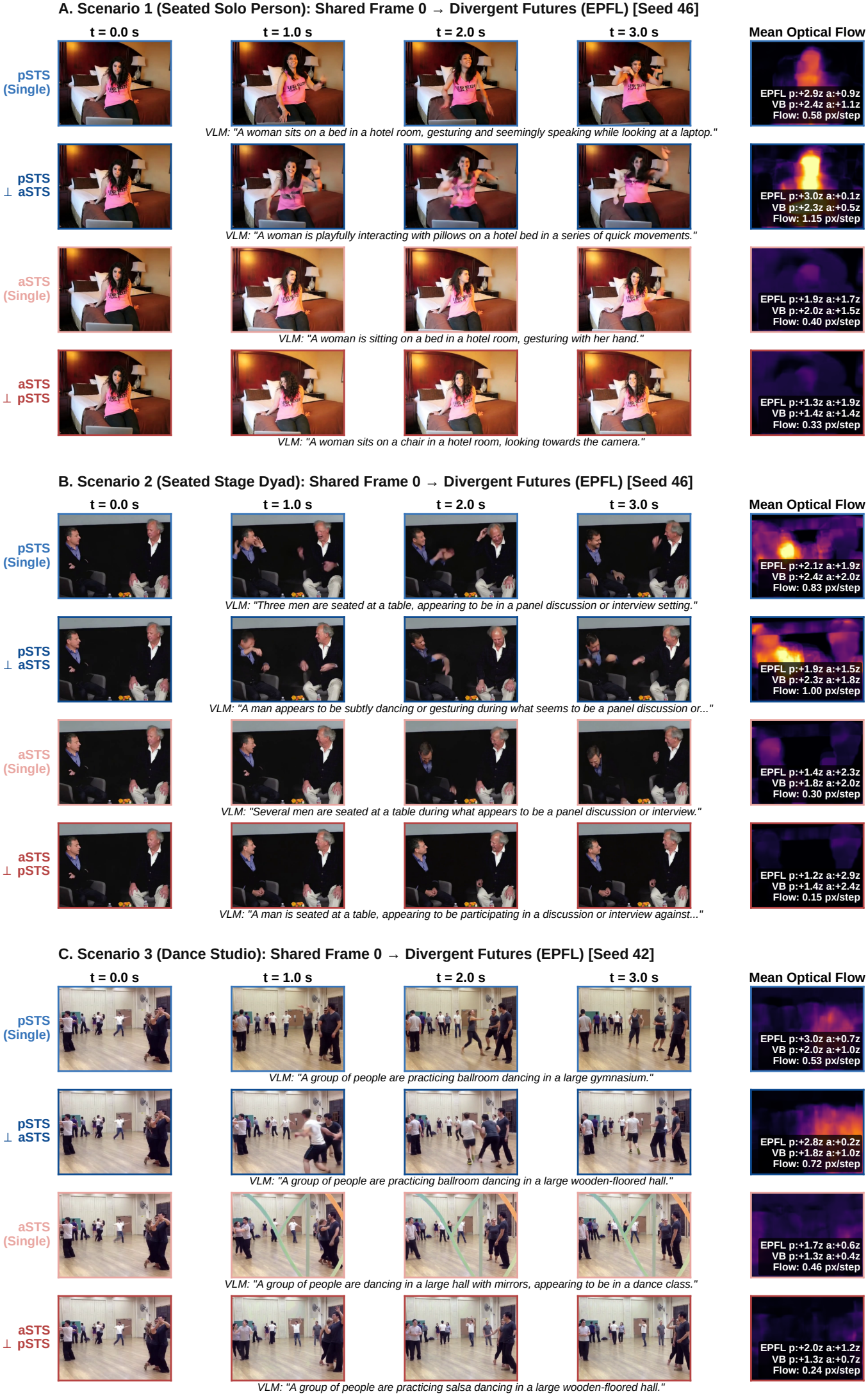
Shared-first-frame video continuations under EPFL guidance across three human scenarios. Within each scenario, all four guidance conditions start from the exact same pixel frame at 0 s and diverge over the next 3 s through Stage 1 text-conditioning updates alone: **(a)** *Seated Solo Person* (Seed 46), splitting into playful pillow-swinging (1.15 px/step) vs. calm seated gaze (0.33 px/step); **(b)** *Seated Stage Dyad* (Seed 46), splitting into animated arm gesturing (1.00 px/step) vs. attentive listening (0.15 px/step); and **(c)** *Full-Body Dance Studio* (Seed 42), contrasting brisk group dancing (0.72 px/step) against slower partnered movement (0.24 px/step).

**Figure S12.**
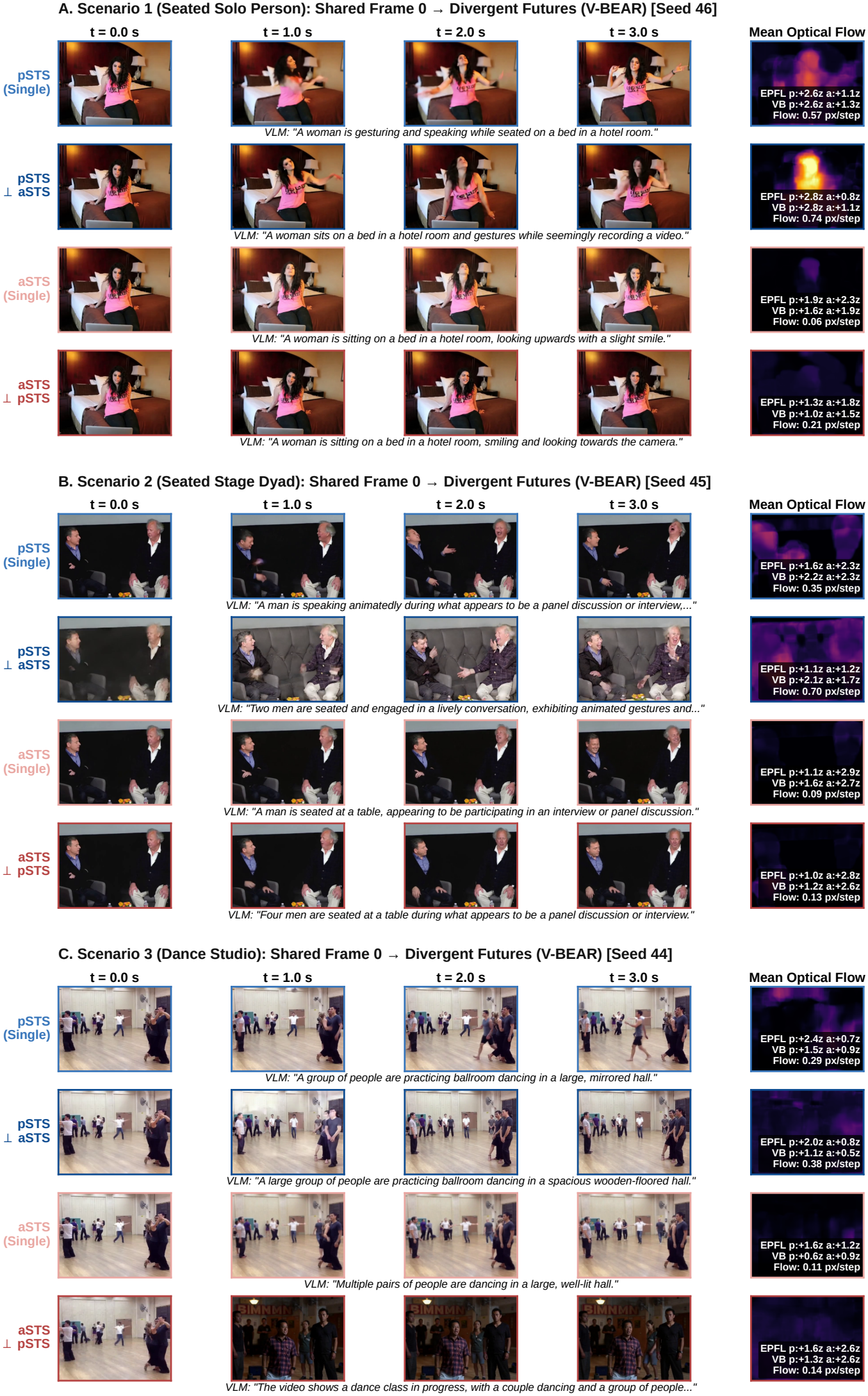
Shared-first-frame video continuations under V-BEAR guidance across three human scenarios. Starting from the same three anchor frames as Fig. S11, V-BEAR disentangled guidance (*β*_pSTS|aSTS_ = 2.9176, *β*_aSTS|pSTS_ = 0.1574) independently reproduces the behavioral split: **(a)** *Seated Solo Person* (Seed 46) splits into expressive arm waving (0.74 px/step) vs. a calm camera smile (0.21 px/step); **(b)** *Seated Stage Dyad* (Seed 45) splits into lively two-person gesturing (0.70 px/step) vs. calm seated conversation (0.13 px/step); and **(c)** *Full-Body Dance Studio* (Seed 44) contrasts active ballroom rotation (0.38 px/step) against participants standing calmly to listen (0.14 px/step).

**Figure S13.**
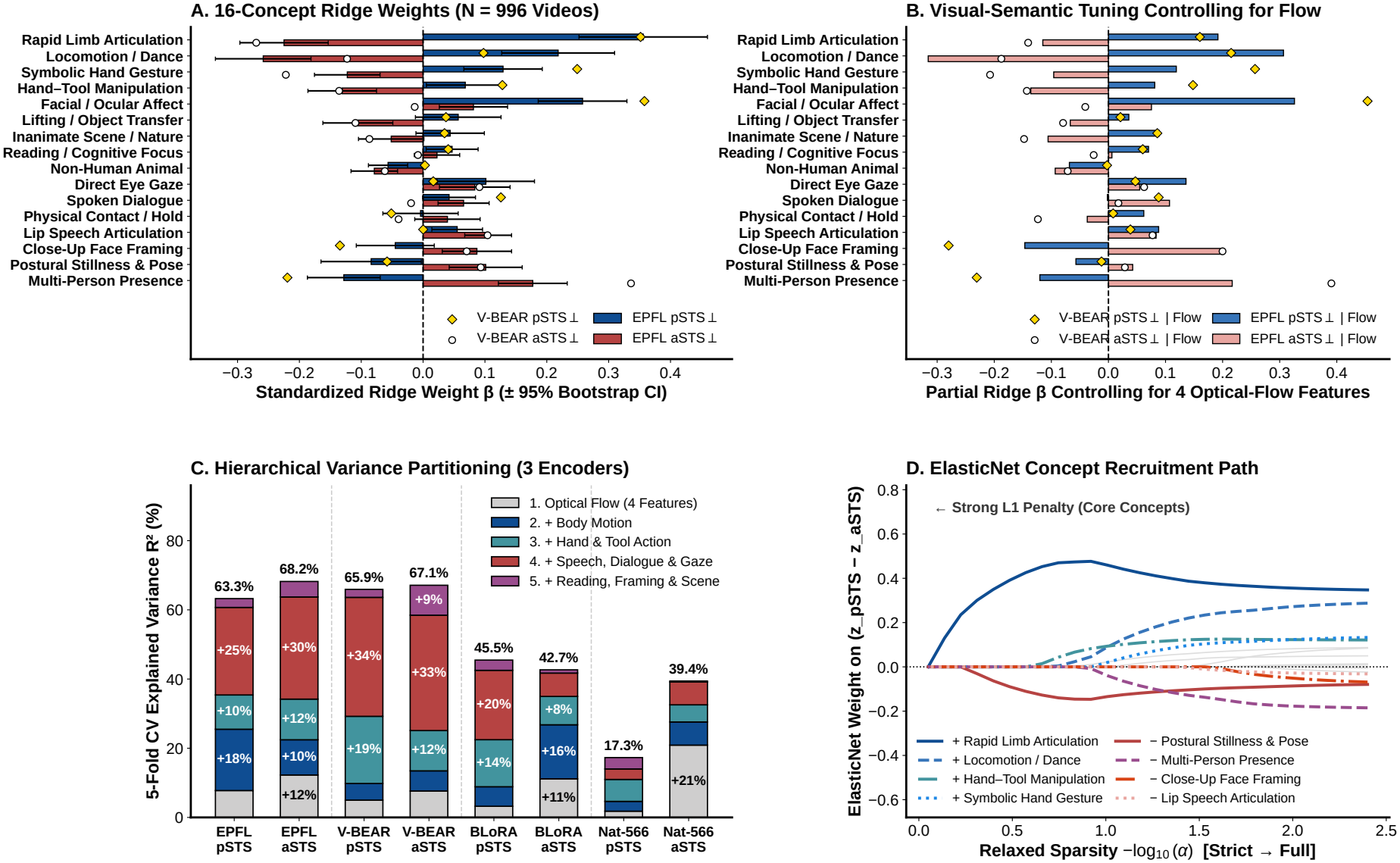
Visual 16-concept bottleneck regression, hierarchical variance partitioning, and sparse concept recruitment (*N* = 996 videos). **(a)** Standardized ridge regression weights *β* (±95% bootstrap confidence intervals, CI) under seed-grouped 5-fold cross-validation for EPFL and V-BEAR. **(b)** Partial ridge weights after regressing out all four optical-flow features, showing that high-level concept selectivity remains intact when pixel motion is held fixed. **(c)** Five-layer out-of-sample variance partitioning 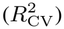 across EPFL, V-BEAR, BrainLoRA, and *n* = 566 natural human clips, entering optical flow first (gray) before adding four semantic concept groups. **(d)** ElasticNet sparsity path (*ℓ*_1_ ratio 0.85) predicting Δ*z* = *z*_pSTS_ − *z*_aSTS_.

#### G.4. Pure-Visual 16-Concept Bottleneck, Variance Partitioning, and Sparse Recruitment

To test whether the split between pSTS and aSTS reflects high-level social and action concepts rather than pixel motion energy alone, we convert all *N* = 996 unique synthesized videos into unlabeled four-frame strips (0, 1, 2, 3 s) and score each strip with Gemma 3 12B [20] at temperature 0.0 across 16 visual concepts (0–10 scale; Tab. S9). The VLM sees only video frames and has no access to ROI targets, guidance methods, or brain scores. Because none of our three cortical encoders receive audio inputs during guidance or evaluation, we control strictly for the four visual optical-flow features from Sec. G.2.

Under seed-grouped 5-fold cross-validation (selecting the ridge penalty *α* within training folds, with 95% seed-cluster bootstrap CIs and two-sided 1,000-permutation seed-cluster *p*-values), the 16 visual concepts achieve out-of-sample explained variance 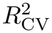 of 62.1% and 65.9% on EPFL pSTS ⊥ aSTS and aSTS ⊥ pSTS, 62.3% and 63.8% on V-BEAR pSTS and aSTS, and 54.6% on Brain-LoRA Δ*z* (Fig. S13a). Regressing out all four optical-flow features first leaves this semantic profile intact (Fig. S13b and Tab. S9): pSTS ⊥ aSTS maintains strong positive partial weights on dance and locomotion (+0.215 to +0.307), rapid limb movement (+0.160 to +0.192), hand gesture and tool use (+0.257 and +0.148 on V-BEAR), and facial expression (+0.326 to +0.454), whereas aSTS ⊥ pSTS weights multi-person scenes (+0.217 to +0.391), close-up face framing (+0.200), and visible lip speech (+0.077 to +0.083).

Hierarchical variance partitioning enters all four optical-flow features in Layer 1 so pixel motion claims all variance it can explain before four semantic concept groups are added sequentially (Fig. S13c and Tab. S10). Across all three encoders, optical flow alone accounts for only 3.2% to 12.3% of variance, whereas adding visual concepts explains an extra +31.5% to +60.9% (2.8× to 13.1× the flow share). The same pattern holds on *n* = 566 natural human videos, where visual concepts add +15.5% beyond flow on EPFL pSTS and +17.0% on V-BEAR pSTS. Along an ElasticNet regularization path (*ℓ*_1_ ratio 0.85; Fig. S13d), rapid limb movement and negative postural stillness enter first, followed by tool manipulation, dance, and lifting on the pSTS side and multi-person presence, lip speech, and close-up framing on the aSTS side.

**Table S9.** Standardized ridge weights *β* and flow-controlled partial weights (in parentheses) for the 16 visual concepts (*N* = 996 videos, seed-grouped 5-fold cross-validation). Significance of *β* from a two-sided 1,000-permutation seed-cluster test: \**p <* 0.05, ^*\*\**^*p <* 0.01, ^*\*\*\**^*p <* 0.001. Partial weights regress out mean optical flow, 90th-percentile flow, active-motion pixel fraction, and mean frame difference.

| Visual concept (0–10 frame-only VLM) | Concept group | EPFL pSTS ⊥ *β* (Part.) | EPFL aSTS ⊥ *β* (Part.) | V-BEAR pSTS ⊥ *β* (Part.) | V-BEAR aSTS ⊥ *β* (Part.) | BrainLoRA pSTS ⊥ / aSTS ⊥ |
|---|---|---|---|---|---|---|
| 1. Rapid Limb Articulation | Embodied (pSTS) | **+0.356**<sup>\*\*\*</sup> (**+0.192**) | **−0.225**<sup>\*\*\*</sup> (−0.115) | **+0.352**<sup>\*\*\*</sup> (**+0.160**) | **−0.270**<sup>\*\*\*</sup> (−0.141) | **+0.306**<sup>\*\*\*</sup> / **−0.216**<sup>\*\*\*</sup> |
| 2. Locomotion / Dance / Sports | Embodied (pSTS) | **+0.218**<sup>\*\*</sup> (**+0.307**) | **−0.258**<sup>\*\*\*</sup> (**−0.316**) | +0.098 (**+0.215**) | −0.123 (−0.188) | **+0.133**<sup>\*</sup> / **−0.189**<sup>\*\*\*</sup> |
| 3. Symbolic Hand Gesture | Manual (pSTS) | **+0.129**<sup>\*\*</sup> (+0.119) | **−0.123**<sup>\*\*</sup> (−0.096) | **+0.249**<sup>\*\*\*</sup> (**+0.257**) | **−0.222**<sup>\*\*\*</sup> (**−0.207**) | **+0.126**<sup>\*\*</sup> / +0.009 |
| 4. Hand–Tool Manipulation | Manual (pSTS) | +0.068 (+0.081) | **−0.131**<sup>\*\*</sup> (−0.136) | **+0.128**<sup>\*</sup> (+0.148) | **−0.136**<sup>\*\*</sup> (−0.143) | **+0.180**<sup>\*\*\*</sup> / **−0.178**<sup>\*\*\*</sup> |
| 5. Lifting / Object Transfer | Manual (pSTS) | +0.057 (+0.036) | −0.105<sup>*</sup> (−0.067) | +0.037 (+0.021) | −0.109<sup>*</sup> (−0.079) | +0.042 / −0.062 |
| 6. Facial / Ocular Affect | Social (Shared/Post.) | **+0.258**<sup>\*\*\*</sup> (**+0.326**) | +0.081 (+0.075) | **+0.358**<sup>\*\*\*</sup> (**+0.454**) | −0.014 (−0.041) | **+0.185**<sup>\*\*</sup> / +0.082 |
| 7. Direct Eye Gaze | Social (Shared) | +0.102 (+0.136) | +0.084 (+0.055) | +0.016 (+0.047) | +0.091 (+0.063) | +0.082 / +0.010 |
| 8. Spoken Dialogue / Interview | Social (Shared) | +0.042 (−0.002) | +0.065 (+0.107) | **+0.126**<sup>\*\*</sup> (+0.088) | −0.019 (+0.017) | **+0.180**<sup>\*\*\*</sup> / +0.029 |
| 9. Lip Speech Articulation | Social (aSTS/Shared) | +0.055 (+0.088) | +0.105<sup>**</sup> (+0.083) | +0.000 (+0.039) | +0.104<sup>**</sup> (+0.077) | +0.012 / +0.010 |
| 10. Reading / Cognitive Focus | Cognitive | +0.047 (+0.070) | +0.022 (+0.006) | +0.041 (+0.060) | −0.008 (−0.026) | −0.046 / +0.005 |
| 11. Physical Contact / Hold | Embodied | −0.004 (+0.062) | +0.039 (−0.037) | −0.051 (+0.008) | −0.040 (−0.124) | +0.000 / −0.017 |
| 12. Inanimate Scene / Nature | Scene (−aSTS) | +0.044 (+0.089) | −0.052 (−0.106) | +0.035 (+0.086) | −0.087<sup>*</sup> (−0.148) | −0.001 / −0.029 |
| 13. Non-Human Animal | Agent (−STS) | −0.057 (−0.068) | −0.079<sup>*</sup> (−0.093) | +0.003 (−0.002) | −0.062 (−0.071) | −0.038 / +0.055 |
| 14. Postural Stillness & Pose | Embodied (aSTS) | −0.084 (−0.057) | +0.101 (+0.043) | −0.058 (−0.012) | +0.093 (+0.029) | −0.011 / **+0.165**<sup>\*\*</sup> |
| 15. Close-Up Face Framing | Framing (aSTS) | −0.045 (−0.146) | +0.087 (**+0.200**) | **−0.134**<sup>\*</sup> (**−0.280**) | +0.070 (**+0.200**) | −0.079 / +0.071 |
| 16. Multi-Person Presence | Framing (aSTS) | **−0.128**<sup>\*\*</sup> (−0.120) | **+0.177**<sup>\*\*\*</sup> (**+0.217**) | **−0.219**<sup>\*\*\*</sup> (**−0.231**) | **+0.336**<sup>\*\*\*</sup> (**+0.391**) | **+0.145**<sup>\*\*</sup> / +0.002 |

**Table S10.**
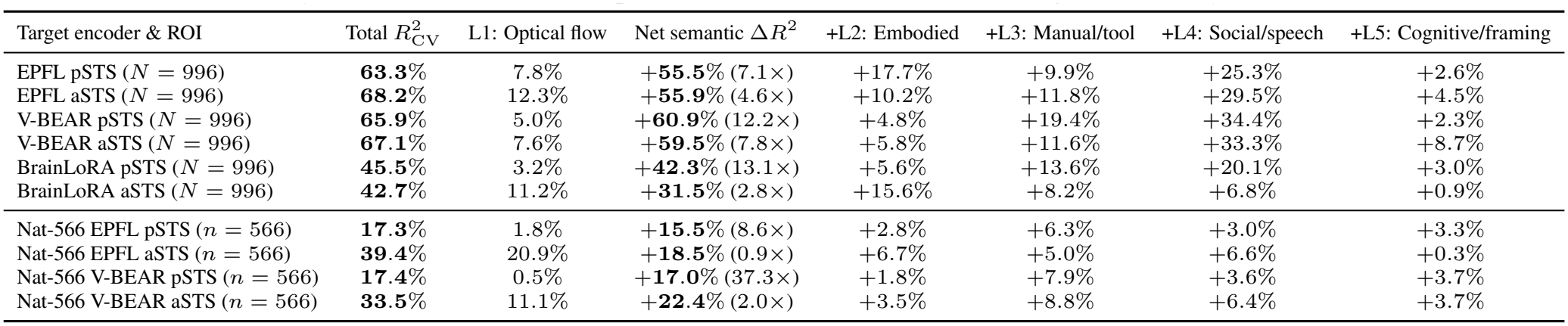
Five-layer hierarchical variance partitioning 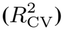 across all three encoders (*N* = 996 synthesized clips and *n* = 566 natural human clips). Layer 1 enters all four dense optical-flow features first before stacking semantic Layers 2–5.

#### G.5. Continuous Posterior-to-Anterior Cortical Gradient Across 71 STS Parcels

To test whether pSTS and aSTS behave as isolated modules or lie along a smooth anatomical gradient, we examine all 71 Schaefer-1000 cortical parcels overlapping the STS (49 overlapping pSTS and 25 overlapping aSTS, with 3 shared boundary parcels). We order parcels by their centroid coordinate *y*_RAS_ along the standard right-anterior-superior anatomical axis, spanning 75 mm from posterior temporoparietal cortex (*y*_RAS_ = −60.6 mm) to anterior temporal cortex (*y*_RAS_ = +14.2 mm). For every parcel, we fit a four-domain semantic regression across the 5,000 MiT v2 natural videos (Fig. S14 and Tab. S12b) as well as across the *N* = 996 synthesized videos, reporting both linear Pearson correlation *r* and rank Spearman correlation *ρ* with *y*_RAS_ (two-sided tests across parcels).

All three encoders show the same three spatial trends along the sulcus. First, sensitivity to visible speech, dialogue, and eye gaze remains positive across the entire posterior-to-anterior extent. Second, body-motion tuning declines smoothly from positive weights in posterior STS to negative suppression in anterior STS, with *r* = −0.49 (*ρ* = −0.62, *p* = 1.7 × 10^−5^) on EPFL, *r* = −0.38 (*ρ* = −0.50, *p* = 0.0012) on V-BEAR, and *r* = −0.68 (*ρ* = −0.74, *p* = 1.1 × 10^−10^) on BrainLoRA. The *N* = 996 synthesized corpus replicates this negative slope (*r* = −0.62, −0.40, and −0.69). Third, tuning to reading and quiet cognitive focus rises progressively toward anterior STS, reaching *r* = +0.44 (*ρ* = +0.57, *p* = 1.0 × 10^−4^) on EPFL, *ρ* = +0.24 (*p* = 0.043) on V-BEAR, and *r* = +0.32 (*ρ* = +0.39, *p* = 0.0064) on BrainLoRA.

#### G.6. Hemispheric Lateralization: Anatomical Priors, Cross-Hemisphere Synthesis, and Dual Gradients

##### Anatomical network asymmetry and reversal of right-hemisphere dominance

Before analyzing generated videos, we examine how left and right STS masks overlap with the Schaefer-1000 seven-network parcellation [50] and with multimodal fMRI readouts from 27 human subjects across four datasets (761,418 TRs; Fig. S15). Anatomically, LH pSTS overlaps posterior dorsal attention cortex involved in hand and tool actions (11.9% vs. 0.5% in RH pSTS), whereas RH pSTS overlaps the right temporoparietal junction (rTPJ) in the ventral attention network (31.7%). Anteriorly, LH aSTS lies entirely within the temporal default mode network (100%), where speech and lexical features account for 80.3% of multimodal readout energy, whereas RH aSTS also includes somatomotor (6.5%) and temporopolar limbic (2.2%) parcels. Within-subject readout norms across the 27 participants show consistent anterior-left dominance (24*/*27 to 26*/*27 subjects, *p* ≤ 0.0051) paired with posterior-right dominance (24*/*27 to 26*/*27 subjects, *p* ≤ 0.0044). For silent videos, the model’s readout scales are asymmetric, with natural cross-hemisphere slopes *β*_RH|LH_ up to 5× larger than *β*_LH|RH_ (Fig. S15d and Tab. S6).

##### Behavioral specialization and dual hemispheric gradients

Cross-hemisphere disentanglement separates distinct visual behaviors between the two hemispheres (Tabs. S11 and S12 and Figs. S16 to S18). Guiding LH pSTS ⊥ RH synthesizes close-up hand and tool actions such as chopping vegetables or stirring ingredients, raising frame-only VLM tool-use ratings to 6.06 vs. 0.62 on EPFL (13*/*16 wins, *p* = 9.4 × 10^−6^) and 5.50 vs. 1.38 on V-BEAR (7*/*8 wins, *p* = 0.0050, with 1.21 vs. 0.12 px/step optical flow). Guiding LH aSTS ⊥ RH produces still, focused speakers or observers (0.11 to 0.16 px/step). Conversely, RH pSTS ⊥ LH and RH aSTS ⊥ LH highlight smiling faces and direct eye contact, raising VLM facial-affect ratings to 6.00 vs. 2.62 in unconditioned V-BEAR aSTS runs and 6.93 vs. 4.80 in shared-first-frame continuations (14*/*15 seeds, *p* = 2.9 × 10^−4^). Fitting separate parcel gradients across the 37 LH and 34 RH STS parcels (Fig. S18d and Tab. S12b) confirms that hand and tool selectivity starts high in posterior LH STS and decays anteriorly (*r* = −0.46 on EPFL, −0.44 on V-BEAR, and −0.71 on BrainLoRA), lip-speech tuning rises anteriorly in both hemispheres (*r* = +0.45 LH and +0.42 RH), and facial-affect weights stay higher along the entire RH STS (mean *β* = +0.43 vs. +0.20 in LH).

**Figure S14.**
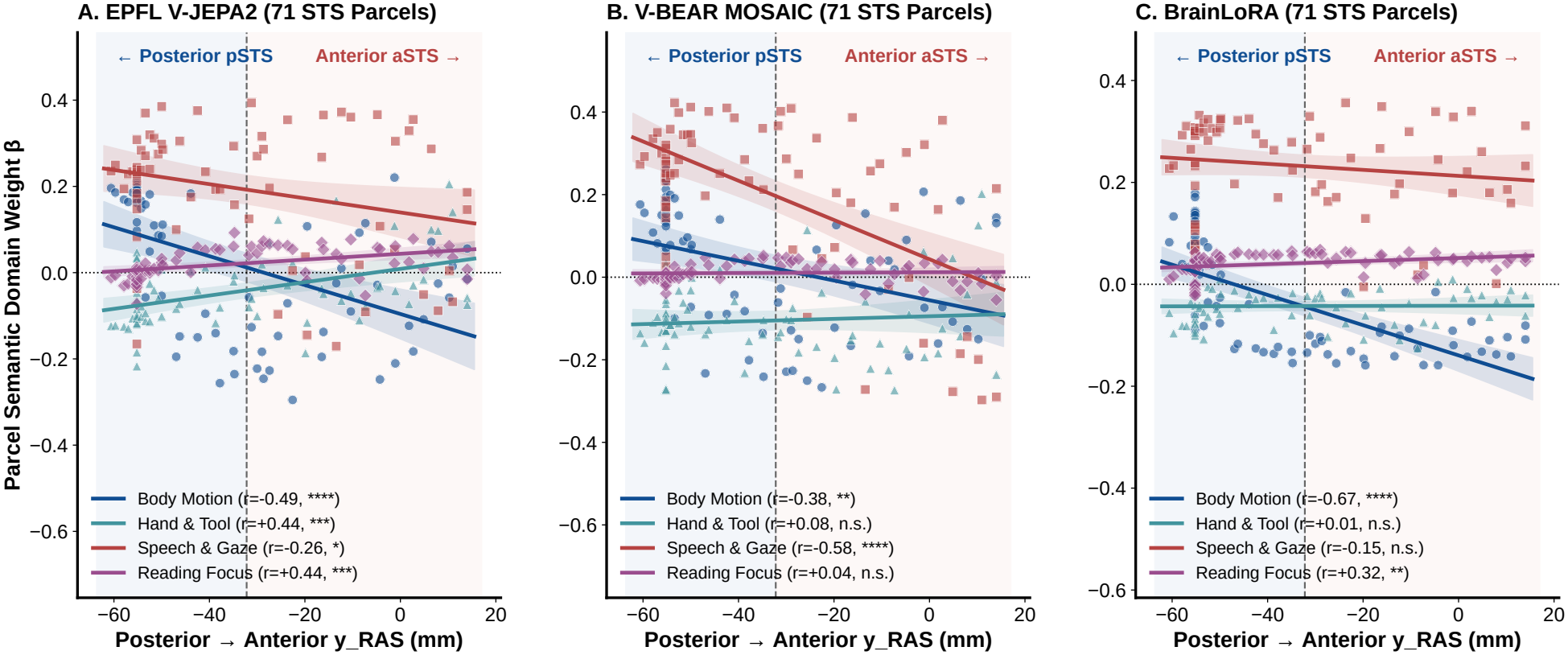
Continuous posterior-to-anterior semantic gradient across all 71 Schaefer-1000 STS parcels on 5,000 natural videos. Parcel-level semantic regression weights *β* are plotted against the posterior-to-anterior anatomical coordinate *y*_RAS_ (in millimeters; blue marks posterior STS with *y*_RAS_ *<* −32 mm and pink marks anterior STS with *y*_RAS_ *>* −32 mm) for **(a)** EPFL, **(b)** V-BEAR, and **(c)** BrainLoRA. Speech and gaze weights stay positive along the entire sulcus, body-motion tuning drops steadily from posterior to anterior STS, and reading focus rises toward the anterior temporal pole.

Under single-ROI LH pSTS guidance, predicted RH pSTS responses remain stronger, yielding negative laterality LI_*z*_ = *z*_LH_ − *z*_RH_ of −0.42*z* on EPFL and −0.22*z* on V-BEAR (Tab. S11 and Fig. S16a,b). Applying cross-hemisphere FWL orthogonalization (LH ⊥ RH vs. RH ⊥ LH) flips this laterality in the intended direction across evaluators. For EPFL-guided pSTS, LH ⊥ RH exceeds RH ⊥ LH in 16*/*16 seeds on EPFL, 15*/*16 on V-BEAR, and 15*/*16 on BrainLoRA (*p* ≤ 2.4 × 10^−5^). For V-BEAR-guided pSTS, it wins 8*/*8 seeds on both V-BEAR and held-out EPFL (*p* ≤ 0.0033), and for V-BEAR-guided aSTS it wins 7*/*8 seeds on V-BEAR and EPFL and 6*/*8 on Brain-LoRA (*p* ≤ 0.038).

**Figure S15.**
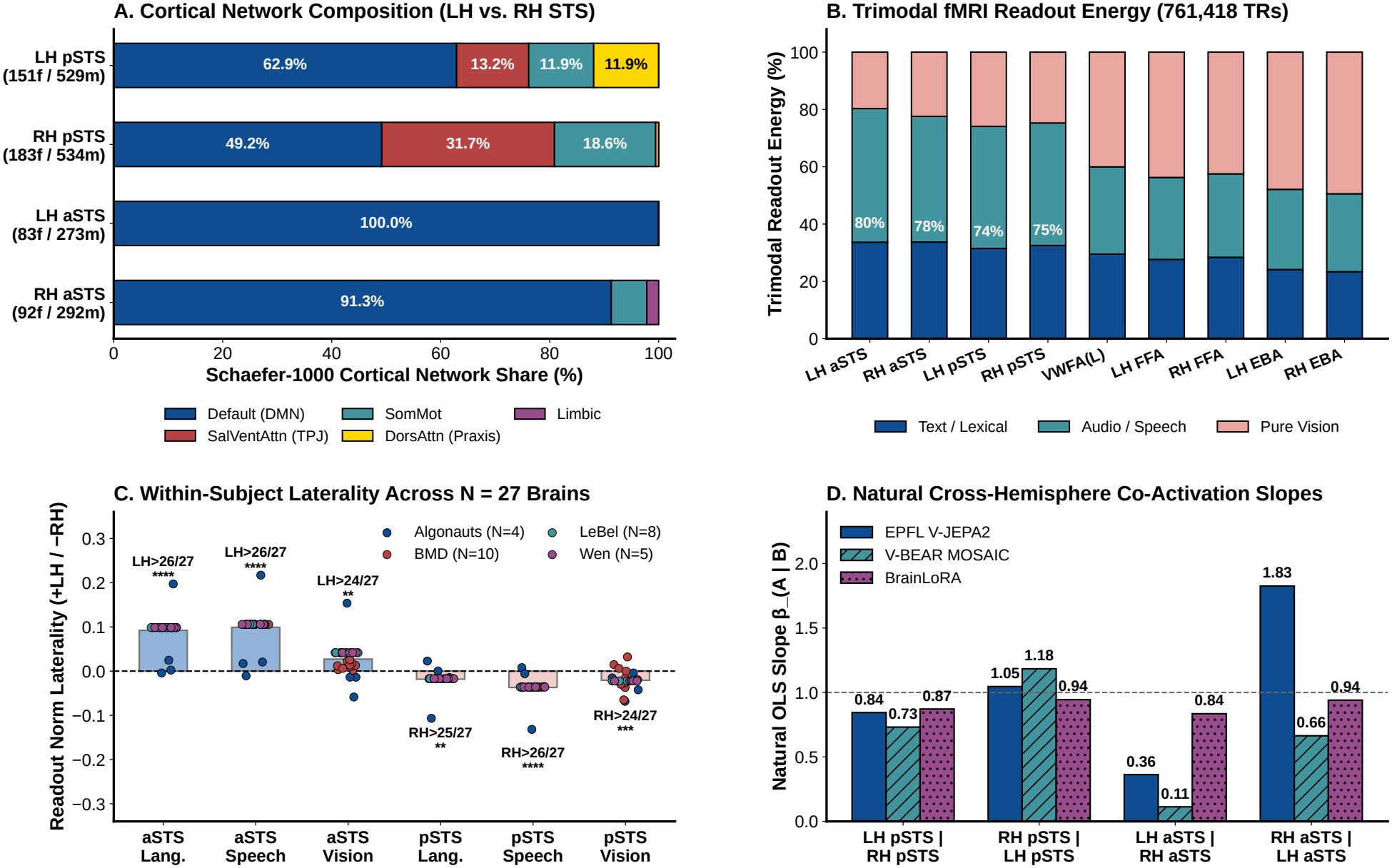
Cortical network asymmetry, 27-subject multimodal fMRI laterality, and cross-hemisphere natural-video slopes. **(a)** Overlap of left and right STS subdivisions with the Schaefer-1000 7-Network atlas: LH pSTS uniquely overlaps posterior dorsal attention cortex (11.9% vs. 0.5% in RH pSTS), whereas RH pSTS overlaps temporoparietal ventral attention cortex (31.7%). **(b)** Share of multimodal fMRI readout weight norm across visual, speech, and lexical features (761,418 TRs), reaching 80.3% speech-plus-lexical share in LH aSTS. **(c)** Within-subject readout norm laterality (∥*W*_LH_∥−∥*W*_RH_∥)*/*(∥*W*_LH_∥+∥*W*_RH_∥) across 27 subjects, showing left dominance in aSTS and right dominance in pSTS. **(d)** Asymmetric cross-hemisphere OLS slopes *β* over 5,000 MiT v2 silent videos.

**Table S11.** Unconditioned 8-condition hemispheric STS synthesis benchmark under EPFL and V-BEAR guidance, with held-out BrainLoRA evaluation. Here LI_*z*_ = *z*_LH_ −*z*_RH_ (*>* 0 indicates LH dominance and *<* 0 indicates RH dominance), BL denotes BrainLoRA, Flow is Farnebäck optical flow (px/step), and VLM Tool / Affect are frame-only Gemma 3 12B ratings (0–10) of hand-tool use and facial expression.

| Guidance cohort | Condition | EPFL pSTS LI<sub>*z*</sub> | V-BEAR pSTS LI<sub>*z*</sub> | BL pSTS LI<sub>*z*</sub> | EPFL aSTS LI<sub>*z*</sub> | V-BEAR aSTS LI<sub>*z*</sub> | BL aSTS LI<sub>*z*</sub> | Flow | VLM Tool / Affect |
|---|---|---|---|---|---|---|---|---|---|
| EPFL Direct | LH pSTS (Single) (*n* = 8) | −0.42 | −0.20 | −0.67 | −1.15 | −1.58 | −0.35 | 0.61 | 0.75 / 7.62 |
|  | RH pSTS (Single) (*n* = 8) | −0.56 | −0.24 | −0.96 | −1.28 | −1.72 | −0.57 | 0.73 | 1.38 / 8.00 |
|  | **LH pSTS ⊥ RH** (*n* = 16) | **+0.58** | **+0.42** | **+0.47** | −0.38 | −1.09 | −0.43 | 0.60 | 6.06 / 3.94 |
|  | **RH pSTS ⊥ LH** (*n* = 16) | **−0.68** | **−0.51** | **−0.47** | +0.18 | −0.30 | −0.24 | 0.29 | 0.62 / 4.62 |
|  | LH aSTS (Single) (*n* = 8) | −0.86 | −0.65 | −0.73 | +0.70 | +0.33 | −0.14 | 0.15 | 0.25 / 6.50 |
|  | RH aSTS (Single) (*n* = 8) | −0.69 | −0.61 | −0.54 | −0.49 | −1.07 | −0.44 | 0.23 | 0.88 / 7.38 |
|  | **LH aSTS ⊥ RH** (*n* = 16) | −0.64 | −0.56 | −0.14 | **+1.56** | **+0.87** | **+0.15** | 0.16 | 2.62 / 3.50 |
|  | **RH aSTS ⊥ LH** (*n* = 16) | +0.10 | +0.16 | −0.22 | **−1.27** | **−0.91** | **−0.25** | 0.46 | 2.69 / 3.69 |
| V-BEAR Direct | LH pSTS (Single) (*n* = 8) | −0.38 | −0.22 | −0.24 | +0.12 | −0.09 | +0.09 | 0.38 | 1.12 / 2.62 |
|  | RH pSTS (Single) (*n* = 8) | −0.17 | −0.31 | −0.06 | +0.60 | +0.22 | −0.17 | 0.23 | 1.00 / 4.12 |
|  | **LH pSTS ⊥ RH** (*n* = 8) | **+0.18** | **+0.14** | **−0.18** | −0.84 | −2.09 | −0.62 | 1.21 | 5.50 / 4.88 |
|  | **RH pSTS ⊥ LH** (*n* = 8) | **−0.30** | **−0.46** | **−0.21** | +0.80 | +0.73 | −0.07 | 0.12 | 1.38 / 3.12 |
|  | LH aSTS (Single) (*n* = 8) | −0.70 | −0.63 | −0.55 | +0.97 | +1.16 | +0.00 | 0.05 | 0.75 / 5.12 |
|  | RH aSTS (Single) (*n* = 8) | −0.51 | −0.49 | −0.37 | +0.50 | +0.25 | +0.06 | 0.20 | 0.88 / 5.25 |
|  | **LH aSTS ⊥ RH** (*n* = 8) | −0.52 | −0.45 | −0.35 | **+0.97** | **+1.36** | **+0.24** | 0.11 | 1.38 / 2.62 |
|  | **RH aSTS ⊥ LH** (*n* = 8) | −0.42 | −0.44 | −0.29 | **+0.04** | **−0.44** | **−0.41** | 0.14 | 2.75 / 6.00 |

**Figure S16.**
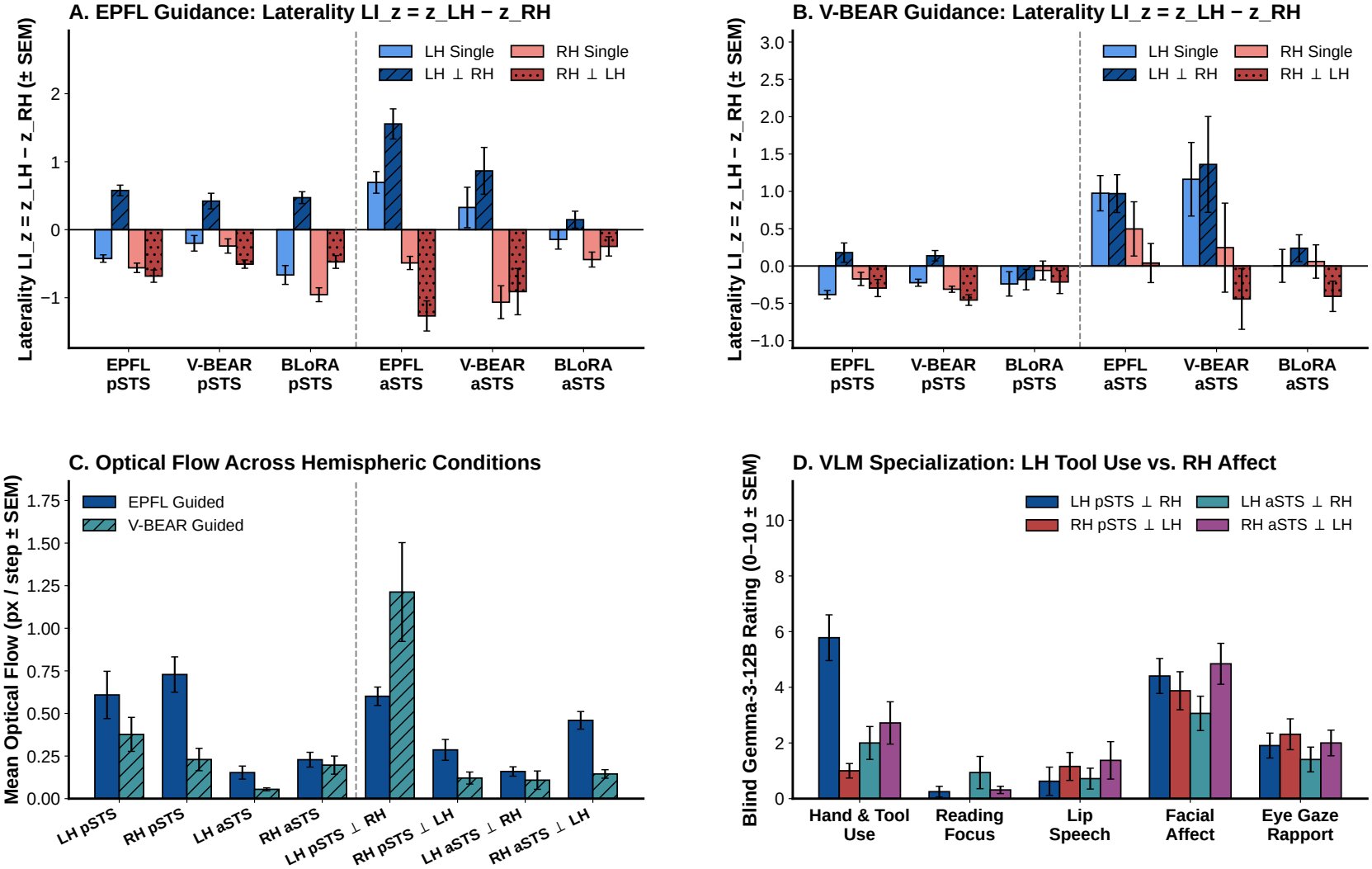
Unconditioned hemispheric STS synthesis: flipping right-hemisphere dominance and separating left tool actions from right facial affect. Standardized laterality LI_*z*_ = *z*_LH_ − *z*_RH_ (mean ± SEM) across EPFL, V-BEAR, and BrainLoRA under **(a)** EPFL guidance and **(b)** V-BEAR guidance. Single-hemisphere LH pSTS guidance (open blue bars) remains RH-dominant (LI_*z*_ *<* 0), whereas cross-hemisphere orthogonalization (LH ⊥ RH vs. RH ⊥ LH) cleanly flips laterality. **(c)** Farnebäck optical flow across all eight conditions. **(d)** Frame-only Gemma 3 12B ratings (0–10, mean ± SEM) showing elevated hand-tool actions under LH pSTS ⊥ RH and elevated facial affect under RH-orthogonalized targets.

**Figure S17.**
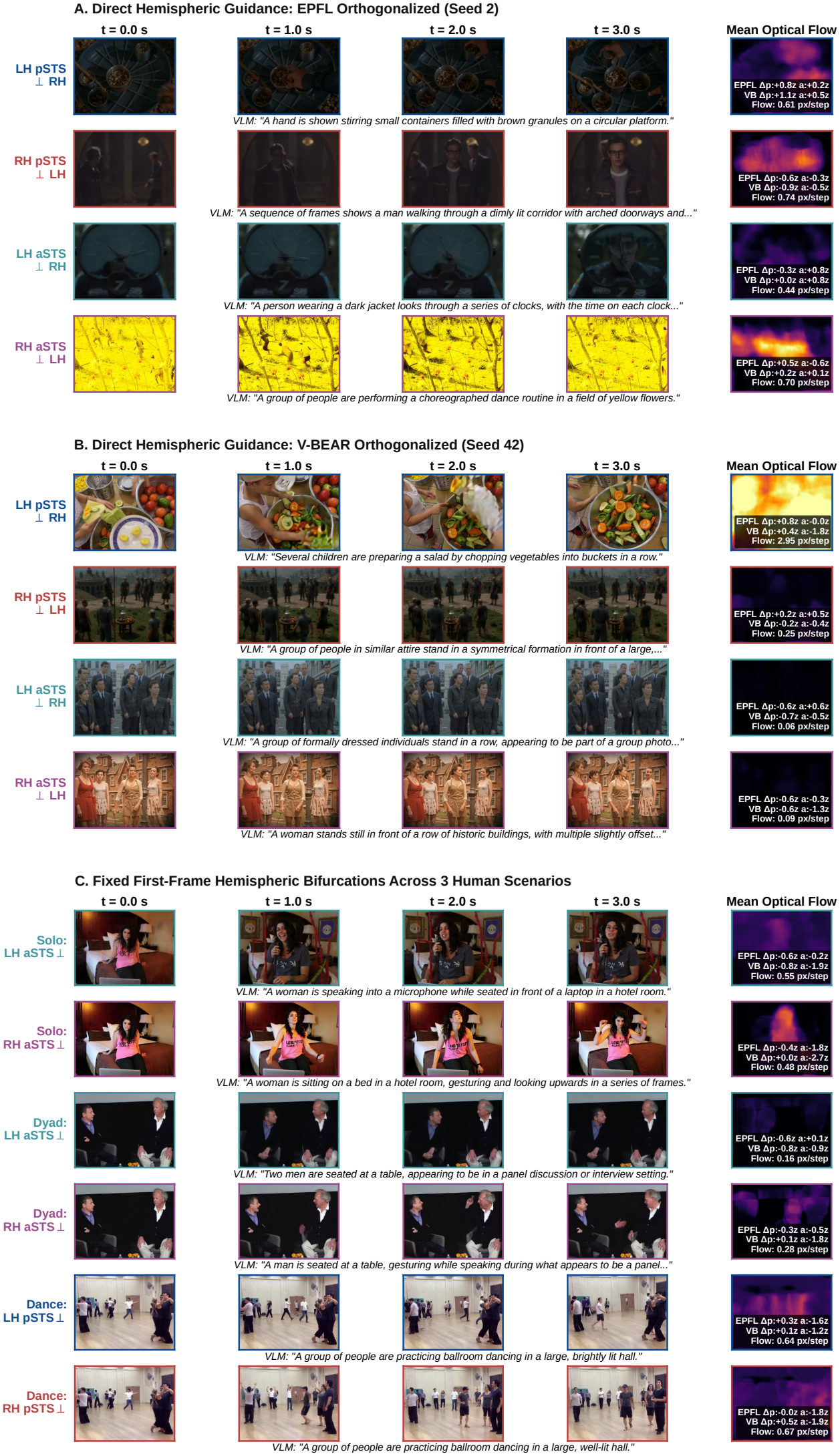
Representative filmstrips and optical-flow heatmaps for cross-hemisphere orthogonalized synthesis. **(a)** Unconditioned EPFL synthesis (Seed 2): LH pSTS ⊥ RH generates close-up hands stirring granules with a utensil (0.61 px/step), RH pSTS ⊥ LH generates corridor walking with direct gaze, LH aSTS ⊥ RH generates still focus on clock dials, and RH aSTS ⊥ LH generates expressive group dance. **(b)** Unconditioned V-BEAR synthesis (Seed 42): LH pSTS ⊥ RH generates overhead hands chopping vegetables (2.95 px/step), LH aSTS ⊥ RH yields a nearly motionless formal line (0.06 px/step), and RH aSTS ⊥ LH yields four women smiling and making eye contact (0.09 px/step). **(c)** Shared-first-frame hemispheric continuations across the three human scenarios.

**Figure S18.**
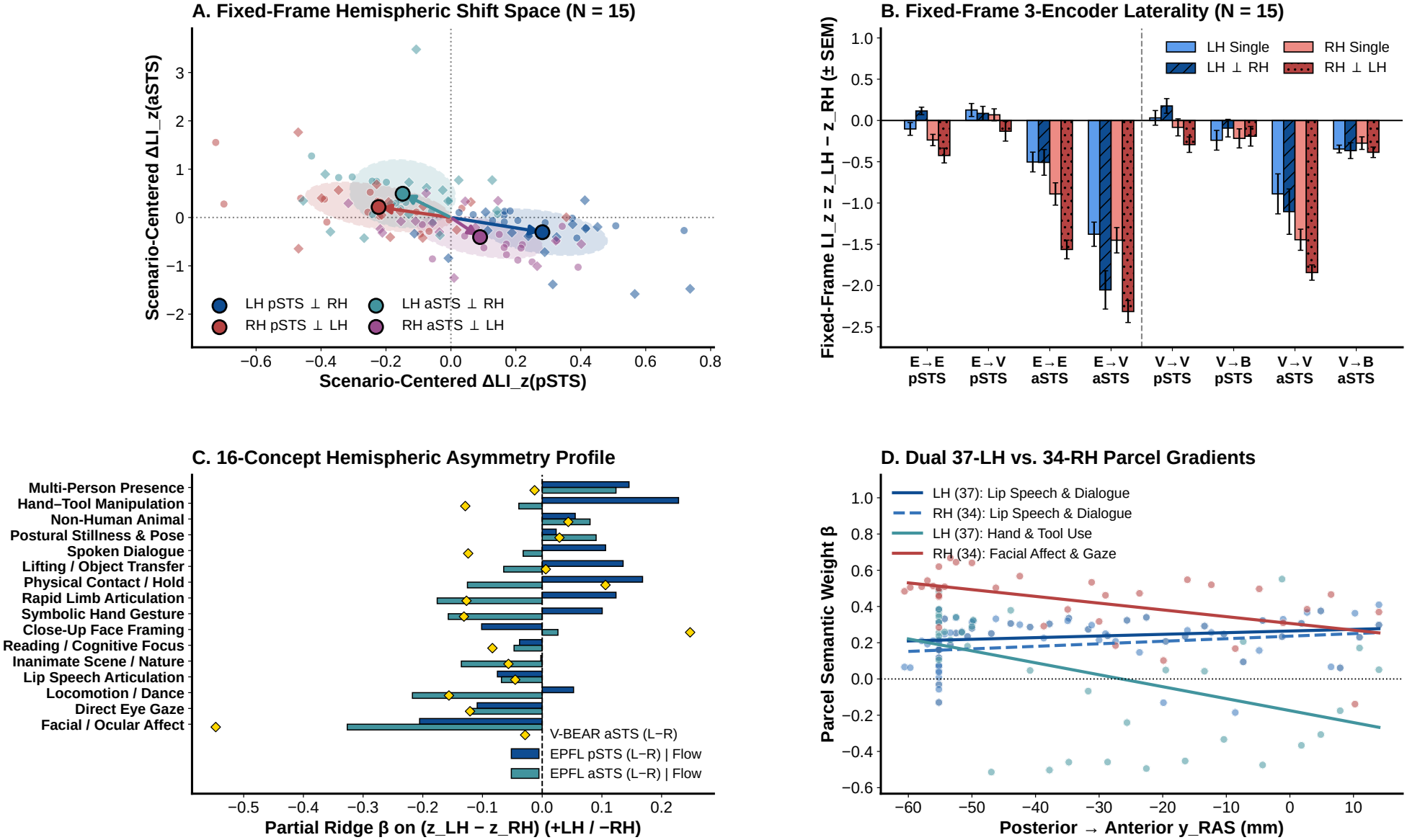
Shared-first-frame hemispheric shift space, 16-concept laterality profile, and dual LH/RH parcel gradients. **(a)** Scenario-centered 2D hemispheric shift space (ΔLI_*z*_ (pSTS), ΔLI_*z*_ (aSTS)) across *N* = 15 paired continuations, separating all four orthogonalized conditions. **(b)** Three-encoder shared-first-frame laterality summary (mean ± SEM). **(c)** Flow-controlled 16-concept partial ridge weights *β* predicting LI_*z*_ = *z*_LH_ − *z*_RH_ (*N* = 996 videos), linking left dominance (+LH) to hand-tool actions and object contact and right dominance (−RH) to facial affect and eye gaze. **(d)** Posterior-to-anterior gradients across 37 LH and 34 RH STS parcels.

**Table S12.** Shared-first-frame hemispheric continuations (*N* = 15 pairs per encoder) and posterior-to-anterior parcel gradient correlations. *Top:* Paired shared-first-frame contrasts (LH ⊥ RH vs. RH ⊥ LH; two-sided paired *t*-tests). *Bottom:* Pearson *r* and Spearman *ρ* with *y*_RAS_ ∈ [−60.6, +14.2] mm across all 71 STS parcels (5,000 natural videos) and split 37 LH vs. 34 RH parcels (two-sided correlation tests across parcels: \**p <* 0.05, ^*\*\**^*p <* 0.01, ^*\*\*\**^*p <* 0.001).

| **(a) Shared-First-Frame Hemispheric Continuations (***N* = 15 **Paired Trajectories per Encoder)** |  |  |  |  |  |  |
| Guidance cohort | Orthogonalized contrast | EPFL target LI<sub>*z*</sub> | V-BEAR target LI<sub>*z*</sub> | BrainLoRA LI<sub>*z*</sub> | Flow (px/step) | Key paired win rate & behavioral difference |
|---|---|---|---|---|---|---|
| EPFL Fixed-0s | LH pSTS ⊥ RH *vs.* RH pSTS ⊥ LH | **+0.12** *vs.* **−0.42** | +0.09 *vs.* −0.13 | 0.00 *vs.* −0.22 | 0.60 *vs.* 0.40 | 15/15 EPFL wins (*p* = 6.7 × 10<sup>−5</sup>), 11/15 BL wins (*p* = 0.028); Reading 1.67 *vs.* 0.27 (*p* = 0.041) |
| (*N* = 15 pairs) | LH aSTS ⊥ RH *vs.* RH aSTS ⊥ LH | **−0.51** *vs.* **−1.56** | -2.05 *vs.* −2.31 | −0.49 *vs.* −0.53 | 0.56 *vs.* 0.69 | 15/15 EPFL wins (*p* = 3.9 × 10<sup>−6</sup>); Focused mic speech *vs.* upward smiling gesture |
| V-BEAR Fixed-0s | LH pSTS ⊥ RH *vs.* RH pSTS ⊥ LH | **+0.01** *vs.* **−0.33** | **+0.18** *vs.* **−0.29** | −0.09 *vs.* −0.19 | **0.64** *vs.* **0.27** | 15/15 EPFL (*p* = 3.2 × 10<sup>−4</sup>), 13/15 V-BEAR (*p* = 5.2 × 10<sup>−4</sup>), 13/15 Flow wins (*p* = 3.4 × 10<sup>−4</sup>) |
| (*N* = 15 pairs) | LH aSTS ⊥ RH *vs.* RH aSTS ⊥ LH | **−0.47** *vs.* **−1.07** | **−1.10** *vs.* **−1.84** | −0.37 *vs.* −0.39 | 0.34 *vs.* 0.23 | 14/15 EPFL (*p* = 0.0012), 12/15 V-BEAR (*p* = 0.040); Affect 6.93 *vs.* 4.80 (14/15 RH, *p* = 2.9 × 10<sup>−4</sup>) |
| **(b) Continuous Posterior-to-Anterior STS Parcel Gradients Along** *y*<sub>RAS</sub> ∈ [−60.6, +14.2] **mm** |  |  |  |  |  |  |
| Parcel set | Semantic dimension | EPFL (*r* / *ρ*) | V-BEAR (*r* / *ρ*) | BrainLoRA (*r* / *ρ*) | Spatial trend | Functional summary |
| All 71 parcels | Embodied kinematics & dance | −0.49<sup>***</sup> / −0.62<sup>***</sup> | −0.38<sup>**</sup> / −0.50<sup>***</sup> | −0.68<sup>***</sup> / −0.74<sup>***</sup> | +Post. → −Ant. | Smooth decline from posterior motion tuning to anterior suppression |
| (*N* = 5,000 nat.) | Reading & cognitive focus | +0.44<sup>***</sup> / +0.57<sup>***</sup> | +0.04 / +0.24<sup>*</sup> | +0.32<sup>**</sup> / +0.39<sup>***</sup> | 0 → +Ant. | Progressive anterior rise in reading and quiet focus |
| Split 37 LH *vs.* | Hand & tool actions (37 LH) | −0.46<sup>\*\*</sup> (*p* = 0.0045) | −0.44<sup>\*\*</sup> (*p* = 0.0064) | −0.71<sup>\*\*\*</sup> (*p* = 9.8 × 10<sup>−7</sup>) | +LH Post. → 0 | Posterior-left hand-tool selectivity decaying anteriorly |
| 34 RH parcels | Lip speech (37 LH / 34 RH) | +0.45<sup>**</sup> / +0.42<sup>*</sup> | N/A | +0.19 / +0.23 | +Post. → + + Ant. | Bilateral anterior increase in visible speech tuning |
|  | Facial affect (RH *vs.* LH) | Mean *β*: +0.43 *vs.* +0.20 | Mean *β*: +0.41 *vs.* +0.22 | Mean *β*: +0.32 *vs.* +0.21 | Sustained +RH | Higher facial-affect sensitivity along the entire RH STS |

**Figure S19.**
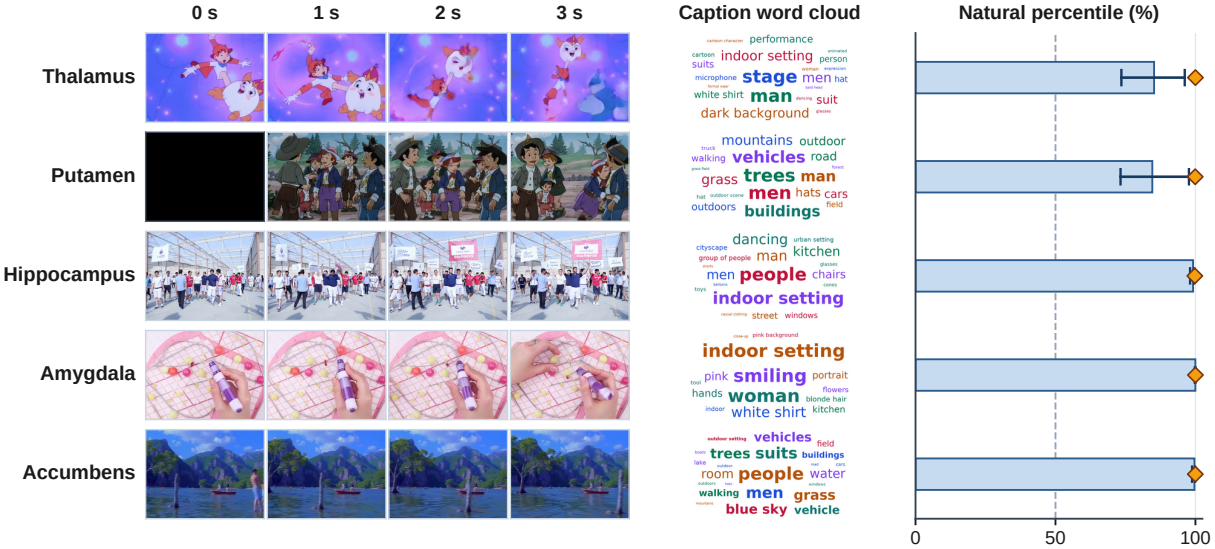
Subcortical stimulus discovery across five deep brain structures. Each row shows frames at 0, 1, 2, and 3 s from the highest-scoring video among 64 TRIBE v2-guided runs, a word cloud built from frame-only Gemma 3 12B captions of the top 32 videos, and natural-reference percentiles across all 64 guided videos relative to 5,000 MiT v2 natural clips (bars and error bars mark median and interquartile range, IQR; dashed line marks the 50% natural median; orange diamonds mark the displayed top video).

### H. Subcortical Stimulus Discovery

Figure S19 shows the top-activating video frames, caption word clouds, and 64-seed percentile distributions supporting Sec. 4.5. Pairing NERVE with the frozen TRIBE v2 subcortical encoder [7] and bilateral Harvard–Oxford anatomical masks [9, 15], we guide synthesis from an empty prompt across five subcortical ROIs: Thalamus, Putamen, Hippocampus, Amygdala, and Nucleus Accumbens (Accumbens). For each ROI, we generate 64 guided videos and compute their natural-reference percentiles over the first 3 s against the 5,000 MiT v2 natural videos. To summarize recurring visual content without preset category lists, we pass five frames (0, 0.75, 1.5, 2.25, and 3 s) from the top 32 videos per ROI to Gemma 3 12B [20] for frame-only captioning to form each region’s word cloud. Across all 64 clips per ROI, median percentiles reach 85.23% for Thalamus, 84.60% for Putamen, 99.16% for Hippocampus, 99.98% for Amygdala, and 99.65% for Accumbens. Among the top 32 captioned clips per ROI, mean ± SD percentiles are 94.87% ± 5.21% for Thalamus, 95.30% ± 4.62% for Putamen, 99.52% ± 0.16% for Hippocampus, 100.00% ± 0.01% for Amygdala, and 99.84% ± 0.10% for Accumbens.

#### H.1. Word-Cloud Visual Attributes and Predicted Activation

To test whether the themes surfaced in the word clouds track TRIBE v2’s predicted responses across the wider generated corpus, we extract the three most frequent visual attributes per region from captions of an initial 32-seed sweep across the five main subcortical ROIs plus two pilot basal-ganglia nuclei, Caudate and Pallidum (21 ROI–attribute pairs in total, counting each attribute at most once per caption). We then score all 448 generated clips (384 guided videos plus 64 shared unguided baselines) with Gemma 3 12B Instruct on a 0–10 visual salience scale. For each clip, the VLM views only the five-frame strip (0, 0.75, 1.5, 2.25, and 3 s) without audio, ROI names, or brain scores, averaged over five queries. Finally, we compute the two-sided Pearson correlation *r* between each attribute’s mean rating and the target ROI’s raw predicted activation across all 448 clips, with Benjamini–Hochberg (BH) false-discovery-rate correction across all 21 tests.

**Table S13.**
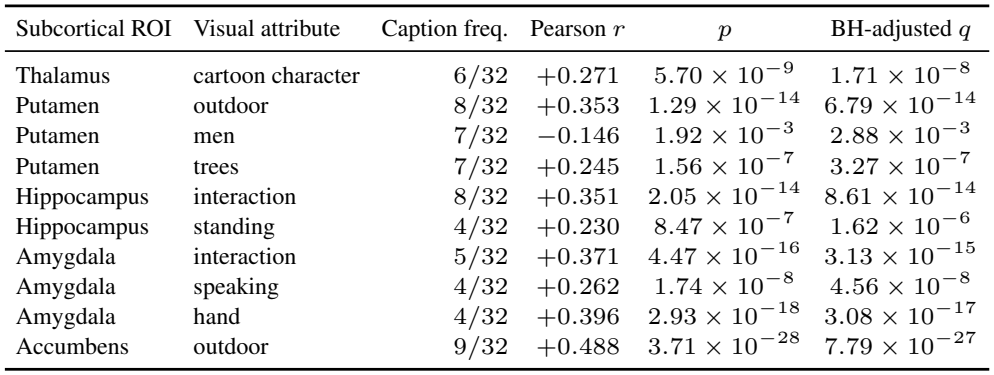
Significant correlations between word-cloud visual attributes and target-ROI predicted activation (*n* = 448 videos). Caption freq. counts mentions among the 32 captioned clips for that ROI; two-sided *p* values are BH-adjusted (*q*) across all 21 tests.

Table S13 and Fig. S20 report the 10 associations among the five main subcortical ROIs that pass *q <* 0.05. Outdoor scene salience correlates strongly with predicted activation in Accumbens (*r* = +0.488) and Putamen (*r* = +0.353, alongside trees at *r* = +0.245), hand presence and social interaction correlate strongly with Amygdala (*r* = +0.396 and +0.371), multi-person interaction correlates with Hippocampus (*r* = +0.351), and animated characters correlate with Thalamus (*r* = +0.271). Because these cross-video correlations reflect what the frozen TRIBE v2 readout predicts, they summarize candidate model-predicted hypotheses for follow-up human fMRI experiments rather than direct causal proof of regional tuning.

**Figure S20.**
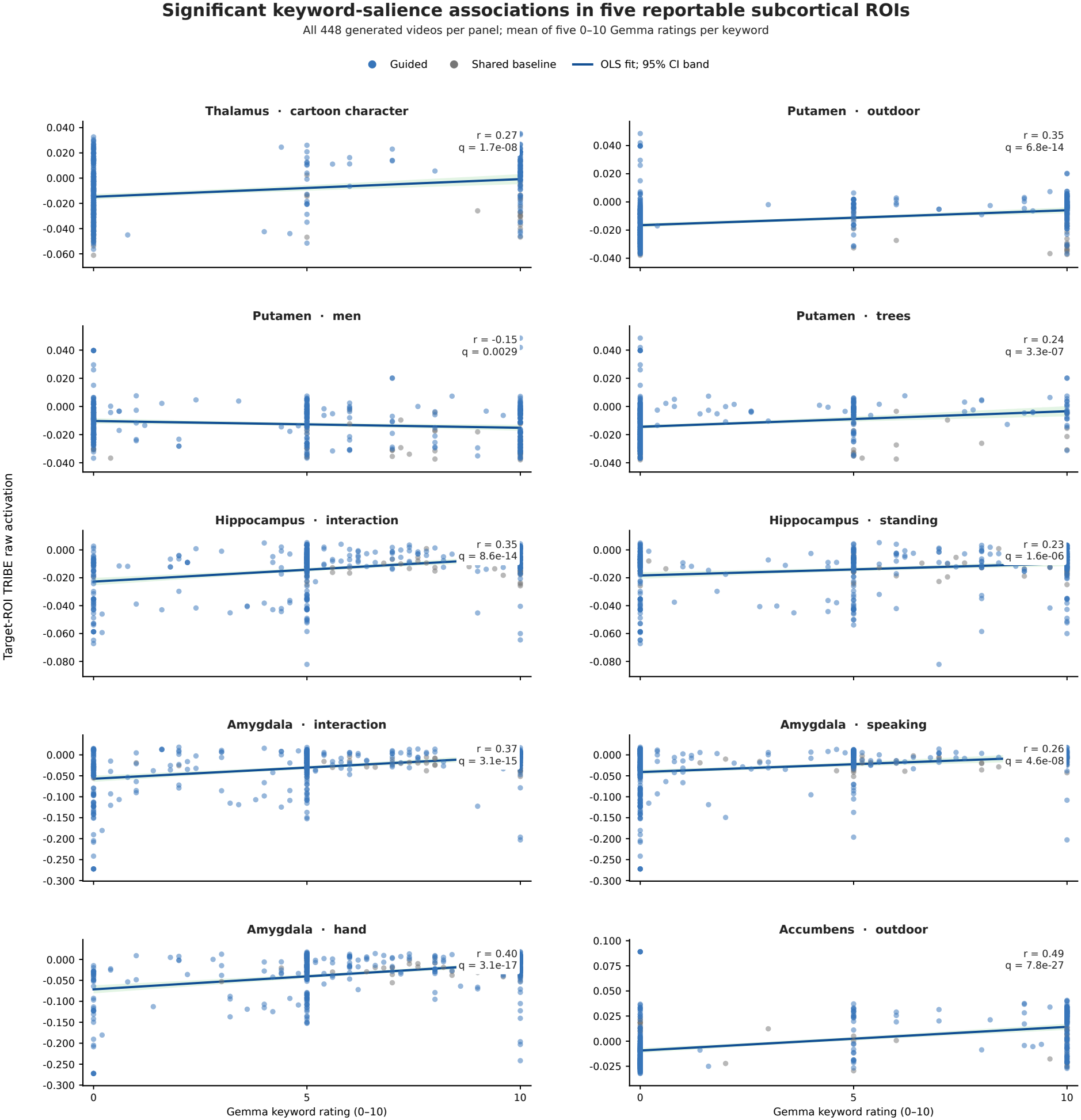
Significant relationships between frame-only VLM attribute ratings and TRIBE v2 subcortical activation. Panels show the 10 BH-significant ROI–attribute pairs (*q <* 0.05) across all 448 scored clips (384 guided in blue and 64 unguided baseline clips in gray). Solid lines and shaded bands show OLS fits and 95% confidence intervals.

